# Calibrated Shrinkage Pooling and Transfer Boundaries for Zero-Shot CRISPRi Perturbation Prediction

**DOI:** 10.64898/2026.12.22.776148

**Authors:** Moutaz Helal, Angela Riedel

## Abstract

Profiling every human cell type with genome-scale CRISPR interference (CRISPRi) is costly and slow. Predicting knockdown responses zero-shot from existing screens could accelerate perturbation studies, yet what drives transfer accuracy remains unclear. We developed calibrated shrinkage pooling (CPOOL), keeping a shared cross-target mean while down-weighting cross-study noise, and Tether (Tether-v1/v2), extending CPOOL with a compact per-gene neural network. After leave-study-out cross-validation on 15 public CRISPRi screens, we evaluated profiled targets in two pre-registered blind tests: smooth muscle cells (HCASMC, 971 targets) and stimulated macrophages (THP-1, 563 targets). In HCASMC, pre-registered Tether-v1 reduced response-weighted MSE versus averaging (12.8%), ridge regression (14.5%) and PIE (17.1%), though zero-change and screen-average baselines gave similar reductions in additional comparisons. In THP-1, CPOOL and Tether reduced response-weighted MSE by 3.3%–4.3%, with Tether-v2 also outperforming the screen average and Tether-v1. Benchmark comparisons showed preserving the shared mean drove most gains, while neural corrections acted mainly as rescaling and unperturbed controls barely altered predictions in tested architectures. However, median split-half reliability was negative in all but one evaluated single-cell screen. In THP-1, equal weighting reversed ridge-regression rankings and lower MSE masked below-chance direction calls. Furthermore, amplitude shifts undermined uncertainty-interval coverage, while synthetic counts distorted single-cell distributions even at true means. Finally, simulated 20-target pilots improved scale calibration versus Tether-v1. Here, calibrated shrinkage pooling around a shared response drove most zero-shot accuracy without relying on unperturbed controls. Overcoming shallow-screen noise, cross-study scale shifts and metric traps requires noise-aware, multi-metric evaluation and small target-cell calibration pilots.

**Availability:** Pre-registered protocols are archived on OSF Registries (https://osf.io/ysm5p, https://osf.io/7nf9v, https://osf.io/fum8c, https://osf.io/a5gsy). Reference code and documentation are publicly available at https://github.com/moutazhelal/tether-crispri (MIT license for code; CC BY 4.0 for original summary data and this preprint; CC BY-NC-SA 4.0 for a planned separate future archive of trained weights).

## Introduction

Genome-scale CRISPR interference (CRISPRi) Perturb-seq maps the transcriptional effects of silencing individual genes, but repeating every knockdown across every human cell type, donor and stimulation state is impractical [1–3]. If knockdown responses transfer across cell types, existing screens could help researchers prioritize candidate regulators for experiments in a new cellular context [3].

Profiling unperturbed cells from a new cell type is generally easier than running a full perturbation screen, and single-cell atlases often already contain these baseline profiles. Multiple efforts aspire to combine these profiles with CRISPRi screens from other cell types to predict how the new cell type would respond to silencing genes previously tested in at least one reference screen [3–5]. Because the predictor receives no perturbation measurements from the target cell type, this is zero-shot cross-context prediction. Few-shot adaptation instead requires pilot knockdowns, without which predictions can converge toward simple averaging or trail it in accuracy [6,7]. Predicting responses to genes absent from all reference screens poses a separate problem [8,9]. Neural models such as PIE [4] and TxPert [5] use control expression profiles to predict transcriptional responses to perturbations [10–15]. Under zero-shot evaluation, however, these models often trail the equal-weight average of reference responses (MeanPool) or the zero-change baseline (NoChange) [16–19]. Statistical pooling and shrinkage methods instead combine responses to the same knockdown across reference screens by simple or weighted averaging and shrink noisy gene-level estimates toward a shared mean or zero. Examples include CellularAI [20] and Rhaister-O [21], alongside related cross-study methods [22–27]. Empirical Bayes shrinkage borrows information across measurements to down-weight less precise estimates [28,29]. Comparisons across methods are difficult when models rely on non-public reference atlases, training data from the target cell type or tuning to benchmark-specific scoring metrics, or when evaluations use retrospective splits or small-molecule perturbation screens. The contribution of the model itself can also be difficult to establish. For example, independent audits of CellGemma [30], a perturbation predictor based on a large language model, suggest that access to mean response estimates and differences in shrinkage can account for apparent gains on held-out data [31–33].

Although the direction of a transcriptional response is often preserved across studies, its magnitude can vary substantially across laboratories, assays and cell states. The factor needed to rescale pooled reference fold changes to match observed responses can therefore differ across studies [34–36]. Genome-scale Perturb-seq screens divide finite cell-capture and sequencing budgets across thousands of guides, while uneven guide representation and reduced survival after essential-gene knockdowns can further limit the number of cells per target [37]. When few cells represent a knockdown, sampling noise obscures genuine shifts in response magnitude, complicating both calibration and reliable evaluation. Library-size conventions, clonal effects, selective survival and the choice of error metric can also change method rankings [34,36–43]. Response-weighted pseudobulk mean squared error (WMSE-pb) gives genes with large observed deviations greater influence over the score, whereas plain mean squared error (MSE) weights all measured genes equally [44–46]. A method can therefore reduce WMSE-pb while increasing plain MSE if gains concentrate on highly weighted genes and errors increase elsewhere. Regardless of the metric, a further question is whether predictions capture effects specific to individual knockdowns beyond those captured by the panel mean (PanelMean), which assigns every knockdown the same average response across all targets in that screen.

To address these gaps, we assessed how much calibrated shrinkage improves on MeanPool and how much a learned correction adds beyond calibrated pooling at the same reference pool size. We tested whether predictions track differences between unperturbed cell states [47,48] and whether prediction intervals calibrated on held-out studies maintain coverage across studies [49–51]. We also assessed whether predicted responses support regulator selection and synthetic single-cell count generation. We assembled 15 public CRISPRi reference screens and restricted predictions to targets profiled in at least one reference screen, making no predictions for unprofiled genes. We used 12 core screens [1–3,52–54] for neural training and initial pooling, while three additional screens (VIPerturb K562, DLD-1 and teloHAEC) [55–57] allowed us to test whether expanding the reference pool improves transfer (Fig. 1a). We combined statistical shrinkage with response calibration in a non-neural method we call calibrated shrinkage pooling (CPOOL), which separates an unshrunk shared cross-target mean from target-specific residuals, down-weights noisy gene-level estimates using cross-study consistency and preserves overall response strength, motivated by empirical Bayes ensemble-variance restoration [58,59]. CPOOL pools the 12 core screens, whereas CPOOL-15 pools all 15. To test whether learning improves on calibrated pooling, we extended CPOOL with a small neural network trained to make bounded adjustments to the pooled response, a framework we call Tether. We evaluate two versions, Tether-v1 and Tether-v2, that use the same three-layer pointwise neural network architecture, with separate networks trained on the 12 core screens. Tether-v1 optimizes response direction and magnitude and pools the 12 core screens, whereas Tether-v2 minimizes response-weighted prediction error on the 12 core screens and expands its shared-mean, scale and shrinkage library to all 15 screens (Fig. 1c). During development, we compared candidate methods and tuned hyperparameters using grouped leave-study-out cross-validation, withholding all screens from the same study or cell lineage together to prevent laboratory or lineage leakage. Because repeated tuning on cross-validation folds can overstate accuracy on new studies, we froze the methods and evaluated them on two untouched, independent cohorts pre-registered on OSF [60]. In human coronary artery smooth muscle cells (HCASMC) profiled by Parse split-pool sequencing [61], Tether-v1 was the sole primary method. In stimulated THP-1 macrophages profiled by 10x Genomics 3′ sequencing after lipopolysaccharide treatment [62], CPOOL, Tether-v1 and Tether-v2 each had a separate set of primary tests.

**Figure 1.**
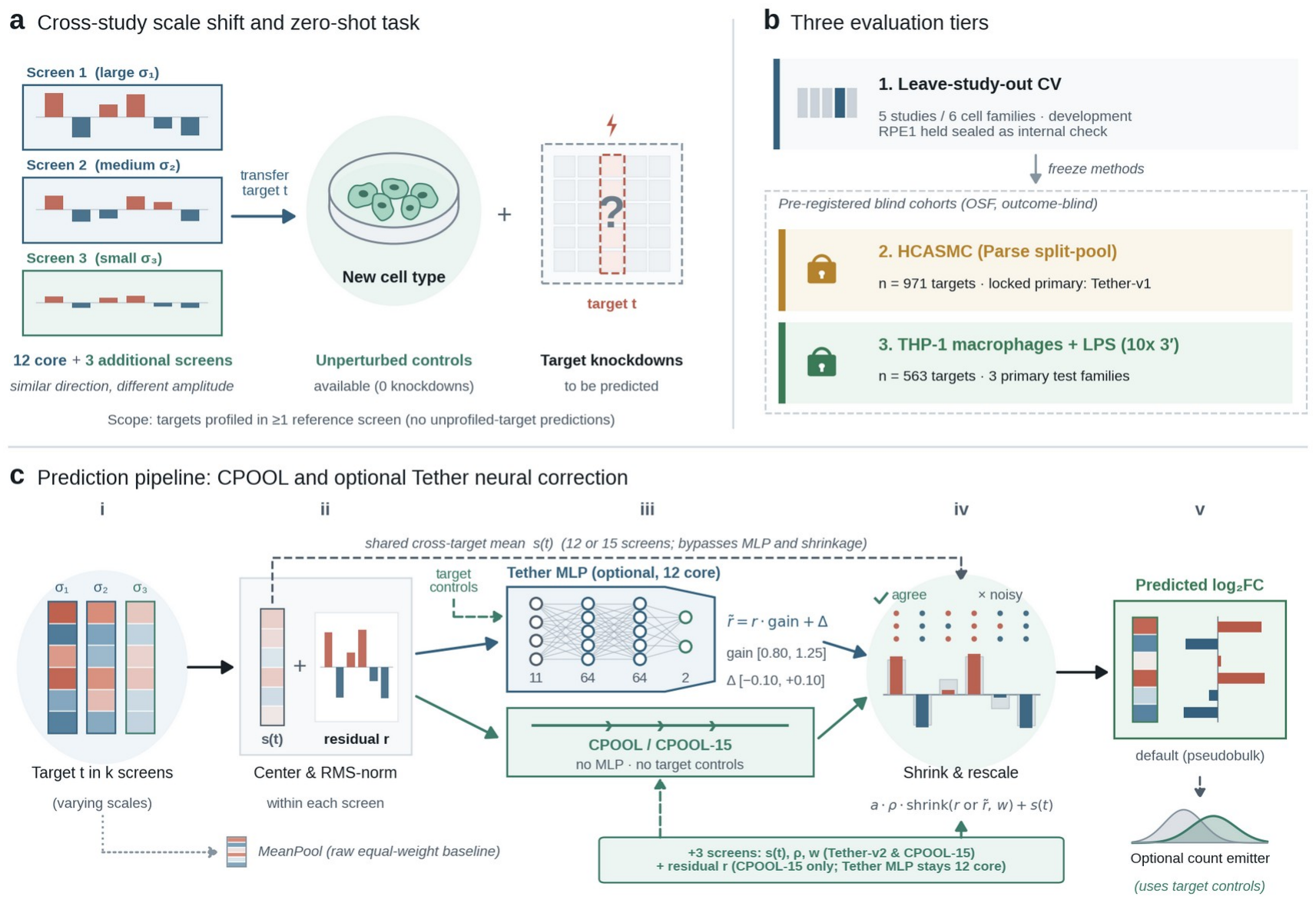
Zero-shot CRISPRi transfer task, evaluation tiers and prediction pipeline. **a,** Reference screens (12 core, 3 additional) share similar knockdown directions for target *t* but differ in screen-level response scale (*σ*_1_, *σ*_2_, *σ*_3_). The target cell type supplies only unperturbed controls, with knockdowns unobserved; predictions cover targets profiled in at least one reference screen. **b,** Three evaluation tiers: grouped leave-study-out cross-validation across five studies and six cell families, with hTERT-RPE1 (RPE1) held sealed as an internal check, followed after freezing methods by outcome-blind tests in HCASMC (*n* = 971 targets; Tether-v1 primary) and lipopolysaccharide (LPS)-stimulated THP-1 macrophages (*n* = 563 targets; three separately pre-registered primary test families). **c,** For target *t* across *k* screens (**i**), within-screen centering and root-mean-square (RMS) normalization separate the shared cross-target mean *s* ( *t*) from pooled residuals *r* (**ii**), with MeanPool as a parallel baseline. CPOOL and CPOOL-15 pass *r* directly, whereas Tether applies a bounded three-layer MLP ( 11 *→* 64 *→* 64 *→* 2, 5,058 parameters, 12 core screens) receiving target controls to form corrected residuals *r̃* = *r* ⋅ *gain* + *Δ* (**iii**). Three additional screens extend *s* ( *t*), pool scale *ρ* and Stouffer-*Z* shrinkage weights *w* for Tether-v2, and extend all four terms (*s* ( *t*), *r*, *ρ*, *w*) for CPOOL-15. Shrinkage weights *w* down-weight conflicting genes, restore RMS and rescale predictions via *a* ⋅ *ρ* ⋅ *shrink* ( *r, w*)+ *s* ( *t*) for CPOOL/CPOOL-15 or *a* ⋅ *ρ* ⋅ *shrink* (*r̃, w*)+ *s* ( *t*) for Tether using global amplitude *a* (**iv**), outputting pseudobulk log_2_ fold changes (log_2_ *FC*) or optional synthetic counts (**v**).

## Results

### Evaluation noise and calibrated zero-shot transfer in cross-validation

We asked how accurately reference CRISPRi screens could predict responses in an unperturbed cell type for targets profiled in at least one reference screen (Fig. 1a–c; Supplementary Table S1). CPOOL separates a target-agnostic shared cross-target mean *s*(*t*), defined as the average knockdown response across the reference screens profiling target *t*, from target-specific residuals, down-weights genes whose responses vary across studies and preserves overall response strength, whereas Tether adds a small neural network that makes bounded adjustments to each gene’s pooled residual.

Both Tether versions used the same three-layer pointwise multilayer perceptron (MLP) architecture trained separately on the 12 core reference screens (Table 1). We first developed and froze Tether-v1, which pooled the 12 core screens and minimized a combined cosine and magnitude loss that included the directly knocked-down gene. After the three additional public screens (VIPerturb K562, DLD-1 and teloHAEC) became available, we developed and froze Tether-v2 to test two changes while leaving Tether-v1 unchanged: training the MLP to minimize response-weighted pseudobulk mean squared error (WMSE-pb) directly while excluding the knocked-down gene from the loss to focus on downstream responses, and expanding the pooling and shrinkage library from 12 to 15 screens. The three added screens contributed only to estimates of the shared response, scale and shrinkage weights; we kept Tether-v2’s trained network, its input pooled residual and features, and the evaluation target set fixed at their 12-screen specifications to isolate expanding those statistical terms without retraining the network. By contrast, non-neural CPOOL-15 pooled all four components (shared response, target-specific residuals, scale and shrinkage weights) across all 15 screens. Because the two Tether versions differ in both training objective and pool size, we compared Tether-v1 with CPOOL on the matched 12-screen residual pool and Tether-v2 with CPOOL-15 at the 15-screen library tier, recognizing that CPOOL-15 also pools residuals across all 15 screens (Table 1).

**Table 1.** Overview of CPOOL and Tether configurations.

| **Method** | **Neural component** | **Training objective** | **Neural training screens** | **Pooling screens** | **Primary blind-test role** |
|---|---|---|---|---|---|
| CPOOL | None | — | — | 12 core | THP-1 |
| CPOOL-15 | None | — | — | 15 | None (matched comparator) |
| Tether-v1 | 3-layer pointwise MLP | Cosine + magnitude | 12 core | 12 core | HCASMC and THP-1 |
| Tether-v2 | Separate 3-layer pointwise MLP | WMSE-pb | 12 core | 15 | THP-1 |

*Note:* MLP, multilayer perceptron; WMSE-pb, response-weighted pseudobulk mean squared error; HCASMC, human coronary artery smooth muscle cells; dashes indicate not applicable. Tether-v1’s loss included the knocked-down gene, whereas Tether-v2’s excluded it. The 15-screen pool adds VIPerturb K562, DLD-1 and teloHAEC: CPOOL-15 pools all components (shared mean, residuals, scale and shrinkage weights) across 15 screens, whereas Tether-v2 retains 12-screen MLP inputs and expands the shared mean, scale and shrinkage weights to 15 screens. Primary blind-test role lists cohorts with a pre-registered primary test family; CPOOL and Tether-v2 were also evaluated in additional HCASMC comparisons, and CPOOL-15 served as a non-primary matched comparator in both HCASMC and stimulated THP-1 macrophages.

We compared predictions against three baselines to address distinct questions: comparisons with MeanPool tested whether calibration and shrinkage improved on equal-weight averaging across reference screens, comparisons with NoChange tested whether transferring a response improved on predicting zero change, and comparisons with PanelMean tested whether predictions captured knockdown-specific effects beyond the average response across all targets in the assessment screen. We also compared Tether with weighted ridge regression (Ridge), a simple linear predictor using the same features, and two published neural models for cross-context prediction, PIE [4] and TxPert [5].

Before interpreting prediction accuracy, we assessed how much noise affected the measured responses used for evaluation, starting with H1, the only deep screen. We randomly divided cells into halves and used each knockdown’s response in half A to predict its response in half B. The split-half dynamic-range fraction (DRF, Methods) measures the fraction of prediction error removed by using each knockdown’s response in half A in place of PanelMean from half B. A DRF of zero indicates equal accuracy, whereas negative values indicate that the panel average predicted the response more accurately than the measurement for that knockdown. Because both halves come from the same experiment, DRF measures within-screen technical reproducibility rather than biological replication [63,64].

In the H1 human embryonic stem cell (hESC) screen [3], median DRF under WMSE-pb fell from 0.97 at full depth to 0.09 (95% confidence interval [CI], 0.03– 0.16) at 16 cells per half (Fig. 2a). Controlled downsampling within H1 directly demonstrated the loss of measurement reliability as cell counts declined. Differences between screens may also reflect biology, assay protocols and measurement quality. Median DRF was negative in every other cross-validation screen with raw single-cell counts (targets with *≥* 40 perturbed cells), ranging from −0.127 in KOLF2.1J (*n* = 693) [53] and −0.138 in K562 (*n* = 653, evaluated from Replogle’s single-cell counts) [1] to −0.211 in HCT116 (*n* = 672) [52]. Moreover, in every tested three-way cell split, coupled WMSE-pb DRF was shifted upward relative to three-way decoupled DRF, which fell from −0.227 coupled to −0.839 decoupled in HCT116 (*n* = 252 targets with *≥* 60 cells) and from −0.212 to −0.852 in HEK293T (*n* = 266; Supplementary Table S3). We excluded the primary human CD4+ T-cell core screens [54] from this split-half analysis because we used Zhu et al.’s published DESeq2 differential-expression tables rather than raw single-cell count matrices (Methods). At low cell counts per knockdown, independent single-cell sampling noise in each half outweighs the target-specific transcriptional signal, whereas averaging across hundreds of knockdowns suppresses noise in PanelMean, driving DRF below zero. Most public genome-scale CRISPRi screens are therefore noise-limited at typical sampling depth.

**Figure 2.**
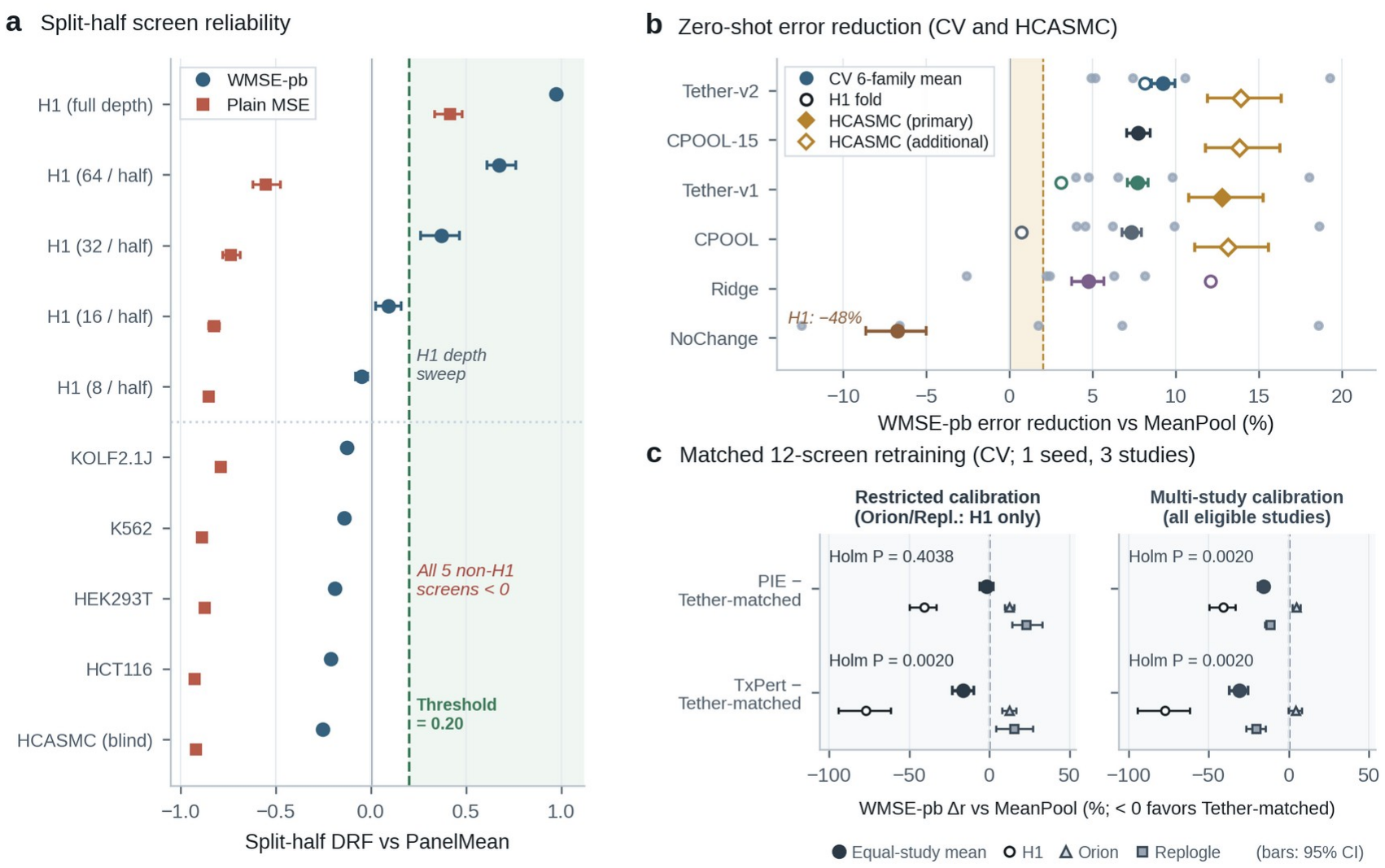
Split-half reliability and zero-shot error reduction in cross-validation and HCASMC. **a,** Median split-half dynamic-range fraction (DRF) relative to PanelMean across an H1 depth sweep (full depth to 8 cells per half) and five non-H1 screens, including HCASMC. Blue circles show WMSE-pb and red squares show plain MSE, with 95% confidence intervals (CIs; for the five non-H1 screens, error bars are narrower than the marker symbols). The dashed green line and shading mark the 0.20 split-half reliability threshold. **b,** Relative WMSE-pb reduction versus MeanPool. Filled circles show six-family cross-validation means with 95% CIs, gray dots show non-H1 families (slightly offset vertically for visibility) and open circles mark H1 (per-family points are omitted for CPOOL-15; NoChange’s off-scale H1 fold at −48% is annotated). HCASMC diamonds (*n* = 971 targets) distinguish the pre-registered primary test for Tether-v1 (filled amber) from additional comparisons (open amber). Shading marks the 0%–2% decision margin. **c,** Matched 12-screen retraining (1 seed, 3 studies, RPE1 sealed) under restricted (Tether-matched calibrated on H1 only for Orion and Replogle) and multi-study (all eligible studies for Tether-matched) calibration, with PIE and TxPert scaled on HepG2 in both schemes. Filled circles show equal-study means and smaller symbols show individual studies (H1, Orion, Replogle; Orion triangles slightly favor PIE and TxPert) for comparator-minus-Tether-matched WMSE-pb reduction differences (*Δr*, with 95% target-bootstrap CIs and Holm-adjusted *P* values; 1% equals 0.01 fractional units). Negative values favor Tether-matched.

Despite the low split-half reliability of most screens, calibrated pooling consistently reduced average prediction error in grouped leave-study-out cross-validation. We expressed prediction accuracy as the relative reduction in error against MeanPool, with positive percentages indicating lower error (Methods). CPOOL reduced WMSE-pb by 7.3%, Tether-v1 by 7.7% and Tether-v2 by 9.2% (95% CI, 8.6%–9.9%; Fig. 2b). On plain MSE, CPOOL, Tether-v1 and Tether-v2 reduced error by 27.5%, 26.9% and 27.3%, respectively (Supplementary Note 1; Supplementary Table S3). Non-neural CPOOL thus captured most of the cross-validation gain over MeanPool on both metrics.

The choice of metric reversed the ranking of Ridge and NoChange. Relative error reductions for Ridge were 4.8% on WMSE-pb and −43.9% on plain MSE, compared with −6.7% and 30.8% for NoChange. Because most measured genes respond weakly, predicting zero can reduce plain MSE by avoiding noisy predicted shifts. Ridge performed better under WMSE-pb’s emphasis on genes with large observed deviations at the cost of greater equal-weight error across the transcriptome. Neither baseline improved predictions uniformly across all measured genes.

To compare Tether against published neural predictors on identical training data and assess the effect of calibration, we refitted PIE [4], TxPert [5] and the Tether-v2 architecture (Tether-matched) on the same 12 screens in a single training run. We reused the grouped leave-study-out cross-validation folds for H1, Orion (HCT116 and HEK293T) [52] and Replogle (K562) [1], keeping the hTERT-RPE1 retinal epithelial core screen (RPE1) sealed during model selection. PIE and TxPert retained single-screen HepG2 output scaling under both schemes below, whereas calibration varied only for Tether-matched. We weighted the three studies equally and calculated the difference in relative error reduction (*Δr*) by subtracting Tether-matched’s fractional reduction from each comparator’s, with uncertainty estimated by 2,000 within-study target-bootstrap resamples conditional on these three studies (Methods). Negative values favor Tether-matched. A difference of −0.01 corresponds to −1 percentage point of MeanPool loss, expressed as a percentage in Fig. 2c.

Under restricted calibration, we calibrated Tether-matched on H1 alone for the Orion and Replogle folds. Calibrating on the high-amplitude H1 screen alone caused Tether-matched to overestimate response magnitudes, yielding a WMSE-pb reduction of −0.102 on the targets scored for PIE. The equal-study comparison with PIE was therefore inconclusive (*Δr* of −0.019, Holm-adjusted *P* = 0.4038), whereas Tether-matched outperformed TxPert (*Δr* of −0.164, Holm-adjusted *P* = 0.0020). Plain MSE point estimates favored both comparators, with differences of 0.155 for PIE and 0.006 for TxPert, although the latter’s 95% CI spanned zero.

Multi-study calibration restored all remaining eligible studies for Tether-matched on each held-out study, while PIE and TxPert remained scaled on HepG2. On the targets scored for PIE, Tether-matched’s WMSE-pb reduction shifted from −0.102 to 0.038, widening its equal-study advantage over PIE to −0.159 (Holm-adjusted *P* = 0.0020) and over TxPert to −0.310 (Holm-adjusted *P* = 0.0020). Plain MSE equal-study differences also favored Tether-matched, at −0.007 for PIE and −0.151 for TxPert. However, performance varied sharply by study: Tether-matched won strongly in H1 (−0.409 versus PIE; −0.771 versus TxPert) and Replogle (−0.118 versus PIE; −0.202 versus TxPert), whereas Orion favored PIE (+0.049; 95% CI, 0.021–0.070) and edged TxPert (+0.043; 95% CI, −0.003 to 0.080; Fig. 2c; Supplementary Note 1). Thus, applying multi-study calibration to Tether-matched widened its equal-study WMSE-pb advantage and reversed the equal-study plain-MSE point rankings against HepG2-scaled neural predictors while leaving study-level heterogeneity intact, illustrating how strongly calibration protocol shapes benchmark comparisons.

We used the grouped leave-study-out cross-validation folds during development to select candidate methods and tune hyperparameters. Repeated inspection of these folds may therefore have inflated estimates of performance on new studies by an unknown amount. During Tether-v2 development, we held RPE1 (*n* = 97 targets) aside as a sealed internal selection check before including it in the final 12-screen training set alongside H1 and H1R from the same H1 hESC line (Methods). The two independent blind evaluations below were unaffected by this inflation.

### Independent blind evaluation of Tether-v1 in HCASMC and follow-up comparisons

The first independent blind cohort comprised *n* = 971 targets in human coronary artery smooth muscle cells (HCASMC) profiled by Parse split-pool sequencing [61]. An additional split-half analysis across *n* = 970 targets with *≥* 40 perturbed cells showed low measurement reliability, with a DRF of −0.254 under WMSE-pb and −0.919 under plain MSE (Fig. 2a).

Tether-v1 was the sole method evaluated in the pre-registered HCASMC primary tests. It reduced WMSE-pb by 12.8% versus MeanPool, 14.5% versus the linear baseline Ridge and 17.1% versus the neural predictor PIE (Fig. 2b; Table 2). In an additional plain MSE comparison, Tether-v1 reduced error by 34.9% versus MeanPool.

**Table 2.** Independent blind tests and pre-registered outcomes by cohort and primary test family. Positive *d_rel_* indicates lower error than the comparator. Brackets give nominal 95% bootstrap CIs. Only pre-registered primary WMSE-pb tests determined outcomes. Support required a lower bound above 0.02 for all sequential HCASMC tests, each THP-1 comparison with MeanPool and Tether-v2 versus Ridge, or above 0 for other contrasts. Upper bounds below zero refuted gains. Intervals spanning the decision boundary were inconclusive. Bonferroni lower bounds (*α* / 3) apply to the three THP-1 MeanPool comparisons. HCASMC covered *n* = 971 targets (effective gene count unavailable). THP-1 covered *n* = 563 targets (median *n_eff_* = 2,799.1), with separate primary test families for CPOOL, Tether-v1 and Tether-v2. Plain MSE was additional in HCASMC (exported without a CI for Tether-v1 versus MeanPool only) and pre-registered secondary in THP-1. Dashes indicate unavailable or inapplicable values. No estimates were pooled across cohorts or method families.

| **Cohort** | **Method** | **Comparator** | **WMSE-pb** *d<sub>rel</sub>* **[95% CI]** | **Bonferroni lower bound** | **Plain MSE** *d<sub>rel</sub>* **[95% CI]** | **Pre-registered outcome** |
|---|---|---|---|---|---|---|
| HCASMC | Tether-v1 | MeanPool | 12.8% [10.8%, 15.2%] | — | 34.9% | Supported |
| HCASMC | Tether-v1 | Ridge | 14.5% [12.7%, 16.2%] | — | — | Supported |
| HCASMC | Tether-v1 | PIE | 17.1% [15.9%, 18.3%] | — | — | Supported |
| THP-1 | CPOOL | MeanPool | 3.47% [2.75%, 4.41%] | 2.64% | 12.08% [9.61%, 15.19%] | Supported |
| THP-1 | CPOOL | NoChange | 2.12% [1.69%, 2.65%] | — | −2.23% [−2.54%, −1.92%] | Supported |
| THP-1 | CPOOL | PanelMean | 0.16% [−0.26%, 0.70%] | — | −2.30% [−2.56%, −2.04%] | Inconclusive |
| THP-1 | Tether-v1 | MeanPool | 3.33% [2.60%, 4.27%] | 2.49% | 11.36% [8.87%, 14.50%] | Supported |
| THP-1 | Tether-v1 | NoChange | 1.97% [1.51%, 2.54%] | — | −3.06% [−3.40%, −2.72%] | Supported |
| THP-1 | Tether-v1 | PanelMean | 0.01% [−0.44%, 0.59%] | — | −3.13% [−3.41%, −2.85%] | Inconclusive |
| THP-1 | Tether-v2 | MeanPool | 4.27% [3.56%, 5.20%] | 3.45% | 12.71% [10.26%, 15.79%] | Supported |
| THP-1 | Tether-v2 | NoChange | 2.93% [2.47%, 3.52%] | — | −1.49% [−1.80%, −1.19%] | Supported |
| THP-1 | Tether-v2 | PanelMean | 0.99% [0.53%, 1.58%] | — | −1.56% [−1.82%, −1.31%] | Supported |
| THP-1 | Tether-v2 | Ridge | −3.81% [−4.55%, −3.03%] | — | 18.88% [17.60%, 20.19%] | Refuted |
| THP-1 | Tether-v2 | Tether-v1 | 0.98% [0.90%, 1.07%] | — | 1.52% [1.42%, 1.62%] | Supported |

*Note:* In THP-1, Tether-v2’s plain MSE advantage over Ridge reflected lower equal-weight error across all scored genes despite higher response-weighted error. Neither method improved uniformly across measured genes. For Tether-v2 versus Tether-v1, we set the practical margin to zero after inspecting cross-validation gains. A Supported outcome therefore establishes reliably lower error in THP-1 while remaining below the 2% margin used against MeanPool.

In additional comparisons outside the pre-registered HCASMC primary tests, CPOOL and Tether-v2 achieved similar reductions in WMSE-pb versus MeanPool, at 13.1% and 13.9%, respectively (Fig. 2b). However, unscaled MeanPool was a noisy benchmark in HCASMC: predicting zero change (NoChange) alone reduced WMSE-pb by 11.71% (95% CI, 9.47%–14.29%) and plain MSE by 42.76% versus MeanPool, follow-up PanelMean reduced WMSE-pb by 13.30% (95% CI, 11.07%– 15.84%) and plain MSE by 41.47%, and predicting only the target-agnostic 12-screen shared cross-target mean *s* (*t*) with zero target-specific residual, obtained by setting *a* = 0 in Tether-v1, achieved 13.46% WMSE-pb and 41.54% plain MSE reductions, exceeding frozen Tether-v1 on both metrics (Supplementary Tables S4 and S7). Shrinkage toward zero or the shared mean thus accounted for most of the 12.8%–13.9% reduction over MeanPool. Against NoChange, Tether-v2 reduced WMSE-pb by 2.47% but increased plain MSE by 10.25% (Supplementary Table S3), and it exceeded follow-up PanelMean by only 0.68% on WMSE-pb while trailing PanelMean on plain MSE (36.89% versus 41.47%), confining its advantage over zero-change and screen-mean baselines to genes receiving higher observed-response weights. We also checked whether shared biological lineage or consortium origin contributed to Tether-v2’s gain, because the vascular endothelial teloHAEC screen [57] shares a vascular lineage with HCASMC and both screens belong to the Impact of Genomic Variation on Function (IGVF) consortium. Removing teloHAEC from the 15-screen pooling library produced Tether-v2 (no teloHAEC), which pooled 14 screens using the same neural network trained on the 12 core screens. Its WMSE-pb reduction versus MeanPool changed only from 13.9% to 13.7%, indicating that shared vascular lineage and consortium origin did not drive the gain.

Measurement noise in HCASMC contributes to every predictor’s squared error. We therefore estimated noise-adjusted gap closure, the fraction of the gap between MeanPool WMSE-pb error and the split-half technical noise floor that Tether-v2 recovered (Methods). Tether-v2 closed 17.6% of that gap under the same-depth half-B split adjustment (*NGC_half_*), 19.1% under the full-depth inverse-variance approximation (*NGC_full_*) and 28.7% when subtracting half the split-half loss from full-depth losses (underlying loss components in Supplementary Table S4). Because WMSE-pb weights depend on noisy observed responses, these values are approximate estimates of error reduction above the technical noise floor rather than exact noise corrections or measures of biological variance explained.

To benchmark CPOOL-15 and Tether-v2 against established shrinkage and regression approaches on the 15-screen reference library, we conducted follow-up comparisons specified after inspecting HCASMC outcomes (Supplementary Table S5; Supplementary Fig. S1). We evaluated four uncalibrated comparators paired with Tether’s shared cross-target mean: the open-source CellularAI model, which ranked first in the Virtual Cell Challenge 2026 [20], empirical Bayes adaptive shrinkage (EB-ash) [28], random-effects inverse-variance weighting (RE-IVW) and empirical Bayes James–Stein shrinkage (EB-JS). Across these four methods, reductions versus 12-screen MeanPool ranged from 14.23%–14.75% on WMSE-pb and 39.78%–41.77% on plain MSE, slightly exceeding CPOOL-15 (13.82% and 36.40%) and Tether-v2 (13.89% and 36.89%). Removing Tether’s shared cross-target mean from CellularAI, EB-ash and EB-JS lowered their WMSE-pb reductions by 1.76–1.88 percentage points while slightly improving plain MSE by 0.71–1.01 percentage points (Supplementary Table S5). On the same 15 public screens, CPOOL-15 and Tether-v2 therefore performed in the same range as, but did not surpass, these uncalibrated shrinkage comparators.

Without the shared mean, uncalibrated Rhaister-O ordinary least squares (OLS) [21] achieved similar reductions of 14.14% on WMSE-pb and 42.20% on plain MSE. Rescaling Rhaister-O OLS with an amplitude factor calibrated to WMSE-pb shifted these reductions to +4.63% on WMSE-pb and −11.89% on plain MSE. Thus, calibrating amplitude to WMSE-pb reduced its weighted gain in HCASMC while increasing error when all genes received equal weight.

We also compared CPOOL with Tan’s training-only shrinkage rules [36]. When fitting Tan’s cross-validation rules, we used an adapted unweighted gene mask that excluded the knocked-down gene and required control counts per million (CPM) ≥ 5. Across the full HCASMC sample, CPOOL reduced WMSE-pb by 13.13% and plain MSE by 36.01% versus MeanPool, compared with 14.10% and 41.48% for per-gene cross-validated shrinkage (CV-gene). Subtracting CV-gene from CPOOL yielded a paired difference of −5.48 percentage points on plain MSE (95% CI, −6.01 to −4.96), whereas the paired WMSE-pb interval spanned zero (Supplementary Table S7). Thus, CPOOL performed comparably to per-gene training-only shrinkage on weighted error, whereas CV-gene achieved lower error when all genes received equal weight.

### Independent blind evaluation of CPOOL and both Tether versions in stimulated THP-1 macrophages

The second independent blind cohort comprised *n* = 563 targets in stimulated THP-1 macrophages from the conventional 10x Genomics 3′ CRISPRi screen of Yao et al. [62]. Cells underwent differentiation with phorbol 12-myristate 13-acetate (PMA) followed by 3 h of lipopolysaccharide (LPS) stimulation. Across these targets, the median number of scored genes was 9,845 and the median effective gene count was 2,799.1. We pre-registered the protocol and locked predictions on OSF before accessing perturbed expression outcomes. Prior-exposure disclosures and pre-unblinding protocol updates are detailed in Methods and Supplementary Note 1.

CPOOL, Tether-v1 and Tether-v2 were each evaluated with a separately pre-registered set of comparisons, termed a primary test family (Fig. 3a; Table 2; Supplementary Table S2). To meet the pre-registered criterion, each method needed a WMSE-pb reduction exceeding 2% relative to MeanPool. Companion tests against NoChange and PanelMean assessed whether transferring a response improved on predicting zero change and whether predictions captured knockdown-specific effects beyond the average THP-1 response.

**Figure 3.**
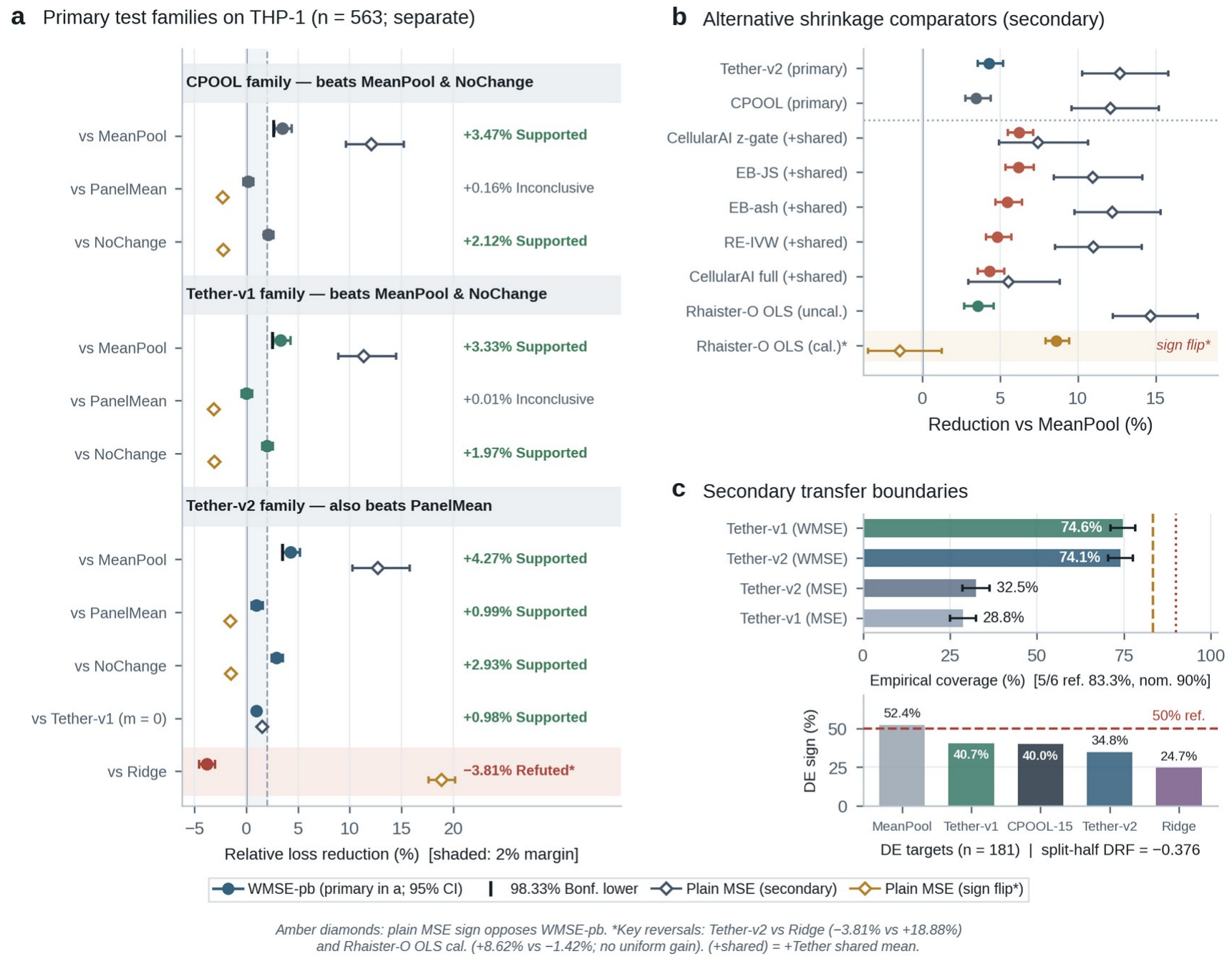
Blind evaluation in stimulated THP-1 macrophages (*n* = 563 targets). **a,** Separately pre-registered primary test families for CPOOL, Tether-v1 and Tether-v2 (Table 2; shaded band marks the 0%–2% margin; *m* = 0 marks the 0% margin for Tether-v2 versus Tether-v1). Filled circles show relative WMSE-pb reductions with 95% bootstrap CIs, vertical ticks mark 98.33% Bonferroni lower bounds for the three MeanPool tests, and open diamonds show secondary plain MSE estimates with 95% CIs (amber marks opposite signs between WMSE-pb and plain MSE; asterisk marks the primary Tether-v2 versus Ridge reversal). **b,** Unranked alternative shrinkage comparators versus 12-screen MeanPool (%), with primary Tether-v2 and CPOOL above the dotted divider (matched-library CPOOL-15 is tabulated in Supplementary Table S2). The five (+shared) comparators incorporate Tether’s shared cross-target mean and use WMSE-pb amplitude calibration; Rhaister-O OLS is shown uncalibrated (uncal.) and WMSE-pb-calibrated (cal.; asterisk marks sign reversal). **c,** Top, cross-study empirical target-pooled 90% prediction-interval coverage (with 95% CIs) for WMSE-pb (WMSE) and plain MSE (MSE) against the 90% nominal target (dotted) and 83.3% (dashed, Dunn et al.’s 5 / 6 finite-rank reference for nontrivial sets under five exchangeable studies). Bottom, differential-expression (DE) sign accuracy against a 50% random-sign reference (dashed) across *n* = 181 of *n* = 184 targets with DE genes passing the scored-gene filter *G* ( *t*) (adjusted *p* < 0.05).

All three methods cleared the 2% margin over MeanPool and outperformed NoChange. Relative to MeanPool, CPOOL reduced WMSE-pb by 3.47% and Tether-v1 by 3.33%, while Tether-v2 achieved the largest reduction among the three at 4.27% (Fig. 3a; Table 2). Evidence of improvement over PanelMean remained inconclusive for CPOOL at 0.16% and Tether-v1 at 0.01%. Only Tether-v2 captured a detectable, albeit small, knockdown-specific gain over PanelMean, reducing error by 0.99% (95% CI, 0.53%–1.58%). Tether-v2 also reduced WMSE-pb relative to Tether-v1 by 0.98% (95% CI, 0.90%–1.07%). Because the pre-registered threshold for this direct comparison was 0% rather than the 2% margin used against MeanPool, this small gain establishes reliably lower error in THP-1 while remaining below the 2% margin. In pre-registered secondary analyses that did not alter primary outcomes, all three methods also reduced plain MSE versus MeanPool by 11.36% to 12.71% when every measured gene received equal weight, showing consistent improvement on both metrics. In a pre-registered quality-control check, excluding cells with doubled guide assignments preserved every pre-registered outcome, including the 4.27% gain for Tether-v2 over MeanPool (Supplementary Table S2).

The comparison with Ridge tested whether a simple linear predictor trained on the same features could match Tether-v2. The primary WMSE-pb test ruled out an advantage for Tether-v2 (−3.81%, 95% CI, −4.55% to −3.03%), whereas secondary plain MSE favored Tether-v2 by +18.88% (95% CI, 17.60%–20.19%; Fig. 3a; Table 2). Ridge performed better under WMSE-pb’s emphasis on genes with large observed deviations, whereas Tether-v2 achieved lower equal-weight error across all scored genes because smaller predicted shifts avoid large errors on weakly responding genes. The relative performance of Ridge and Tether-v2 thus depended on gene weighting, with neither method improving uniformly across all measured genes. To test whether low cell counts contributed to Ridge’s WMSE-pb advantage, we repeated the comparison on the subset of 208 targets with at least 100 single-target cells. On this higher-depth subset, Tether-v2’s contrast versus Ridge shifted to +1.06% on WMSE-pb (95% CI, −0.28% to 2.50%) and +23.40% on plain MSE (Supplementary Table S2). Because the 95% CI for WMSE-pb still included zero, the role of cell count remained unresolved.

At half depth, measurement noise in THP-1 limited our ability to distinguish predictors of knockdown-specific effects. Across all 563 targets, all four median split-half DRF estimates across both metrics and both PanelMean and NoChange were negative, including −0.376 on WMSE-pb and −1.012 on plain MSE against assessment-half PanelMean, with a plain MSE sampling noise floor of 0.1387 (Supplementary Table S2). This full set included six targets below the standard 40-cell threshold, and restricting to the 557 targets with *≥* 40 cells gave similar results. Decoupling WMSE-pb weights in a three-way cell split lowered median DRF against PanelMean further to −0.683, compared with −0.351 coupled on the same three-way split, consistent with weight–target coupling shifting coupled WMSE-pb DRF upward in this cohort. The average knockdown response in the assessment half therefore predicted individual responses more accurately than measurements of the same knockdowns in the other half. Measurement reliability also limited our assessment of whether predictions could support a binary shortlist of regulators for Molecular Signatures Database (MSigDB) Hallmark programs [65]: the split-half ceiling gain of 0.0654 fell below the pre-registered 0.20 threshold, leaving the shortlist undecidable.

To assess accuracy above this technical noise floor, we evaluated two noise-adjusted pre-registered secondary diagnostics (Methods; Supplementary Table S2). In the half-depth gap-closure estimator, which evaluates both MeanPool loss and half the split-half variance on noisy half B with half-B weights, the estimated half-depth noise floor exceeded half-B MeanPool loss in 9,997 of 10,000 bootstrap draws for Tether-v2, leaving half-depth noise-adjusted gap closure non-estimable. By contrast, the full-depth approximation subtracts one quarter of the full-weight split-half variance from full-depth MeanPool loss, yielding positive denominators across all 10,000 draws and gap-closure estimates of 4.80% for Tether-v1 and 6.16% for Tether-v2. Under cross-half debiased MSE, which pairs prediction errors across disjoint cell and control halves to attenuate technical sampling noise under centered, independent split-half errors, Tether-v2 reduced error by 49.11% versus MeanPool (95% CI, 43.25%–55.44%) and reversed its raw plain MSE deficit against NoChange from −1.49% to +6.77% (95% CI, 5.07%–8.31%). Target-blind PanelMean achieved even larger cross-half debiased MSE reductions at 51.43% versus MeanPool (95% CI, 45.59%–57.54%) and 11.02% versus NoChange (95% CI, 9.67%–12.46%), although PanelMean is constructed from assessment-cohort outcomes and is therefore not independent of target-cohort errors, whereas Ridge reached only 3.86% versus MeanPool (95% CI, −4.67% to 13.59%) and −76.13% versus NoChange.

To assess whether uncertainty estimates transferred across studies, we evaluated empirical target-pooled 90% prediction intervals using exact finite-sample split-conformal quantiles calibrated across five held-out studies (*n* = 5,113 calibration targets; Methods). Every secondary comparison fell well below the 90% nominal level and below the 83.3% finite-rank reference derived by Dunn et al. for nontrivial sets in a separate five-study group-level construction [49]. For Tether-v1 and Tether-v2, respectively, empirical coverage reached 74.6% and 74.1% on WMSE-pb but collapsed to 28.8% and 32.5% on plain MSE (Fig. 3c). Target-pooled intervals calibrated on other studies therefore underestimated prediction error in THP-1, particularly when all genes received equal weight.

Comparing each Tether version with calibrated pooling at the corresponding library tier allowed us to assess how much the neural correction added (Supplementary Table S2). On the matched 12-screen residual pool, Tether-v1’s WMSE-pb gain over CPOOL was −0.15%. On the 15-screen library, CPOOL-15 reduced WMSE-pb by 3.73% and plain MSE by 12.37% versus 12-screen MeanPool. In the matched-library method contrast, Tether-v2 improved on CPOOL-15 by 0.56% on WMSE-pb, and matching CPOOL-15’s residual amplitude to Tether-v2’s narrowed that contrast to 0.35%. Unperturbed THP-1 control cells also had little influence on Tether-v2’s predictions: removing them in Tether-v2 (control-blind) altered WMSE-pb by only 0.008%, with a root-mean-square prediction difference equal to 0.029 of MeanPool’s root-mean-square magnitude across all scored target–gene entries. In THP-1, calibrated pooling therefore drove nearly all of the accuracy gain, with minimal additional contribution from either the neural correction or unperturbed target controls.

Because response scale directly affected these comparisons, we next fitted two complementary retrospective scale diagnostics to the measured THP-1 outcomes (Methods; Supplementary Table S2). Under full-prediction rescaling (*ŷ* ↦ *m*\* *ŷ*, Form 1), optimal WMSE-pb multipliers *m*\* were 0.949 for Tether-v1 (95% CI, 0.803 –1.118), 1.066 for CPOOL, 1.171 for CPOOL-15 and 1.285 for Tether-v2, whereas unweighted plain MSE multipliers dropped to 0.220–0.330, showing that equal-weight error required strong global shrinkage toward zero. Under residual-only rescaling holding the shared mean fixed (Form 2), optimal WMSE-pb residual amplitudes *a*\* fell below every frozen setting: 0.443 for Tether-v1 versus frozen 0.9903 (0.45×), 0.600 for CPOOL versus 1.2377 (0.48×), 1.011 for CPOOL-15 versus 1.7448 (0.58×) and 1.013 for Tether-v2 versus 1.3278 (0.76×), while plain MSE *a*\* fell to 0.059–0.163, or 0.06×–0.12× of frozen residual scale. Under fixed gene weights, squared loss is quadratic in residual amplitude, so any frozen amplitude larger than 2 *a*\* incurs higher point-estimate loss than omitting the target-specific residual altogether and predicting only the shared mean *s* (*t*) (Methods). On point estimates without formal significance testing, predicting *s*(*t*) alone therefore outperformed both frozen 12-screen models on WMSE-pb and all four frozen models on plain MSE, whereas 15-screen CPOOL-15 and Tether-v2 retained a net WMSE-pb benefit from their shrunk residuals. Tether-v2 was closest to its optimal residual scale, which also explains why lowering CPOOL-15’s residual amplitude from 1.7448 to 1.3278 moved it closer to 1.011 and reduced its WMSE-pb error.

Because retrospective scaling requires measured outcomes, we also tested whether a small prospective pilot could correct scale mismatch. Across 200 simulated pilot draws using 20 measured THP-1 knockdowns to refit both residual amplitude *a* and shared-mean scale *b* for CPOOL under a plain-MSE safety constraint (Methods), recalibrated CPOOL lowered WMSE-pb on the remaining 543 targets by a median of 2.27 percentage points of MeanPool error relative to frozen Tether-v1 and 2.12 percentage points relative to frozen CPOOL. By contrast, refitting residual amplitude *a* alone with *b* = 1 recovered 0.45 percentage points relative to Tether-v1, showing that a modest target-cell pilot adjusting both scale factors can recover much of the cross-study scale mismatch.

In pre-registered secondary comparisons against alternative shrinkage and regression methods on the 15-screen library (benchmarked against 12-screen MeanPool), CPOOL-15 and Tether-v2 were matched or exceeded on point estimates by several established comparators (Fig. 3b). Without amplitude calibration, these comparators reduced WMSE-pb by 3.51%–3.81% and plain MSE by 13.90%–14.66% versus MeanPool. After amplitude calibration on WMSE-pb, all five comparators incorporating Tether’s shared cross-target mean reached WMSE-pb reductions of 6.22% for z-score-gated CellularAI (CellularAI z-gate), 6.19% for EB-JS, 5.45% for EB-ash, 4.81% for RE-IVW and 4.32% for the full CellularAI model. All five point estimates exceeded Tether-v2 at 4.27% by 0.05 to 1.95 percentage points and CPOOL-15 at 3.73% by 0.59 to 2.49 percentage points, without formal superiority testing, while all five remained below Tether-v2 and CPOOL-15 on plain MSE at 5.54%–12.22% versus 12.71% and 12.37% (Supplementary Table S2). Removing Tether’s shared cross-target mean sharply reduced calibrated WMSE-pb gains in THP-1 to −0.30% for the full CellularAI model (95% CI, −1.08% to 0.68%), 1.34% for EB-ash (95% CI, 0.53%–2.36%) and 1.38% for EB-JS (95% CI, 0.46%–2.45%), while slightly increasing their plain MSE gains by 0.47–2.01 percentage points (to 7.13%–12.98%), mirroring the WMSE-pb drops (1.76–1.88 percentage points) and plain MSE increases seen in HCASMC (Supplementary Tables S2 and S5). Preserving an unshrunk shared cross-target mean therefore drove a large share of WMSE-pb accuracy across shrinkage methods, at a small cost in unweighted plain MSE. Calibrated Rhaister-O OLS without the shared cross-target mean gained 8.62% on WMSE-pb but −1.42% on plain MSE (Fig. 3b; Supplementary Table S2), showing again that gains under observed-response weighting did not translate into lower error across all genes equally.

Lower squared prediction error did not ensure reliable prediction of differential expression (Fig. 3c). Using cell-eval2 [46], we identified differentially expressed (DE) genes at adjusted *p* < 0.05 across all tested genes excluding the knocked-down gene for *n* = 184 THP-1 targets; of these, *n* = 181 had at least one DE gene inside the narrower scored gene set *G*(*t*), which additionally requires coverage in at least one reference screen and control CPM ≥ 5, whereas the remaining three targets had DE genes only outside *G*(*t*) and were excluded from the sign check. Across those 181 targets, sign accuracy fell below a 50% random-sign reference for Tether-v2 at 34.8%, Tether-v1 at 40.7%, CPOOL-15 at 40.0% and Ridge at 24.7%, compared with 52.4% for MeanPool. Ranking genes purely by predicted absolute fold-change magnitude shifted this comparison so that shrinkage methods overtook MeanPool: across all 184 targets in the broader cell-eval2 tested gene universe, mean area under the precision–recall curve for DE genes (DE-AUPRC), which measures on a 0–1 scale how well large predicted changes prioritize true DE genes regardless of sign, remained low overall but was slightly higher for CPOOL-15 at 0.0410 and Tether-v2 at 0.0358 than for MeanPool at 0.0290 (Supplementary Table S2). Thus, although shrinkage slightly improved magnitude-based ranking over MeanPool, lower squared error did not translate into reliable prediction of whether differentially expressed genes increased or decreased.

Across both independent blind cohorts, calibrated pooling accounted for most of the WMSE-pb reduction over 12-screen MeanPool, although gains were larger in HCASMC at approximately 13%, where NoChange alone reached 11.71%, follow-up PanelMean reached 13.30% and predicting the shared mean *s*(*t*) alone reached 13.46%, than in THP-1 at 3%–4% (Table 2). In both cohorts, neural corrections added little beyond calibrated pooling, alternative 15-screen shrinkage comparators matched or exceeded CPOOL-15 and Tether-v2 on point estimates, and split-half DRF was negative. Cohort-specific differences also emerged: in HCASMC, Tether-v1 outperformed Ridge on WMSE-pb, whereas in THP-1, Tether-v2 and Ridge reversed ranks between WMSE-pb and plain MSE. In THP-1, only Tether-v2 among the three pre-registered primary method families improved on PanelMean on WMSE-pb, although Ridge and CPOOL-15 also exceeded PanelMean numerically on secondary checks, and DE sign accuracy fell below the 50% random-sign reference for CPOOL-15, Ridge and both Tether versions; follow-up HCASMC DE-AUPRC and sign accuracy are examined alongside regulator ranking below.

### Calibration accounts for most of the gain, and passive controls contribute little

To separate how much accuracy came from calibrated pooling, the learned neural correction and expanding the pooling library, we ran component ablations in cross-validation (Fig. 4a; Supplementary Note 1). On the matched 12-screen residual pool, Tether-v1 gained 1.15 percentage points of MeanPool’s weighted error over CPOOL under fixed frozen settings, or 0.35 percentage points under nested re-selection. On the 15-screen library tier, the matched-library method contrast between Tether-v2 and CPOOL-15 was 1.49 percentage points under fixed frozen settings; these estimates are non-additive across components because the learned adjustment interacts with downstream shrinkage and scaling. Dissecting the Tether-v2 MLP on the matched 12-screen pool under a fixed shrinkage configuration across folds with nested amplitude calibration showed that its multiplicative gain head alone retained 73% of the full network’s 2.03 percentage-point increment over CPOOL, whereas the additive residual head alone retained only 4%. Moreover, permuting the four reference-magnitude and screen-count input features while leaving the direct residual skip connection untouched (Methods) eliminated 93.6% of that nested increment, compared with only 5.2% for target-control features alone, with similar proportions under strict-fold fixed settings (Supplementary Note 1). Expanding Tether-v2’s shared-mean, scale and shrinkage library from 12 to 15 screens changed its gain by −0.53 percentage points when shrinkage and amplitude settings were held fixed, compared with +0.52 percentage points when we re-selected those settings for each pool within the training folds. Thus, the neural correction added only about 1.1–1.5 percentage points beyond calibrated pooling in cross-validation, while the smaller effect of expanding the pooling library depended on hyperparameter reselection and remained difficult to separate from variation across random seeds.

**Figure 4.**
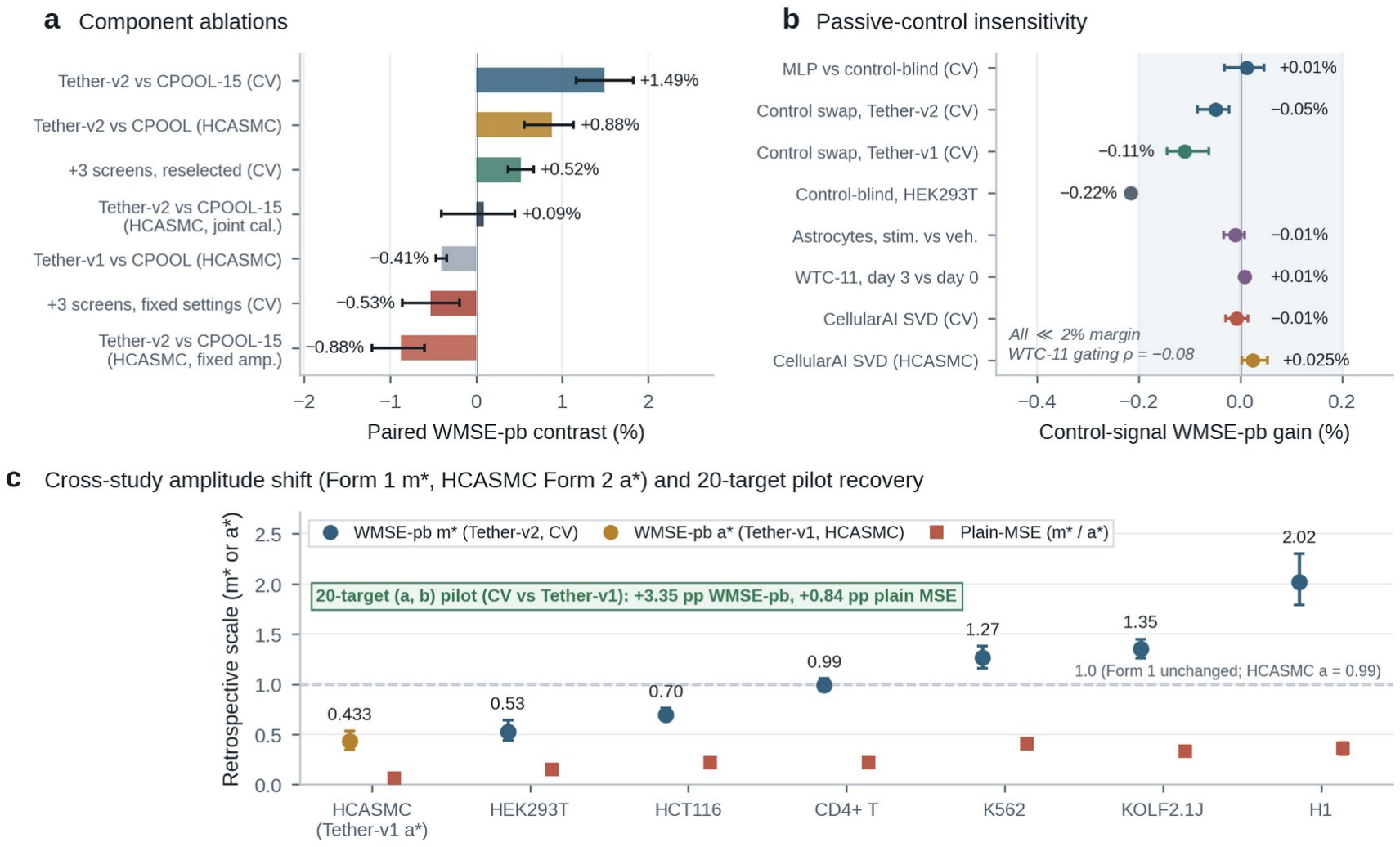
Contributions of neural corrections, unperturbed controls and response amplitude to prediction error. **a,** Paired WMSE-pb contrasts (%, with 95% CIs) in cross-validation (CV; differences expressed in percentage points of MeanPool WMSE-pb loss) and HCASMC (direct relative WMSE-pb reductions against the named comparator) comparing learned corrections at matched library tiers (Tether-v2 versus CPOOL-15; Tether-v1 versus CPOOL), unmatched Tether-v2 versus CPOOL, 12-to-15-screen pool expansion at fixed settings or with nested reselection in CV, and jointly calibrated (joint cal.) versus Tether-v2-matched (fixed amp.) CPOOL-15 in HCASMC. **b,** WMSE-pb changes (%, with 95% CIs where available; percentage points of MeanPool loss in CV and direct relative reductions in blind cohorts) after removing or permuting unperturbed controls (including CellularAI singular-value decomposition [SVD] ridge ablations), plus Tether-v2 WMSE-pb contrasts relative to zero state change in cytokine-stimulated versus vehicle-treated iPSC-derived astrocytes (−0.01%) and day 3 versus day 0 of WTC-11 differentiation (+0.01%; inset notes WTC-11 basal-expression gating partial Spearman *ρ* = *−* 0.077). Shading marks *±* 0.20 %; all effects lie far below the 2% decision margin. **c,** Retrospective amplitude scaling (with 95% CIs) minimizing WMSE-pb or plain MSE: full-prediction multipliers *m*\* (Form 1) for Tether-v2 in CV (blue circles, WMSE-pb; red squares, plain MSE) alongside residual-only amplitudes *a*\* (Form 2, where unchanged scale is frozen *a* = 0.9903 rather than 1.0) for Tether-v1 in HCASMC (amber circle, WMSE-pb; red square, plain MSE). The dashed line marks 1.0 (exact unchanged scale for Form 1 *m*\*); the callout shows CV error recovery (percentage points of MeanPool loss) after two-scalar (*a, b*) rescaling with 20 simulated target-cell knockdowns.

In HCASMC, where pool-matched comparisons fell outside the pre-registered primary tests, even that modest cross-validation neural gain did not carry over (Fig. 4a; Supplementary Table S4). On the matched 12-screen residual pool, Tether-v1’s WMSE-pb gain over CPOOL was −0.41% (95% CI, −0.47% to −0.34%). In follow-up analyses specified after inspecting HCASMC outcomes, we assessed the 15-screen library by calibrating CPOOL-15 jointly across all six cross-validation cell families using an amplitude factor of 1.7448. In HCASMC, CPOOL-15 reduced WMSE-pb by 13.82% versus MeanPool (95% CI, 11.78%– 16.26%). In the matched-library method contrast, Tether-v2 differed from CPOOL-15 by 0.09% (95% CI, −0.41% to 0.45%), and fixing CPOOL-15’s amplitude to Tether-v2’s frozen value of 1.3278 shifted that contrast to −0.88% (95% CI, −1.22% to −0.60%). Calibrated pooling thus accounted for most of the improvement over equal-weight averaging in HCASMC, with no clear additional benefit from the neural correction.

Pre-registered secondary ablations in blind THP-1 directly resolved the ambiguity from cross-validation regarding the three additional pooling screens (Supplementary Table S2). Expanding Tether-v2’s shared-mean, scale and shrinkage library from 12 to 15 screens while keeping its 12-screen MLP inputs fixed added only 0.12% on WMSE-pb (95% CI, 0.07%–0.19%) and −0.03% on plain MSE (95% CI, −0.07% to 0.02%), compared with Tether-v2’s 0.98% total gain over Tether-v1, confirming that the WMSE-pb training objective and calibration drove most of the difference between versions. To test how much of the 15-screen gains over 12-screen MeanPool came simply from adding three screens, we also evaluated a 15-screen MeanPool baseline (MeanPool-15). Adding those three screens improved equal-weight MeanPool by 1.84% on WMSE-pb (95% CI, 1.35%– 2.55%) and 6.15% on plain MSE; relative to MeanPool-15, CPOOL-15 reduced WMSE-pb by a further 1.92% (95% CI, 1.58%–2.29%; 6.63% on plain MSE) and Tether-v2 reduced WMSE-pb by 2.48% (6.99% on plain MSE). Thus, calibrated shrinkage contributed a clear accuracy gain even when MeanPool had access to all 15 screens, while approximately 43% of Tether-v2’s and 49% of CPOOL-15’s raw WMSE-pb reduction over 12-screen MeanPool reflected the expanded screen count.

To determine which inputs drove cross-context accuracy, we next compared the roles of reference target identity and unperturbed target-cell controls. Shuffling target labels across reference responses provided a positive control confirming that our benchmark detects target-specific signal rather than a generic knockdown effect: in cross-validation, matching each target to its own reference responses recovered 13.7 percentage points of MeanPool’s weighted error, and applying Tether-v2’s own Stouffer-*Z* shrinkage weights rather than weights from mismatched decoy targets recovered 6.2 percentage points. We also asked whether a neural correction trained with cosine loss improved target retrieval across the H1 and H1R splits when the knocked-down gene was excluded. On mean normalized target rank, where 1.0 ranks the true target first and 0.5 reflects chance, MeanPool scored 0.856 versus 0.842 for the corrected predictions. A pre-registered secondary raw-cosine target-discrimination check in blind THP-1 showed the same pattern across *n* = 563 targets, with MeanPool at 0.540 versus 0.539 for CPOOL-15 and 0.532 for Tether-v2 (Supplementary Table S2). Cross-context accuracy therefore relied heavily on target-specific signal from the reference screens, whereas the neural correction did not improve target discrimination.

By contrast, removing or swapping unperturbed control profiles had little effect on predictions (Fig. 4b; Supplementary Note 1). Access to genuine controls changed cross-validation WMSE-pb by only 0.01 percentage points relative to an otherwise identical network trained without controls. Swapping in another cell type’s control profile at prediction time yielded gains of −0.11 percentage points for Tether-v1 and −0.05 percentage points for Tether-v2. Similarly, Tether-v2’s gains over Tether-v2 (control-blind) were −0.13% in HCT116 and −0.22% in HEK293T, and thinning input controls down to 100 cells shifted cross-validation WMSE-pb by at most 0.16%. Every control perturbation thus shifted cross-validation WMSE-pb by less than a quarter of a percentage point, echoing the 0.008% control-blind difference in THP-1 and showing that the tested networks barely used unperturbed target controls.

To test whether unperturbed controls capture context-specific responses without laboratory or lineage confounding, we evaluated paired biological states within the same cell line and study (Fig. 4b). In cytokine-stimulated versus vehicle-treated human iPSC-derived astrocytes [66], predicted state-to-state differences reached a median of only 0.13% of the measured contrast magnitude for Tether-v1 and 0.36% for Tether-v2 (with Tether-v2 WMSE-pb contrast versus zero state change of −0.01%). Comparing day 3 versus day 0 of differentiation in the human iPSC line WTC-11 [67], the corresponding median amplitude ratios were 0.07% and 0.24% (WMSE-pb contrast versus zero state change, +0.01%). Testing an explicit basal-expression gating rule in WTC-11, which scored whether baseline activity of each target’s reference gene program predicted its day 3 versus day 0 response shift, yielded no positive association, with a partial Spearman *ρ* = *−* 0.077. Neither Tether version nor explicit basal-expression gating captured meaningful variation in knockdown responses between paired cell states, with predicted contrasts remaining below 0.4% of measured magnitudes and shifting WMSE-pb by at most 0.01%.

To determine whether an independent cross-gene architecture made greater use of unperturbed controls on the same 15 public screens, we compared the full open-source CellularAI model, paired with Tether’s shared cross-target mean, against ablated variants removing either its singular-value decomposition (SVD) control ridge regression component or all unperturbed target controls (Fig. 4b; Supplementary Tables S2 and S5). In HCASMC, the full model’s WMSE-pb gains were 0.025% over the variant without the SVD ridge and −0.018% over the variant without controls. In cross-validation, the corresponding gains were −0.01% and −0.07%. In pre-registered secondary THP-1 comparisons, the full model likewise trailed both ablated variants by −0.14% and −0.11% on WMSE-pb and by −0.48% and −0.90% on plain MSE. Neither ablation revealed a consistent benefit from unperturbed controls across cohorts, confirming for both pointwise and SVD-based architectures on these 15 reference screens that calibrated cross-study pooling of target-specific responses accounted for nearly all zero-shot accuracy.

### Response amplitude varies across studies, and small pilots recover scale

In contrast to this weak dependence on unperturbed controls, the response amplitude that minimized prediction error varied substantially across studies. Under full-prediction rescaling (Form 1, *ŷ* ↦ *m*\* *ŷ*), the retrospective WMSE-pb multiplier *m*\* for Tether-v2 ranged nearly fourfold across the six cross-validation cell families, from 0.53 in HEK293T to 2.02 in H1 (Fig. 4c), whereas the mean unweighted plain MSE multiplier was 0.28. In HCASMC, where retrospective scaling held the shared mean fixed (Form 2), Tether-v1’s fitted residual amplitude *a*\* was 0.433 on WMSE-pb, or 0.44× its frozen value of 0.9903, consistent with predicting the shared mean *s*(*t*) alone outperforming frozen Tether-v1 because frozen *a* exceeded 2 *a*\*, and fell to 0.065 on plain MSE, or 0.07× frozen. As in THP-1, the optimal amplitude depended strongly on how much weight the evaluation gave genes with large observed deviations. Estimating *m*\* or *a*\* requires measured perturbation responses; to assess how much a small pilot could recover, we simulated measuring 20 knockdowns in the target cell type across 200 draws in cross-validation and fitted two context-specific scale factors, residual amplitude *a* and shared-mean scale *b*, under a plain-MSE safety constraint (Methods). On held-out targets, two-parameter pilot recalibration reduced error by 3.35 percentage points of MeanPool WMSE-pb and 0.84 percentage points of MeanPool plain MSE relative to zero-shot Tether-v1 (Fig. 4c), whereas fitting residual scale *a* alone (*b* = 1) recovered 1.82 percentage points of MeanPool WMSE-pb; because Tether-v1 had larger initial scale mismatch than Tether-v2, these gains measure recovery relative to the Tether-v1 baseline. A small pilot of roughly 20 target-cell knockdowns can therefore recover a substantial share of the cross-study scale mismatch without re-screening a full library.

We also asked whether the gains over MeanPool persisted when false positives received greater weight using method-specific symmetric weights set by whichever deviation was larger, observed or predicted (Methods). In cross-validation, applying symmetric weights reversed the gains to −11.64 percentage points for Tether-v1 and −8.81 percentage points for Tether-v2, consistent with cross-study scale mismatches causing over-predicted fold changes to incur heavy penalties whenever predicted deviations exceed observed ones. By contrast, in blind THP-1, where full-prediction retrospective multipliers stayed closer to 1 (0.95 to 1.29 across CPOOL, CPOOL-15 and Tether) than cross-validation extremes (0.53 to 2.02), pre-registered secondary symmetric-weight point estimates versus MeanPool remained positive at 1.53% to 3.38%, with a 95% CI strictly above zero for CPOOL-15 at 3.38% (95% CI, 0.49%–7.02%) and intervals spanning zero for Tether-v1 (1.53%), CPOOL (2.15%) and Tether-v2 (2.47%), while Ridge reached 9.68% (95% CI, 7.40%–12.47%) and PanelMean reached 3.46% (95% CI, 0.53%–7.13%; Supplementary Table S2). Symmetric-weight penalties therefore erased transfer gains in cross-validation under severe scale mismatch, but not in THP-1 where global predicted and observed amplitudes were closer in scale.

### Downstream prioritization, uncertainty and single-cell count limits

Because uniform cross-study scale shifts change squared error without altering target rankings, we next asked whether predicted responses could help prioritize candidate regulators for biological pathways. Specifically, we evaluated top-ten regulator shortlists across MSigDB Hallmark programs [65], comparing the fraction of confirmed regulators (precision@10) selected by predicted responses versus basal expression alone across three assay groups, grouping the three primary human CD4+ T-cell DESeq2 screens with probe-based H1 and H1R. In cross-validation, Tether-v2 improved precision@10 over basal-expression ranking by 0.098 to 0.115 across the three assay groups, roughly one additional confirmed regulator per ten candidates (Fig. 5a; Supplementary Note 1). Comparisons with MeanPool and CPOOL-15 then isolated the contributions of calibration and neural learning, using a pre-specified *±* 0.05 practical-equivalence margin for precision@10. Against MeanPool, the precision@10 gain of 0.058 in probe-based assays arose mainly from primary human CD4+ T cells at 0.075 (95% CI, 0.053–0.098) [54], although those screens lacked an evaluated split-half reliability check because we used the published DESeq2 fold-change tables rather than single-cell counts. By contrast, the H1/H1R comparison of 0.033 (95% CI, 0.013–0.052) excluded zero but straddled the 0.05 margin and remained inconclusive. Differences from MeanPool were smaller and had 95% CIs spanning zero in 3′ droplet assays at 0.018 (95% CI, −0.001 to 0.038) and 5′ fixed-cell assays at 0.005 (95% CI, −0.013 to 0.023). Across assay types, Tether-v2’s precision@10 point estimates stayed within 0.005 of CPOOL-15’s (without formal equivalence CIs). Predicted responses therefore modestly improved regulator enrichment over basal expression in cross-validation, while gains over MeanPool were concentrated in CD4+ T-cell screens and point estimates for Tether-v2 and CPOOL-15 remained closely aligned.

**Figure 5.**
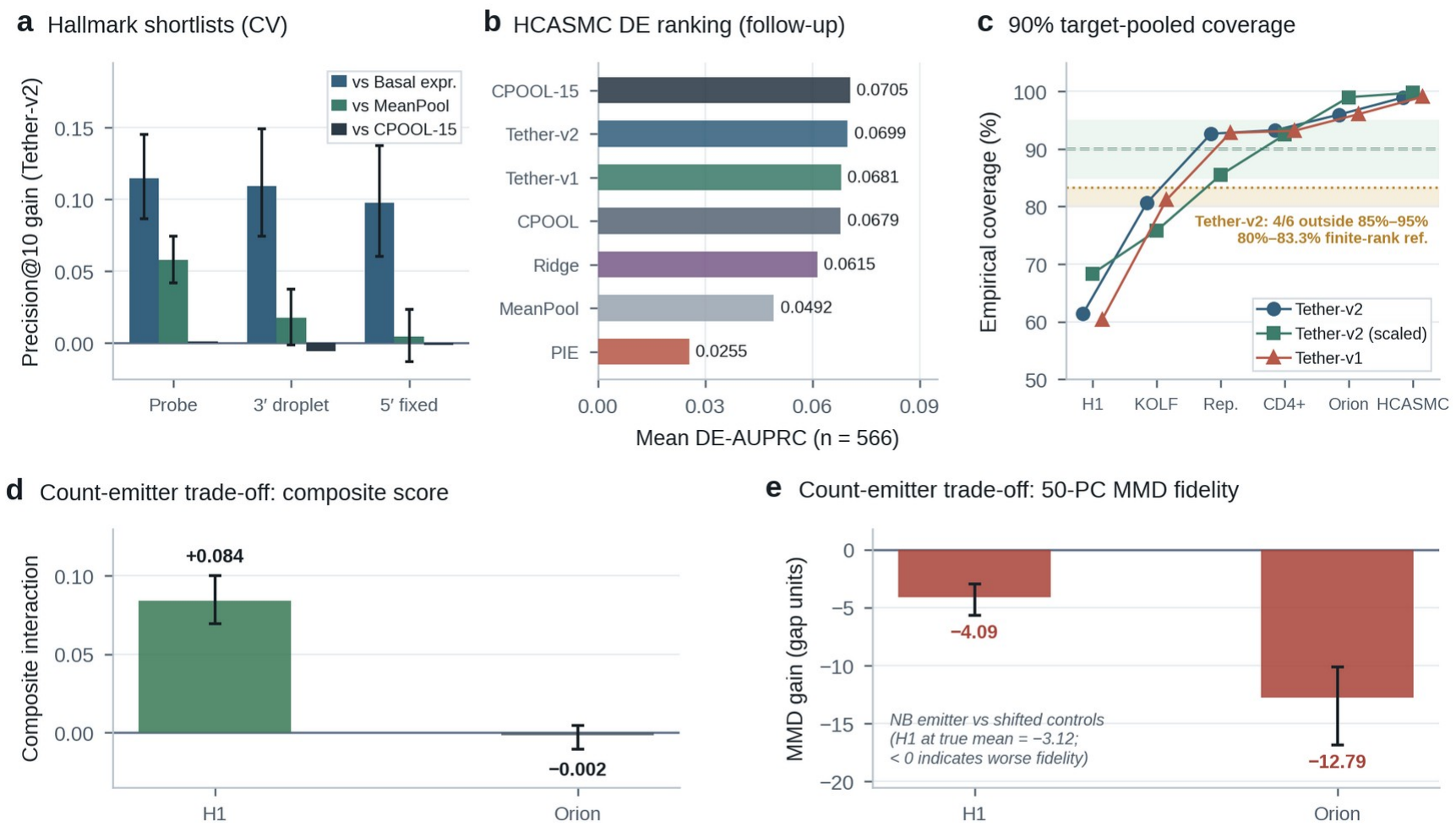
Regulator ranking, cross-study interval coverage and synthetic count fidelity. **a,** Cross-validation precision@10 gains for Tether-v2 over basal-expression ranking, MeanPool and CPOOL-15 across MSigDB Hallmark programs by assay group (probe-based combines CD4+ T cells with H1/H1R; 95% CIs shown for basal expression and MeanPool). **b,** Follow-up mean differential-expression area under the precision–recall curve (DE-AUPRC) for seven predictors in HCASMC (*n* = 566 eligible targets); Supplementary Table S6 reports all nine methods, including PanelMean and NoChange. **c,** Empirical cross-study coverage of target-pooled 90% prediction intervals across five cross-validation studies (H1, KOLF2.1J [KOLF], Replogle [Rep.], CD4+ T cells [CD4+] and Orion) and HCASMC, comparing unscaled WMSE-pb scores for Tether-v2 and Tether-v1 with MeanPool-RMS-scaled WMSE-pb scores for Tether-v2 (scaled). Green shading marks 85%–95% around the 90% nominal target (dashed line); amber lines mark Dunn et al.’s finite-rank nontrivial-set reference levels (4 / 5 = 80.0 % for four calibration studies and 5 / 6 = 83.3 % for five) for a separate study-level construction, and the callout refers to the unscaled Tether-v2 series (4/6 cohorts outside 85%–95%). **d,** Predictor–emitter interaction (*R*_4_ *− R*_3_, Tether minus MeanPool) in Virtual Cell Challenge composite points after count post-processing in H1 (+0.084) and Orion (−0.002), with 95% CIs. **e,** Negative-binomial (NB) count-emitter (*R*_3_) Gaussian-kernel maximum mean discrepancy (MMD) gains across 50 control-fitted principal components relative to shifted real controls in H1 (−4.09 gap units; −3.12 at the true perturbation mean) and Orion (−12.79), with Bonferroni 97.5% CIs across the two primary emitter arms; negative values indicate worse multivariate distributional fidelity.

In HCASMC, the split-half ceiling gain of 0.169 fell below the 0.20 decidability threshold, leaving the binary Hallmark shortlist undecidable. Consistent with the THP-1 ranking analysis, we instead ran a follow-up analysis ranking individual genes by predicted absolute fold-change magnitude across the *n* = 566 of 971 HCASMC targets with at least one differentially expressed gene. We included PIE as a published neural comparator and NoChange to establish the chance baseline without a transferred response. Mean DE-AUPRC reached 0.0705 for CPOOL-15 and 0.0699 for Tether-v2, compared with 0.0492 for MeanPool, 0.0255 for PIE and 0.0116 for NoChange (Fig. 5b; Supplementary Table S6). Over MeanPool, CPOOL-15 gained 0.0213 (95% CI, 0.0146 to 0.0288) and Tether-v2 gained 0.0207 (95% CI, 0.0139 to 0.0285), whereas Tether-v2 and CPOOL-15 were virtually indistinguishable at −0.0006 (95% CI, −0.0044 to 0.0037). On follow-up mean DE sign accuracy across the same 566 targets (Supplementary Table S3), Tether-v2 (58.3%), CPOOL-15 (60.3%) and Tether-v1 (60.7%) remained above a 50% random-sign reference, unlike THP-1’s sub-50% directional accuracy, yet all three still trailed MeanPool (64.1%) and PIE (63.8%), showing that shrinkage lowered directional agreement relative to MeanPool in both blind cohorts.

As a second HCASMC follow-up, we ranked all 971 knockdowns by their predicted continuous effects on each of the 44 eligible Hallmark programs. Across the pooling, regression and Tether methods, mean Spearman *ρ* clustered closely from 0.0555 for CPOOL to 0.0630 for Ridge, including 0.0582 for MeanPool, 0.0591 for Tether-v2 and 0.0596 for CPOOL-15 (paired difference Tether-v2 versus CPOOL-15, −0.0006; 95% CI, −0.0036 to 0.0027), roughly half the half-depth split-half reliability reference of 0.1206 (Supplementary Table S6). By contrast, PIE scored near zero at 0.0130 (95% CI, −0.0036 to 0.0310). Across both gene-level DE ranking and continuous Hallmark ordering in HCASMC, CPOOL-15 matched Tether-v2 and outperformed PIE, with continuous Hallmark correlations reaching roughly half the technical split-half reliability reference.

Cross-study empirical target-pooled 90% prediction intervals calibrated on held-out studies did not reliably contain 90% of new-study errors. Empirical coverage of Tether-v2’s target-pooled intervals ranged from 61.3% in H1 cross-validation to 99.0% in HCASMC (Fig. 5c). Across studies, the 90th-percentile prediction error varied 2.15× in cross-validation and 3.28× when HCASMC was included, showing substantial cross-study heterogeneity inconsistent with reliable pooled calibration. In the secondary THP-1 checks, target-pooled coverage ranged from 28.8% to 32.5% on plain MSE and from 74.1% to 74.6% on WMSE-pb, falling well below both the 90% nominal level and the 83.3% five-study finite-rank reference (Supplementary Table S2). Thus, target-pooled prediction intervals could not be transferred reliably to a new laboratory without local recalibration.

Because single-cell benchmarks such as cell-eval2 require synthetic cell counts rather than pseudobulk fold changes, we tested whether post-processing generated counts improved scores consistently and whether synthetic cells preserved single-cell distributions. Adding a post-emission count-refinement chain (*R*_4_) to the base negative-binomial count emitter (*R*_3_) produced a predictor–emitter interaction (Tether minus MeanPool) of +0.084 Virtual Cell Challenge composite points in H1 but −0.002 in Orion (Fig. 5d), and in strict H1 cross-validation even the NoChange baseline benefited more from post-processing than Tether did (net contrast, −0.036), showing that count post-processing shifted composite scores inconsistently across studies. In a separate distributional audit measuring unbiased maximum mean discrepancy (MMD) with a Gaussian kernel across 50 control-fitted principal components (Bonferroni 97.5% CIs across the two primary emitter arms *R*_3_ and *R*_4_), synthetic counts (*R*_3_) reproduced multivariate single-cell distributions in that 50-PC space less faithfully than shifted real control cells held out for evaluation: relative to shifted controls, normalized MMD gains were −4.09 control-to-replicate gap units in H1 and −12.79 in Orion, where negative values indicate worse fidelity, and remained negative at −3.12 in H1 even when the emitter received the true perturbation mean (Fig. 5e). Accurate mean responses alone therefore did not suffice to preserve multivariate single-cell distributional fidelity. Because the reference “replicate” in cell-eval2 was a split half of the measured cells, neither split halves nor synthetic cells constitute biological replicates [63,64].

## Discussion

### Calibrated pooling explains most zero-shot gain

Here we introduced calibrated shrinkage pooling (CPOOL and CPOOL-15) and the bounded neural extension Tether (Tether-v1 and Tether-v2), and evaluated zero-shot CRISPRi perturbation transfer across 15 public reference screens, grouped leave-study-out cross-validation and two pre-registered blind cohorts. For targets profiled in at least one reference screen, calibrated shrinkage pooling, combining an unshrunk shared cross-target mean, consistency-based gene shrinkage and response-scale calibration, accounted for most of the reduction in WMSE-pb relative to MeanPool without neural training, while standalone Tether workflows ran in under 9 min on a single GPU. Comparing Tether-v1 with CPOOL on the matched 12-screen residual pool, alongside the 15-screen matched-library method contrast between Tether-v2 and CPOOL-15, clarified the role of learning: bounded neural corrections added modest gains in cross-validation, acting largely as multiplicative rescaling of reference features, and yielded little or no consistent advantage beyond calibrated pooling in the two blind cohorts. Motivated by classical statistical principles of empirical Bayes shrinkage and ensemble-variance restoration [28,29,58,59], pairing matched-tier ablations with pre-registered blind evaluation clarified both what drives current zero-shot accuracy and where cross-study transfer hits fundamental practical boundaries (Table 3).

**Table 3.** Practical operating guide for zero-shot CRISPRi perturbation transfer.

| **Use case** | **Recommended method or assessment** | **Evidence** | **Main limitation** | **Main display** |
|---|---|---|---|---|
| Predict pseudobulk responses for targets profiled in at least one reference screen | Start with CPOOL (or CPOOL-15 on 15 screens). Compare each Tether version with calibrated pooling at the corresponding library tier. Use MeanPool, NoChange, PanelMean and Ridge to assess transfer. | Cross-validation gains were 7.3% for CPOOL and 9.2% for Tether-v2. Tether-v1 was the sole primary method in HCASMC and gained 12.8% (NoChange, 11.71%; follow-up PanelMean, 13.30%; shared mean *s*(*t*) alone, 13.46%). Separate THP-1 primary gains were 3.47% for CPOOL, 3.33% for Tether-v1 and 4.27% for Tether-v2. | Only Tether-v2 among the three pre-registered method families demonstrated a gain over PanelMean in THP-1 on WMSE-pb. WMSE-pb refuted its predicted gain over Ridge (−3.81%), whereas secondary plain MSE favored Tether-v2 (+18.88%). Neither method improved uniformly across genes. | Table 1, Fig. 1a–c, Fig. 2b–c, Fig. 3a, Fig. 4a, Table 2 |
| Prioritize regulators or differentially expressed genes | Evaluate rankings directly and assess effect direction separately. | In probe-based assays (including CD4+ T cells), Tether-v2 improved Hallmark precision@10 by 0.058 over MeanPool. Follow-up HCASMC DE-AUPRC was 0.0705 for CPOOL-15, 0.0699 for Tether-v2 and 0.0492 for MeanPool. | Hallmark gains over MeanPool had 95% CIs spanning zero in droplet and 5′ fixed-cell assays, CD4+ T cells lacked a split-half reliability check, and binary shortlists were undecidable in both blind cohorts. Shrinkage lowered mean DE sign accuracy relative to MeanPool in both THP-1 (34.8% versus 52.4%) and HCASMC (58.3% versus 64.1%). | Fig. 3c, Fig. 5a–b |
| Predict changes across cell states or stimulation conditions | Measure selected knockdowns in both states before relying on predicted contrasts. | Tether-v1 and Tether-v2 captured median magnitudes of 0.13% and 0.36% of measured astrocyte contrasts and 0.07% and 0.24% in the human iPSC line WTC-11, respectively. The secondary THP-1 gain for Tether-v2 over Tether-v2 (control-blind) was 0.008% (RMS prediction difference 0.029 of MeanPool RMS). | Unperturbed controls contributed little information about state-dependent responses in the tested architectures. | Fig. 4b, Supplementary Table S2 |
| Estimate effect magnitudes or uncertainty in a new laboratory | Fit context-specific scale factors (*a*, *b*) from a small pilot; evaluate local interval coverage directly. | Retrospective full-prediction WMSE-pb multipliers (*m*<sup>\*</sup>) ranged from 0.53 to 2.02 in cross-validation and 0.95 to 1.29 in THP-1; residual-only amplitudes (*a*<sup>\*</sup>) fell to 0.433 (0.44× frozen scale) in HCASMC and 0.45×–0.76× in THP-1. Two-scalar 20-target pilots reduced WMSE-pb by 3.35 pp in CV and 2.27 pp in THP-1 (of MeanPool error) versus frozen Tether-v1. | Target-pooled empirical 90% coverage ranged from 61.3% in H1 to 99.0% in HCASMC. THP-1 coverage was 28.8%–32.5% for plain MSE and 74.1%–74.6% for WMSE-pb, well below 90% (and 83.3%, Dunn et al.’s 5/6 finite-rank reference for five studies). | Fig. 3c, Fig. 4c, Fig. 5c |
| Generate synthetic single-cell counts or estimate variance and zero rates | Use pseudobulk predictions by default. Validate any count emitter against shifted real controls. | The composite interaction (*R*<sub>4</sub> − *R*<sub>3</sub>, Tether minus MeanPool) was +0.084 points in H1 and −0.002 in Orion. Separately, the negative-binomial count emitter (*R*<sub>3</sub>) yielded a 50-PC MMD gain of −4.09 control-to-replicate gap units in H1 (−3.12 at the true mean) and −12.79 in Orion. | Accurate means do not ensure multivariate single-cell distributional fidelity. | Fig. 1c, Fig. 5d–e |
| Benchmark methods on shallow screens | Assess split-half DRF. Report WMSE-pb, plain MSE, target coverage and effective gene count together. | WMSE-pb DRF ranged from −0.211 to −0.127 in non-H1 cross-validation screens. It was −0.254 in HCASMC (*n* = 970) and −0.376 in THP-1 (three-way decoupled DRF, −0.683). | Low cell counts limit resolution, and weight–target coupling shifted coupled WMSE-pb DRF upward in every tested split. Giving greater weight to genes with large observed deviations can reverse method rankings. | Fig. 2a, Supplementary Tables S2–S3 |

*Note:* Error reductions refer to response-weighted pseudobulk mean squared error (WMSE-pb) relative to MeanPool unless otherwise specified. Cross-validation informed method development; Table 2 reports pre-registered outcomes separately for each blind cohort. DE-AUPRC, differential-expression area under the precision–recall curve; DRF, split-half dynamic-range fraction; RMS, root mean square.

The first pre-registered blind cohort, HCASMC profiled by Parse split-pool sequencing, showed that zero-shot transfer can generalize across sequencing platforms beyond the droplet and probe-based assays in our 12-screen core reference library. As the sole method in the pre-registered primary tests, Tether-v1 reduced WMSE-pb relative to MeanPool, Ridge and PIE. At the same time, unscaled MeanPool was a noisy reference in HCASMC: predicting zero change (NoChange) alone reduced WMSE-pb by 11.71% and plain MSE by 42.76%, follow-up PanelMean reached 13.30% on WMSE-pb and 41.47% on plain MSE, and predicting only the 12-screen shared cross-target mean *ŷ* = *s* (*t*), setting *a* = 0, achieved 13.46% WMSE-pb and 41.54% plain MSE reductions, exceeding frozen Tether-v1 at 12.78% and 34.86% on both metrics. Shrinkage toward zero or the shared mean thus accounted for most of the 12.8%–13.9% reductions over MeanPool and left Tether-v2 only 0.68% above PanelMean on WMSE-pb while trailing both baselines on plain MSE. Additional pool-matched comparisons slightly favored CPOOL over Tether-v1 at 12 screens, while Tether-v2 and jointly calibrated CPOOL-15 differed little at 15 screens. Notably, changing only the scalar amplitude calibration of CPOOL-15 shifted its contrast with Tether-v2 by nearly one percentage point, showing that a single calibration choice outweighed the entire neural correction in this cohort.

The second pre-registered blind cohort, LPS-stimulated THP-1 macrophages, tested transfer into a stimulated immune state using separately pre-registered primary test families for CPOOL, Tether-v1 and Tether-v2. Despite shallow sequencing depth, all three frozen methods cleared the pre-registered 2% WMSE-pb margin over 12-screen MeanPool and outperformed NoChange, although CPOOL and Tether-v1 remained inconclusive against PanelMean. Only Tether-v2 among the three pre-registered method families outperformed all three baselines on WMSE-pb, providing pre-registered evidence of knockdown-specific accuracy beyond the screen average. This advantage remained specific to WMSE-pb: PanelMean still edged Tether-v2 on raw plain MSE and cross-half debiased MSE, and point-estimate residual amplitudes implied that omitting the residual altogether would lower WMSE-pb for both frozen 12-screen models and plain MSE for all four models, whereas 15-screen CPOOL-15 and Tether-v2 retained net WMSE-pb gains from their shrunk residuals. Tether-v2 also outperformed Tether-v1 by 0.98% (95% CI, 0.90%–1.07%). Because we pre-registered a 0% margin for this head-to-head comparison between two calibrated models, reflecting their modest cross-validation gap, this result establishes a reliable error reduction in THP-1 while remaining below the 2% margin used against MeanPool. Secondary THP-1 ablations further clarified the source of these gains. Expanding Tether-v2’s shared-mean, scale and shrinkage pool from 12 to 15 screens added only 0.12%, leaving calibration and training objective as the main drivers of Tether-v2’s gain over Tether-v1. Meanwhile, 15-screen MeanPool alone captured 1.84% over 12-screen MeanPool, representing about 43% of Tether-v2’s and 49% of CPOOL-15’s raw reductions and leaving 1.92% for CPOOL-15 and 2.48% for Tether-v2, while Tether-v2’s matched-library contrast over CPOOL-15 remained modest at 0.56%, or 0.35% at matched amplitude.

The comparison with Ridge illustrates how the choice of evaluation metric can reverse conclusions against simple linear baselines. Whereas Tether-v1 beat Ridge on WMSE-pb in HCASMC, the primary THP-1 test refuted the predicted advantage of Tether-v2 over Ridge on WMSE-pb (−3.81%), while secondary plain MSE strongly favored Tether-v2 (+18.88%). Ridge performed better under WMSE-pb’s emphasis on genes with large observed deviations, whereas Tether-v2 achieved lower equal-weight error across all scored genes; neither method improved uniformly across the transcriptome. Restricting the THP-1 comparison to knockdowns with ≥100 cells shifted the WMSE-pb contrast to +1.06%, but its 95% CI spanned zero, leaving the role of sampling depth unresolved. Such metric-driven reversals complicate comparisons with simple baselines and show why benchmarks should report response-weighted and unweighted error side by side [16,17,19].

Calibration choices also strongly shaped comparisons with published neural predictors. When we refitted PIE [4], TxPert [5] and Tether-matched on the same 12 screens across the H1, Orion and Replogle cross-validation folds while keeping RPE1 sealed, PIE and TxPert remained scaled on HepG2 under both schemes while calibration varied only for Tether-matched. Calibrating Tether-matched on the high-amplitude H1 screen alone inflated its predicted magnitudes: under this restricted calibration, equal-study WMSE-pb versus PIE was inconclusive and plain MSE favored PIE, while TxPert trailed on WMSE-pb and was inconclusive on plain MSE. Restoring multi-study calibration for Tether-matched widened its equal-study WMSE-pb advantage and reversed the equal-study plain-MSE point rankings in Tether-matched’s favor (Fig. 2c; Supplementary Note 1). Even under multi-study calibration, however, Orion still favored PIE (+4.9%) and edged TxPert (+4.3%), with equal-study averages driven by H1 and Replogle. Because PIE and TxPert did not receive multi-study calibration, these matched refits do not establish architectural superiority over re-calibrated neural baselines; rather, they demonstrate that cross-study calibration protocol can shift neural benchmark rankings by more than the gap between architectures.

The follow-up analyses in Supplementary Tables S3–S7 were designed after inspecting HCASMC outcomes, making comparisons against alternative statistical shrinkage methods follow-up analyses in HCASMC (Supplementary Tables S5 and S7; Supplementary Fig. S1) and pre-registered secondary analyses in THP-1 (Supplementary Table S2). On the 15-screen public library, CPOOL-15 and Tether-v2 performed in the same range as established shrinkage comparators incorporating Tether’s unshrunk shared cross-target mean [20,28]. In THP-1, all five WMSE-pb-calibrated comparators edged Tether-v2 on WMSE-pb point estimates by 0.05 to 1.95 percentage points, ranging from 4.32% for the full CellularAI model to 6.22% for CellularAI z-gate, while Tether-v2 and CPOOL-15 retained stronger plain-MSE reductions. Crucially, removing that unshrunk shared mean sharply reduced comparator WMSE-pb gains across both blind cohorts while slightly improving unweighted plain MSE by 0.71–1.01 percentage points in HCASMC and 0.47–2.01 percentage points in THP-1, indicating that separating an unshrunk shared cross-target shift from target-specific shrinkage drives accuracy on highly weighted genes across shrinkage families rather than being unique to Tether. Calibrating Rhaister-O ordinary least squares to WMSE-pb improved WMSE-pb in THP-1 (from 3.56% to 8.62%) but substantially reduced its WMSE-pb gain in HCASMC (from 14.14% to 4.63%), while worsening plain MSE in both cohorts, reinforcing that response-weighted calibration does not preserve equal-weight accuracy across the transcriptome [21].

In HCASMC, Tan’s training-only per-gene cross-validated shrinkage rule (CV-gene) [36] achieved lower plain MSE than CPOOL when fitted on an adapted unweighted gene mask that excluded the knocked-down gene and required control counts per million (CPM) ≥ 5, whereas the paired WMSE-pb interval spanned zero (Supplementary Table S7). Taken together, these comparisons show that calibrated cross-study shrinkage captures a shared statistical gain across methods: CPOOL, CPOOL-15 and Tether-v2 performed comparably to, without surpassing, established classical empirical Bayes and statistical shrinkage comparators on identical public screens. This echoes independent audits of deep and language-model perturbation predictors showing that mean-response access and shrinkage often account for apparent gains over simple baselines [17,31,32], while extending that conclusion through matched-tier ablations and pre-registered blind CRISPRi evaluations that directly isolate the role of the unshrunk shared cross-target mean. Because all of these benchmarks score predictions against noisy observed screens rather than noise-free ground truth, they neither establish positive gains against a noise-free reference nor test a universal 1 / *n* variance-scaling law with cell count, and we draw no conclusions about SCAPE’s internal methodology [34,36].

### Practical limits of evaluation depth, amplitude shifts, unperturbed controls and count generation

Low cell counts limit the differences a benchmark can resolve. Extending the split-half dynamic-range fraction (DRF) framework proposed for principled perturbation benchmarking [38], we found that among screens with single-cell counts, split-half DRF was positive in deep H1 but negative in every other cross-validation screen, in HCASMC and in all four THP-1 comparisons, meaning that at half depth real measurements of the same knockdown predicted the assessment half less accurately than PanelMean or NoChange. Moreover, in every tested three-way cell split, decoupling WMSE-pb weights pushed median WMSE-pb DRF even lower (−0.683 in THP-1; −0.839 and −0.852 in Orion), showing empirically that weight–target coupling masked part of the technical noise in coupled split-half WMSE-pb. Because this technical sampling noise sits inside the ground-truth targets themselves, it compresses observable error reductions across models, helps explain why CPOOL and Tether-v1 remained inconclusive against PanelMean in THP-1, and coincided with half-depth WMSE-pb noise exceeding half-B MeanPool loss in THP-1, rendering half-depth noise-adjusted gap closure non-estimable while full-depth approximations remained positive. Consistent with recent cautions that response-weighted metrics can be sensitive to gene weighting and direct-knockdown signal [39], reporting WMSE-pb alongside plain MSE, target coverage, effective gene count and split-half DRF helps readers judge whether a screen supports reliable evaluation (Table 3).

Response-amplitude shifts across laboratories and cell types impose a second major boundary on zero-shot transfer. Retrospective full-prediction WMSE-pb multipliers *m*\* varied nearly fourfold across cross-validation studies, from 0.53 to 2.02 for Tether-v2, while residual-only amplitudes *a*\* fell to 0.433, or 0.44× frozen scale, for Tether-v1 in HCASMC and 0.45×–0.76× frozen scale in THP-1, where full-prediction multipliers ranged from 0.95 to 1.29. This contrast is consistent with why method-specific symmetric weights reversed gains over MeanPool under severe cross-study scale mismatch in cross-validation, whereas symmetric-weight point estimates stayed positive in THP-1 where full-prediction scales aligned closer to 1, with Ridge reaching 9.68% and PanelMean reaching 3.46%. Under unweighted plain MSE, optimal scales collapsed even further, falling to 0.22–0.33 for full-prediction scaling and 0.06×–0.12× of frozen residual scale in THP-1 and 0.07× in HCASMC, showing that minimizing equal-weight error on shallow screens required heavy shrinkage toward zero. Because shared guide libraries, survivorship and differences in sampling reliability confound sequencing chemistry with laboratory and study effects, these amplitude shifts cannot be attributed to assay chemistry alone [37,68]. Consistent with recent audits showing that predictive transfer does not imply reliability transfer or stable split-conformal coverage across cell types [50,51], these same study-to-study scale shifts drove a 3.28× spread in 90th-percentile prediction errors across cohorts, reflecting cross-study heterogeneity inconsistent with reliable pooled calibration and pushing every THP-1 target-pooled interval well below both the 90% nominal level and the 83.3% five-study finite-rank reference [49], with plain MSE coverage collapsing to 28.8%–32.5%. Measuring a small pilot of roughly 20 knockdowns in the target cell type offers a practical remedy for amplitude mismatch by enabling direct estimation of context-specific residual and shared-mean scale factors (*a,b*); whether such pilots also restore local uncertainty calibration remains to be evaluated directly.

Unperturbed control profiles impose a third boundary, contributing little to predictions from the architectures we tested. Removing or permuting controls altered WMSE-pb by at most 0.22 percentage points across cohorts, including only 0.008% in THP-1, in sharp contrast to the 13.7 percentage points recovered by preserving correct target identity in cross-validation; current transfer therefore relies primarily on reference target identity rather than target-context adaptation. In paired-state screens within the same cell line and laboratory, predicted differences between states likewise captured below 0.4% of the measured contrasts [66,67]. This agrees with causal principles [47] and recent CRISPRi evidence that observational control profiles alone rarely reveal how intervention effects shift across cell states without target-line perturbation data [7,48]. In small-molecule perturbation studies, however, swapping control profiles degrades transfer in neural retrieval models such as Zo-1 [27], highlighting a potential difference between chemical and genetic transfer. Our findings apply specifically to CRISPRi and the pointwise neural and SVD-based linear architectures tested here, leaving open whether richer representations of unperturbed cells can improve genetic perturbation transfer [69].

Generating synthetic single-cell counts introduces a fourth boundary. The perturbation benchmarking toolkit cell-eval2 requires single-cell counts and uses the term “replicate” for a split half of the measured cells [46], even though two halves of the same experiment cannot capture variation across biological replicates [63,64] and synthetic cells likewise provide no biological replication. Moreover, count post-processing shifted composite benchmark scores inconsistently across H1 and Orion, even boosting the NoChange baseline more than Tether in strict H1 cross-validation, while negative-binomial count emission (*R*_3_) worsened multivariate single-cell distributional fidelity in 50 control-fitted principal components relative to shifted real controls in H1, even when supplied with the exact true perturbation mean, and more strongly in Orion. Echoing recent warnings about evaluation pitfalls and the importance of single-cell distribution tails [27,43,70], these results show that composite scores and accurate means alone cannot establish distributional fidelity. We therefore recommend pseudobulk log_2_ fold change as the default output and direct validation against shifted real controls whenever synthetic counts are required (Table 3).

### Limitations, evaluation history and outlook

Several design and evaluation limits qualify these findings. First, because we repeatedly inspected the grouped leave-study-out cross-validation folds across five studies and six cell families during development to compare designs and tune hyperparameters, cross-validation may overestimate accuracy on unseen studies, and cross-validation and matched-retraining target-bootstrap CIs condition on the fixed studies rather than treating studies as random draws. Moreover, our 12-screen core library includes shared Weissman-lab CRISPRi guide-library lineage between Replogle and Nadig screens, and three correlated CD4+ T-cell stimulation states that were withheld together in cross-validation but contributed separately during reference pooling. We initially withheld RPE1 (*n* = 97 targets) as an internal selection check during Tether-v2 development, then included it in the final 12-screen reference fit before freezing the methods for external testing. Unlike retrospective benchmarks, however, our two independent blind evaluations in HCASMC and THP-1 test transfer strictly outside those development folds, and pre-registration on OSF follows community reporting standards by documenting which hypotheses, margins and analyses preceded access to outcomes [60].

Second, the staged development history limits direct causal attribution between Tether versions. Because Tether-v1 was frozen on the 12 core screens and never re-evaluated on the expanded 15-screen pool introduced for Tether-v2, direct comparisons between the two versions reflect both training objective and pool size (Table 1). Furthermore, while Tether-v1 versus CPOOL compares identical 12-screen input residuals, Tether-v2 versus CPOOL-15 compares our frozen 12-screen-input MLP against a full 15-screen statistical pool. However, comparisons of CPOOL with CPOOL-15 and the 12-to-15-screen Tether-v2 ablation in THP-1, which expanded *s*, *ρ* and *w* while keeping MLP inputs fixed at 12 screens and added only 0.12% on WMSE-pb, tightly bound the contribution of expanding those pooling terms. Likewise, removing the vascular endothelial teloHAEC screen from Tether-v2’s pooling library barely changed HCASMC accuracy, shifting WMSE-pb reduction from 13.9% to 13.7%, ruling out shared vascular lineage or IGVF consortium provenance as the primary driver of transfer.

Third, the biological utility of predicted responses depended strongly on the downstream task. Cross-validation Hallmark shortlist gains over MeanPool arose mainly in CD4+ T-cell screens, which lacked an evaluated split-half reliability check because we used the published DESeq2 fold-change tables rather than single-cell counts, while the binary Hallmark shortlist remained undecidable in both blind cohorts. In follow-up HCASMC rankings, CPOOL-15 and Tether-v2 matched each other and outperformed MeanPool and PIE on DE-AUPRC and captured roughly half the technical split-half reliability reference on continuous Hallmark ordering; mean DE sign accuracy reached 58.3% for Tether-v2 and 60.3% for CPOOL-15, above a 50% random-sign reference yet still below MeanPool (64.1%). In shallow THP-1 macrophages, DE-AUPRC rose slightly over MeanPool while every shrinkage method predicted DE signs below 50% (versus 52.4% for MeanPool); because DE-AUPRC ranks genes solely by predicted absolute fold-change magnitude regardless of direction, shrinkage can sharpen magnitude ranking even while lowering directional accuracy relative to MeanPool. Practitioners prioritizing candidate regulators or differentially expressed genes should therefore evaluate magnitude rankings directly and assess effect direction separately (Table 3).

This project grew out of the Virtual Cell Challenge 2026, in which M.H. participated as team Sabik. The methods evaluated here (CPOOL, Tether-v1 and Tether-v2) were developed further from, and remain distinct from, the final competition submission, which ranked 64th among 806 scored teams (top 7.9%), with a composite score of 0.2393, normalized mean absolute error (NMAE) of 0.2223, perturbation discrimination score (PDS) of 0.7386 and cell-eval2 MSE of 0.2328; we report that published standing without reanalysis [3,71,72]. After reviewing HCASMC outcomes, we shifted the paper’s emphasis from Tether-v2 to CPOOL while keeping all fitted methods strictly frozen throughout external evaluation, with two minor post-freeze implementation issues, protocol amendments and prior-exposure disclosures documented in Methods and Supplementary Note 1. A third pre-registered blind evaluation on unreleased Arc contexts D, E and F awaits data release and is planned for version 2 of this preprint. Although THP-1 differs from each unreleased final cell line, lineage independence cannot be inferred, and we report HCASMC and THP-1 separately without drawing population-level conclusions across cell types.

Looking ahead, three priorities follow directly from these boundaries. First, consistent with emerging few-shot and measurement-allocation strategies [6,7,35,73], small local pilot screens offer a practical path to estimate context-specific response scales (*a,b*), while separate prospective checks are needed to verify local uncertainty recalibration in a new laboratory. Second, paired-state screens across multiple laboratories are needed to test whether richer architectures can genuinely capture state-dependent perturbation responses from unperturbed cells. Third, future methods should combine floored dispersion estimators with biological network priors and gene-prioritization representations to extend transfer to targets absent from every reference screen [8,74]. Until such advances are established prospectively, calibrated shrinkage pooling provides a fast, transparent and reproducible zero-shot baseline for previously profiled CRISPRi targets, and our evidence-based operating guide summarizes how to deploy and evaluate it responsibly (Table 3).

## Methods

### Task definition, preprocessing, and study cohorts

We predicted the transcriptional response to CRISPR interference (CRISPRi) against target *t* using controls from the unperturbed cell type *c* and knockdown responses from other cell types. We withheld all perturbation measurements from the target cell type during prediction and restricted predictions to targets profiled in at least one reference screen. We make no claim for targets absent from all reference screens.

We aligned genes to a canonical 18,533-gene HUGO Gene Nomenclature Committee (HGNC) symbol axis [75] and normalized pooled counts to counts per million (CPM). Given the control expression profile *b_c_*, we calculated the pseudobulk log_2_ fold change for gene *g* as

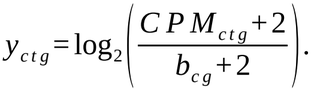

Because CPOOL and Tether operate on pseudobulk fold-change profiles, for primary human CD4+ T cells we used Zhu et al.’s published DESeq2 differential-expression tables, which provide per-gene log_2_ fold changes and baseline expression levels, directly rather than reprocessing the study’s released single-cell count matrices [54]. The 11,961-gene training gate included genes with mean control CPM *≥* 5 in at least one of the three public Arc Virtual Cell Challenge 2026 validation contexts, which are distinct from the unreleased final contexts D, E and F. For each target *t*, the evaluation set *G*(*c, t*) (abbreviated *G*(*t*) for a fixed cohort) included genes measured in both the target cell type and at least one reference screen. We excluded the knocked-down gene and required control CPM *≥* 5 in *c*. We required at least 10 scored genes per target (| *G* (*c, t*)| *≥* 10), at least 20 perturbed cells per target in evaluated screens (exempting CD4+ T cells because published DESeq2 fold-change tables were used rather than single-cell counts) and at least 40 perturbed cells (*≥* 20 per half) for standard split-half reliability analyses. That 40-cell split-half filter covered *n* = 299 targets in H1, *n* = 653 in K562 from Replogle single-cell counts, *n* = 693 in KOLF2.1J, *n* = 672 in HCT116, *n* = 702 in HEK293T, *n* = 970 of 971 in HCASMC and *n* = 557 of 563 in THP-1. Intentional H1 depth-sweep arms subsampled down to 8 and 16 cells per half, and the pre-registered all-target THP-1 DRF check evaluated all 563 targets including six below 40 cells, with virtually identical results on the 557-target subset.

Grouped leave-study-out cross-validation covered five studies and six cell families (Fig. 1b). We withheld both Orion cell lines (HCT116 and HEK293T) together and used separate folds for Replogle (K562), KOLF2.1J, H1 and CD4+ T cells [1,3,52–54]. In analyses of the 15-screen library, we withheld VIPerturb with Replogle because both profiled K562 [55]. We treated H1 (training) and H1R (validation and test) as one human embryonic stem cell system and grouped the three CD4+ T-cell states (resting, 8 h and 48 h) into one cell family; the three correlated CD4+ states were withheld together during cross-validation but contributed separately to reference pooling (*k_tg_*). Nadig’s HepG2 screen contributed to training and comparator output scaling, whereas Jurkat served as a reference-only screen [2]; both share Weissman-lab CRISPRi library lineage with Replogle.

During Tether-v2 development, we kept RPE1 (*n* = 97 targets) sealed as an internal selection check before including it in the final 12-screen training set and freezing the methods for the two independent blind cohorts. The final fits also included H1 and H1R. Supplementary Table S1 lists the screens and their roles in training, calibration and evaluation.

The first blind cohort comprised human coronary artery smooth muscle cells (HCASMC) profiled by Parse split-pool sequencing (*n* = 971 targets) [61]. The second comprised THP-1 macrophages differentiated with PMA, stimulated with lipopolysaccharide for 3 h and profiled by conventional 10x 3′ CRISPRi (GEO GSE221321/GSM6858449) [62]. Across 563 THP-1 targets, the median number of eligible genes | *G* (*t*)| was 9,845 and the median effective gene count *n_eff_* was 2,799.1. In both cohorts, we used separate controls for prediction and assessment. We excluded a candidate IGVF HCASMC pilot screen (IGVFDS6546QFJY) before download because the public metadata lacked per-cell guide assignments.

The six-step blinded THP-1 workflow began with OSF registration, data download and quality control of guide assignments before processing expression counts. Two amendments addressed double counts in guide assignments collapsed by gene and 24 ambiguous HGNC labels. We then processed the input controls, locked the predictions and unblinded the outcomes for scoring (Supplementary Note 1). Two independent frozen scoring implementations agreed bitwise on primary statistics, effective gene counts and target-level losses (maximum absolute difference 0.0).

### Calibrated shrinkage pooling and learned extensions

To assess the contribution of calibration and shrinkage, we used the equal-weight average of reference responses to each knockdown (MeanPool) as our benchmark. We combined statistical shrinkage with response calibration in a non-neural method we call calibrated shrinkage pooling (CPOOL). CPOOL down-weights genes with inconsistent responses across studies while preserving the overall magnitude of the target-specific response.

CPOOL separates the shared cross-target mean *s* (*t*) from target-specific residuals (Fig. 1c). In ordered preprocessing within each reference screen *j* in the contributing library *S*: (i) for screens with per-target cell counts, we first applied empirical-Bayes cell-count shrinkage toward the screen’s cross-target mean using weights *n_jt_* / (*n_jt_* + *n*_0*j*_), where *n*_0*j*_ is the median cell count across perturbations in screen *j*, whereas the published CD4+ DESeq2 fold-change tables skipped cell-count shrinkage (unit weight); (ii) we recorded the unshrunk cross-target mean vector *ý_j_* of screen *j*, and for any target *t* formed *s* (*t*) as the gene-wise mean of *ý_j_* across screens in *S* that profiled *t* (ignoring unavailable genes via binary availability masks *a _jg_*, setting zero if no covering screen measured gene *g*); (iii) we centered each screen’s responses across perturbations, computed the screen-level response scale *σ _j_* as the median across targets of the RMS centered fold change over measured genes in the 11,961-gene training gate, and divided each centered vector by *σ _j_* to obtain normalized residuals *r _jtg_* (denoted *δ _jtg_* in the MLP feature table in Supplementary Note 1); and (iv) we averaged *r _jtg_* over the *n_g_* screens profiling *t* with *a _jg_* = 1 to obtain *r_ctg_* (setting *r_ctg_* = 0 where *n_g_* = 0), and transferred the library scale via the arithmetic mean 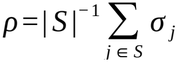 across the entire contributing library *S* (*ρ* = 0.1169 across the 12 core screens and *ρ* = 0.1089 across the 15-screen library). Alternative cell-count and basal-expression similarity pooling weights were evaluated during cross-validation but not retained; CPOOL and both Tether versions use equal-weight pooling prior to evidence shrinkage.

For each screen *j* and gene *g*, we estimated robust per-gene dispersion across reference perturbations (up to 4,000 rows sampled deterministically at seed 0) using the median absolute deviation (MAD) as *s d_jg_* = 1.4826 × *MAD_t′_* (*r_jt′g_*) and combined standardized residuals across the *k_tg_* screens measuring gene *g* with *a _jg_* = 1 and *s d _jg_* > 0 into a cross-screen Stouffer *Z*-score, 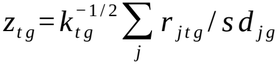 (with *z_tg_* = 0 whenever *k_tg_* = 0, yielding fallback weight *w_g_* = *w*_0_). Gene weights increased with *z_tg_*^2^ and *k_t g_* (abbreviated *z_g_* and *k_g_* for fixed target *t*),

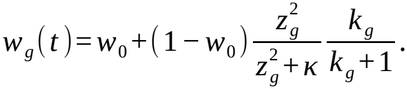

Motivated by empirical Bayes ensemble-variance restoration [58,59], when both vector norms were strictly positive we reweighted the residual and restored its observed RMS over all 18,533 genes (returning *w* (*t*)*⊙r_ct_* unrescaled if either norm equaled zero),

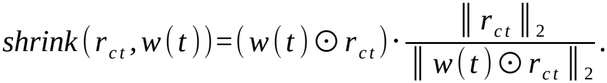

Because this step restores the observed noisy vector norm rather than true latent signal variance, it is a heuristic analogue of moment-restoration shrinkage and can retain sampling variance when input noise is high. We applied the reference pool scale *ρ* and a global amplitude *a*,

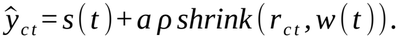

Inner fits excluded both the outer held-out study and the calibration study. We selected (*κ, w*_0_) from a 13-option grid comprising an unshrunk option (*w_g_* = 1) and the 12 combinations of *κ ∈* {3.0, 6.0, 12.0, 24.0} and *w*_0_ *∈* {0.05, 0.15, 0.30}, and fitted *a* by minimizing response-weighted pseudobulk mean squared error (WMSE-pb) across cell families, weighting each family by its inverse MeanPool loss, 1 / *L_MeanPool_*. All-family calibration selected the frozen pair (*κ, w*_0_)=(12.0, 0.05) in CPOOL (frozen amplitude *a* = 1.2377), Tether-v1 and Tether-v2.

We extended CPOOL with a small neural network trained to make bounded adjustments to the pooled response, a framework we call Tether. Before shrinkage, a three-layer pointwise multilayer perceptron (MLP) shared across genes produced two raw outputs (*o_g,_*_0_, *o_g,_*_1_) mapped to a bounded multiplicative gain *gain_g_* =exp(tanh (*o_g,_* _0_) log 1.25)*∈*(0.80, 1.25) and bounded additive residual *resid_g_* = 0.10 tanh (*o_g,_* _1_)*∈*(*−* 0.10, + 0.10), applied via the skip connection *out_g_* = *r_ctg_ gain_g_* + *resid_g_*. The network had an 11 → 64 → 64 → 2 architecture, 5,058 trainable parameters and GELU activations. Its 11 per-gene input features comprised the unstandardized equal-weight pooled reference response (used directly in the skip connection), four cross-screen evidence statistics (measuring-screen count, sign-agreement score, cross-screen spread and within-target rank of absolute pooled magnitude), four baseline-expression features (target-context log-CPM and rank, mean reference log-CPM and their difference), mean reference gene responsiveness and log-transformed absolute pooled magnitude; the ten non-skip features were z-standardized on a deterministic training subsample (full definitions in Supplementary Note 1). Setting the output layer to zero initialized the network at the identity mapping. We trained each network directly on centered, RMS-normalized target residuals (without backpropagating through downstream shrinkage or amplitude scaling) using Adam at a learning rate of 0.002 for 6 epochs, a batch size of 32, 600 training perturbations per context and seed 0, with no dropout, weight decay or gradient clipping.

We trained separate MLPs for Tether-v1 and Tether-v2 on the same 12 core screens. Tether-v1 minimized a combined cosine and relative L2-norm loss, 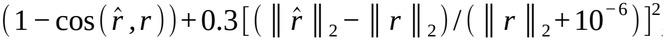, including the knocked-down gene in the training loss. It pooled the 12 core screens and used a frozen amplitude of *a* = 0.9903. Tether-v2 minimized WMSE-pb for each target, excluding the knocked-down gene from the training loss, and used a frozen amplitude of *a* = 1.3278.

To test whether a larger reference pool improved transfer without retraining the network, we expanded only the library that Tether-v2 used to estimate the shared response *s*, response scale *ρ* and shrinkage weights *w*. The 15-screen library added VIPerturb (K562), DLD-1 and endothelial teloHAEC [55–57]. We retained the 12-screen specifications for Tether-v2’s trained MLP, its input pooled residual and features, the scored target set, the gene mask, the weights derived from measured responses and the 12-screen MeanPool comparator. By contrast, CPOOL pooled all four components (*s*, *r*, *ρ*, *w*) across the 12 core screens. Because CPOOL-15 had no fixed 12-screen neural input constraint, it pooled all four components directly across all 15 screens without a neural network, matching how the other 15-screen statistical comparators used the expanded library.

To check for information leakage between targets within a query panel, we varied the order and membership of the panel and compared predictions for individual targets. Predictions remained unchanged across the three cross-validation cohorts tested. In HCT116, the relative change in WMSE-pb for Tether-v2 was 0.0.

### Baselines and matched-data comparators

We tested whether transferring a response improved on predicting zero change for every gene (NoChange). To assess whether predictions captured knockdown-specific effects beyond the screen average, we assigned every knockdown the mean response across all targets in the evaluated screen (PanelMean). PanelMean requires observed perturbation responses from that screen and is therefore available only as an evaluation benchmark in a zero-shot setting.

To assess whether a linear predictor could achieve the same gains as a neural correction, we fitted WMSE-pb-weighted per-gene ridge regression (Ridge) directly to uncentered log_2_ fold changes using the 12-screen pooled source and target-basal pointwise features (without CPOOL’s shared-mean decomposition or evidence shrinkage), selecting the penalty by inner leave-one-family-out cross-validation over *λ∈*{10*^−^*^3^, 10*^−^*^2^, 10*^−^*^1^, 1, 10, 10^2^, 10^3^} (frozen at *λ* = 10*^−^*^3^). To isolate the contribution of controls from the unperturbed cell type, we withheld target-context control profiles in Tether-v1 (control-blind) and Tether-v2 (control-blind) at both training and inference by replacing target basal log-CPM (feature 5) with the availability-weighted mean across all training reference screens, re-ranking feature 6 accordingly and recomputing feature 8 (target minus reference basal log-CPM) while keeping standardization statistics fitted to the masked training inputs (assessment controls were used only for scoring masks *G* (*c, t*), never as model inputs; Supplementary Note 1).

We compared predictions with those of two published neural methods for cross-context transfer, PIE and TxPert [4,5]. A check of the released PIE model on K562 after model freezing contributed only to the cross-validation evidence. We excluded CellGemma because its documented training data overlapped the Nadig, Replogle and challenge screens [30].

To control for differences in training data, we refitted PIE, TxPert and Tether-matched on the same 12-screen core pool after excluding each held-out study, any same-line screens, sealed RPE1 in the Replogle fold, CD4+ T cells (evaluated from published DESeq2 fold-change tables without single-cell counts), KOLF2.1J (dropped across all arms when its PIE context-embedding drift check failed) and the shared validation screen HepG2, leaving 5 cell-level training screens per fold (Supplementary Note 1). Under both calibration schemes below, PIE and TxPert used HepG2 as their shared held-out validation screen for checkpoint selection and single-factor least-squares output rescaling, *a* =(*∑ w ŷ y*) / (*∑ w ŷ*^2^) using the target metric’s weights and gene masks, avoiding nested leave-two-studies-out retraining of those single-cell models (Fig. 2c). Target sets per line intersected the targets predicted by both the comparator and Tether-matched, omitting only targets absent from a comparator’s native vocabulary or output. Within each study, held-out lines were averaged equally: H1 and H1R were averaged for H1 with joint bootstrap resampling over their target union, HCT116 and HEK293T were averaged for Orion, and K562 represented Replogle. We defined both Tether-matched calibration schemes before scoring. The restricted scheme (archived as primary) departed from the planned cross-validation calibration rule by calibrating Tether-matched for Orion and Replogle on H1 alone, omitting other eligible studies. We report it alongside the intended multi-study scheme (archived as as_written), which restored all eligible calibration studies for Tether-matched while keeping PIE and TxPert scaled on HepG2.

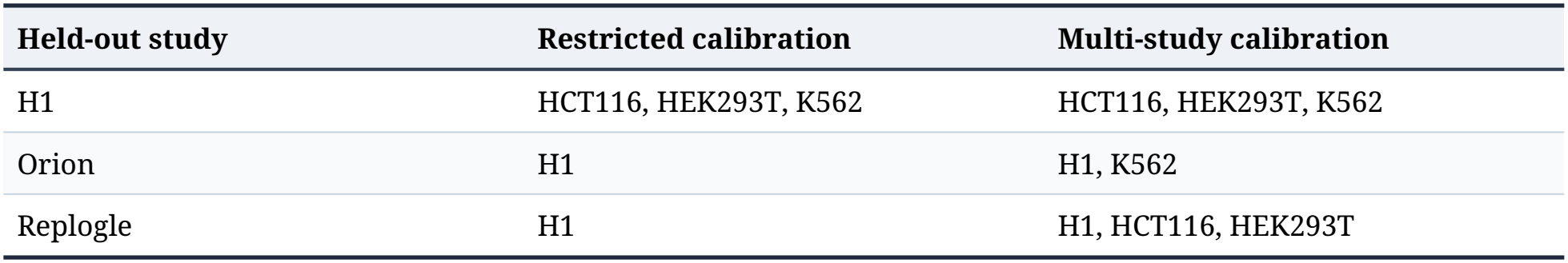

We weighted the three studies equally and applied Holm’s correction across the two comparators to differences in relative loss reduction (*Δr*, comparator minus Tether-matched), estimating 95% CIs and two-sided *P* values from 2,000 within-study target-bootstrap resamples. A contrast of −0.01 corresponds to −1 percentage point of MeanPool loss. Figure 2c shows these contrasts in percent. Inference is conditional on one training run and these three fixed studies. Of the three methods, only Tether-matched underwent selection on the grouped leave-study-out cross-validation folds. RPE1 remained sealed during selection.

We specified comparisons with alternative shrinkage methods after inspecting HCASMC outcomes and included them as secondary analyses in the THP-1 protocol before accessing those outcomes (Supplementary Fig. S1 and Fig. 3b). CPOOL-15 pooled all four components (*s*, *r*, *ρ*, *w*) across the 15-screen library without a neural network. We calibrated CPOOL-15 jointly across all six cross-validation families, selecting (*κ, w*_0_)=(12.0, 0.05) and *a* = 1.7448, and tested sensitivity to fixing *a* at Tether-v2’s value (1.3278).

We added Tether’s shared cross-target mean to the full CellularAI model, z-score-gated CellularAI (CellularAI z-gate), EB-ash, EB-JS and random-effects inverse-variance weighting (RE-IVW) with and without additional residual shrinkage, and also evaluated CellularAI, EB-ash and EB-JS without the shared cross-target mean alongside Rhaister-O ordinary least squares [20,21,28]. To isolate how CellularAI used unperturbed controls across cohorts, we compared the full CellularAI model against ablated variants removing either its singular-value decomposition (SVD) control ridge component (no-SVD) or all unperturbed target controls (control-blind). In a follow-up, non-zero-shot HCASMC calibration-fairness sensitivity check, we also applied unconstrained 10-fold target-cohort cross-validation linear recalibration to PIE, either with a single scalar multiplier or combined with Tether’s shared cross-target mean (Supplementary Table S5).

In a follow-up HCASMC analysis, we benchmarked Tan’s training-only shrinkage rules [36] alongside SCAPE’s sampling-noise-floor context [34] using full-sample scores *R_full_* and paired differences *d R_full_* under WMSE-pb and plain MSE. Our adapted CV-gene and CV-global fits used unweighted observations, excluded the knocked-down gene and required control CPM *≥* 5 (Supplementary Table S7).

### Evaluation metrics, reliability, and statistical inference

We describe comparisons as pre-registered when they were locked on OSF before outcome access. Pre-registered primary tests determined the pre-registered outcomes, while pre-registered secondary checks informed their interpretation. All other comparisons were additional analyses outside the locked primary tests. We specified the follow-up analyses in Supplementary Tables S3–S7 after inspecting the HCASMC outcomes.

An initial H1 split-half check guided our choice of response-weighted pseudobulk mean squared error (WMSE-pb) [18]. For each target *t* and gene *g∈G* (*c, t*), we standardized absolute observed deviations as | *y_ctg_ −med_c, −t, g_* | / (1.4826 *× MAD_c, −t, g_* + 0.05) using the leave-one-target-out median and MAD across perturbations; the + 0.05 floor ensures that the evaluation metric is unaffected by the unfloored Stouffer-*Z* dispersion estimator noted below. Within *G* (*c, t*), we applied min–max normalization, squared the scores and rescaled the resulting WMSE-pb gene weights *w_ctg_* to sum to one. We calculated target loss, effective gene count and relative error reduction as

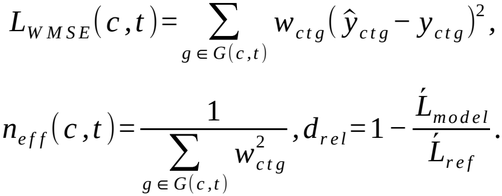

The effective gene count describes how broadly the response weights are distributed across genes. Positive *d_rel_* indicates lower error than the reference method. WMSE-pb emphasizes genes with large standardized observed deviations, whereas plain MSE weights all genes equally. When most genes change weakly, NoChange can lower plain MSE by avoiding noisy predicted shifts. Ridge can lower WMSE-pb by improving predictions under observed-response weighting. The relative performance of these baselines therefore depends on the weighting scheme. Opposite signs of the relative error reductions indicate that neither method improved uniformly across measured genes. To penalize false positives, we also tested method-specific symmetric weights computed separately for each predictor (and for the MeanPool denominator) by replacing | *y_ctg_ −med_c, −t, g_* | with *max* (| *y_ctg_ −med_c, −t, g_* |, | *ŷ_ctg_ −med_c, −t, g_* |) before floored MAD standardization, min–max squaring and normalization, with relative reductions computed against MeanPool’s symmetric loss [44,45].

We randomly divided perturbed cells into a technical duplicate half *A* and an assessment half *B*, with panel mean *PanelMean_B_*. Writing *L*(*ŷ, y*) for the loss of prediction *ŷ* against measurement *y*, we calculated the dynamic-range fraction (DRF) and noise-adjusted gap closure (NGC) as

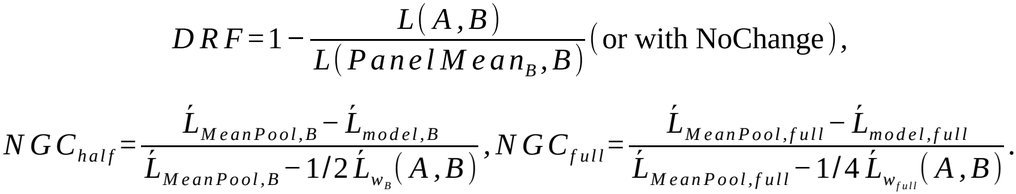

Positive DRF indicates that the response measured in one half predicts the other half better than the chosen benchmark. We treated a median DRF of at least 0.20 (at least 20% error reduction over the benchmark) as a split-half reliability threshold for resolving target-specific differences. NGC estimates the fraction of the gap between MeanPool loss and estimated technical noise closed by a method. Because *NGC_half_* evaluates both MeanPool loss and 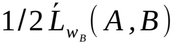 on half *B* using half-*B* weights *w_B_*, whereas *NGC_full_* evaluates full-depth MeanPool loss and 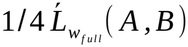 using full-depth weights *w_full_* (assuming inverse-cell-count variance scaling), the two denominators are distinct. Moreover, under outcome-weighted WMSE-pb, noisy weights *w_B_* computed on half *B* correlate with half-*B* sampling fluctuations; across every tested three-way split, coupled WMSE-pb DRF exceeded decoupled DRF, and under outcome-dependent weights the exact identity 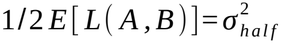 (which holds for unweighted squared error) does not hold exactly. Both *NGC_half_* and *NGC_full_* are therefore approximations under WMSE-pb, motivating three-way decoupled DRF where weights come from an independent third cell partition. Although the single-cell perturbation benchmarking toolkit cell-eval2 calls a split half a “replicate” [46], both halves draw cells from the same experiment and cannot capture variation between biological replicates [63,64].

Follow-up checks included three-way decoupled WMSE-pb using disjoint 1/3 splits of both perturbed and assessment control cells, cross-half debiased plain MSE, plain-MSE calibration, pathway-clustered resampling and weighting-exponent sensitivity across five discrete exponents *γ ∈* {0.0, 0.25, 0.50, 0.75, 1.0} using normalized power weights proportional to *w_ctg_^γ^* for *γ* > 0 and uniform weights 1 / | *G* (*c, t*)| explicitly at *γ* = 0 (Supplementary Table S3). Cross-half debiased plain MSE was defined per target as 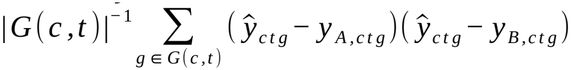 using disjoint 50/50 splits of both perturbed cells and assessment control cells. Under centered, independent split-half errors with predictions independent of assessment errors, this estimator targets noise-free MSE subject to finite-depth pseudobulk log-ratio bias; because PanelMean is constructed from assessment-cohort outcomes, however, it is not independent of target-cohort errors. We also evaluated pseudobulk analogues of normalized absolute error, directional agreement on high-magnitude responses and perturbation discrimination.

We drew 10,000 paired bootstrap resamples of targets within each blind cohort, holding panel-derived losses fixed; cross-validation CIs similarly resampled targets conditional on the fixed evaluation studies rather than treating studies as random draws. We analyzed the cohorts separately and drew no population-level inference across cell types. Only WMSE-pb determined pre-registered outcomes. A **Supported** outcome required the lower confidence bound to exceed 0.02 (2%) for primary comparisons against MeanPool, Ridge and PIE. The threshold was zero for the NoChange and PanelMean companion tests and for Tether-v2 versus Tether-v1. A **Refuted** outcome required an upper bound below zero. All other outcomes were **Inconclusive**.

In HCASMC, Tether-v1 was the sole method in the pre-registered HCASMC primary tests. We tested it sequentially against MeanPool, Ridge and PIE on WMSE-pb. CPOOL, Tether-v2, Tether-v2 (no teloHAEC), PanelMean and plain MSE were additional comparisons outside the pre-registered HCASMC primary tests. To assess whether the vascular lineage or IGVF consortium provenance shared by teloHAEC and HCASMC accounted for the gains, we removed only the endothelial teloHAEC screen from Tether-v2’s 15-screen pooling library. Tether-v2 (no teloHAEC) pooled the remaining 14 screens and retained the unchanged MLP trained on the 12 core screens.

In THP-1, three separately pre-registered primary test families evaluated CPOOL, Tether-v1 and Tether-v2 against MeanPool on the same 563 targets and shared assessment controls, making the three families statistically dependent despite separate specification, each with NoChange and PanelMean companion tests. The Tether-v2 family also included comparisons with Ridge and Tether-v1. Plain MSE, diagnostics and comparisons with alternative shrinkage methods were pre-registered secondary analyses and did not determine pre-registered outcomes. A Bonferroni sensitivity analysis applied *α* / 3, using the lower bound of the two-sided 98.33% bootstrap CI, across the three initial root MeanPool tests, while within-family companion and head-to-head gates used nominal 95% CIs; Bonferroni adjustment therefore did not confer familywise control across every companion test. The decision table distinguished knockdown-specific gains over both MeanPool and PanelMean from gains over MeanPool and NoChange with inconclusive evidence against PanelMean (Supplementary Table S2).

Repeated inspection of the grouped leave-study-out folds during development may have caused cross-validation to overestimate performance on new studies by an unknown amount. In addition, Tether-v2’s frozen all-6-family amplitude of 1.3278 exceeded per-fold nested medians because joint optimization included the high-amplitude H1 family (*m*\* = 2.02). This development optimism concerns the cross-validation estimates; we evaluated the two independent blind cohorts separately. We also chose the zero practical margin for Tether-v2 versus Tether-v1 after inspecting cross-validation gains, so a **Supported** outcome for this comparison indicates reliably lower error in THP-1 rather than an improvement exceeding the 2% margin used against MeanPool.

### Boundary diagnostics, compute, and study protocols

To verify that our benchmark detects target-specific signal, we shuffled target identities across reference responses, swapped Tether-v2’s Stouffer-*Z* shrinkage weights with weights from mismatched decoy targets and measured cosine target retrieval across H1 and H1R using mean normalized target rank (where 1.0 ranks the true target first and 0.5 reflects chance). We then permuted, swapped and thinned unperturbed controls, compared predicted and measured differences between paired cellular states [66,67] and tested an explicit basal-expression gating rule in WTC-11 via partial Spearman correlation between baseline program activity and day 3 versus day 0 response shifts, controlling for 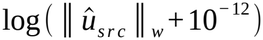. To assess retrospective scale alignment, we fitted two distinct global amplitude diagnostics: full-prediction rescaling (Form 1, *m*\* = *arg min_m_ Ĺ* (*mŷ, y*), reported in cross-validation and THP-1) and residual-only rescaling (Form 2, *a*\* = *arg min_a_Ĺ* (*s* + *a ρ shrink* (*r, w*), *y*), holding *s* (*t*) fixed, reported in HCASMC and THP-1 alongside each model’s frozen *a*). Under fixed gene weights, residual-only loss satisfies 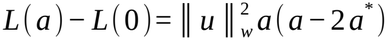, so any frozen amplitude *a* > 2 *a*\* yields higher point-estimate loss than predicting the shared mean *s* (*t*) alone (*a* = 0). In simulated 20-target pilots across 200 random draws (scoring the remaining 543 targets in THP-1 or held-out targets per CV context), WMSE-pb weights were recomputed strictly from the 20 pilot targets (verified invariant to corrupting withheld targets). Each draw minimized pilot WMSE-pb over shrinkage option, closed-form residual amplitude *a* (clipped into the feasible interval) and shared-mean scale *b∈* {0.80, 0.82,*…,* 2.20} (alongside residual-only *a* with *b* = 1) subject to the plain-MSE safety constraint (*L_ref, plain_ − L_plain_*) / *L_MeanPool, plain_ ≥−* 0.005 relative to frozen Tether-v1 (falling back to frozen Tether-v1 if infeasible), reporting empirical medians and 2.5th–97.5th percentiles across the 200 draws in percentage points of MeanPool loss (Fig. 4; Supplementary Table S2). To dissect which internal components drove the neural increment in grouped cross-validation, we compared the full Tether-v2 MLP against gain-only and residual-only head ablations on the 12-screen pool under a fixed shrinkage configuration across folds (*κ* = 24.0, *w*_0_ = 0.05) with nested amplitude calibration and under Tether-v2’s strict-fold settings, and permuted four grouped subsets of the 11 pointwise MLP inputs across scored genes within each target over three repeats while leaving the direct residual skip connection untouched (Supplementary Note 1).

We assessed binary Hallmark shortlist precision@10, continuous Hallmark rank correlation across the 44 eligible programs with at least 10 scored genes and at least one active regulator [65], area under the differential-expression precision–recall curve (DE-AUPRC) and DE sign accuracy (Supplementary Note 1; Supplementary Table S6). In the binary Hallmark shortlist evaluation, basal-expression controls were ranked by own-gene control CPM in the target context with positive direction matching PanelMean sign, comparisons with MeanPool and CPOOL-15 used a pre-specified *±* 0.05 practical-equivalence margin, and the three CD4+ T-cell screens were grouped with H1 and H1R in the probe-based assay group. We evaluated cross-study empirical coverage of target-pooled 90% prediction intervals using per-target root-loss nonconformity scores 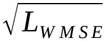 (unscaled), 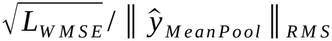 (MeanPool-RMS-scaled) and 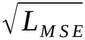, calibrating the exact finite-sample order statistic ⌈ (*n_cal_* + 1)(1 *−α*)⌉ across pooled targets from held-out studies (*n_cal_* = 5,113 across five development studies for blind tests; leave-one-study-out across four studies in CV). Because target-level scores are pooled across studies rather than forming an independent study-level calibration sample, this diagnostic reports empirical target-level root-loss coverage; for context, Dunn et al.’s finite-rank reference *k* / (*k* + 1) for obtaining nontrivial sets under a separate *k*-study group-level construction equals 4 / 5 = 80.0 % for four studies and 5 / 6 = 83.3 % for five (Fig. 5c; Supplementary Note 1) [49,76,77].

In THP-1, secondary diagnostics assessed split-half DRF, three-way decoupled DRF, the estimability of half-depth noise-adjusted gap closure, symmetric-weight WMSE-pb, cross-half debiased MSE under centered independent split-half error assumptions, the reliability of binary Hallmark shortlists, raw-cosine target discrimination across all 563 targets and empirical target-pooled prediction interval coverage. We compared CPOOL-15 and a 15-screen MeanPool baseline (MeanPool-15) with MeanPool, CPOOL-15 with MeanPool-15, Tether-v2 with its 12-screen pool variant, each Tether version with CPOOL at the corresponding library tier, Tether-v2 with its control-blind variant (including the root-mean-square prediction difference divided by MeanPool’s root-mean-square magnitude across all scored entries), and the full CellularAI model with its no-SVD and control-blind ablations. We also repeated the Tether-v2 versus CPOOL-15 comparison at a common amplitude. These extension contrasts complemented the primary comparisons against PanelMean. To assess whether the comparison between Tether-v2 and Ridge depended on gene weighting or cell count, we evaluated plain MSE alongside WMSE-pb and repeated the analysis for knockdowns with *≥* 100 single-target cells. We calculated DE-AUPRC via step-function average precision (sklearn.metrics.average_precision_score) across all genes tested by cell-eval2 excluding the knocked-down gene, averaging over all targets with at least one DE gene (adjusted *p* < 0.05; excluding zero-positive targets). Because cell-eval2 tests a broader gene universe than *G* (*t*), three of the 184 THP-1 targets had DE genes only outside *G* (*t*) and were excluded from the DE sign check (*n* = 181 inside *G* (*t*); in HCASMC, DE sign accuracy averaged across all *n* = 566 targets with at least one cell-eval2 DE gene having nonzero observed log_2_ *FC*), with exact zero predictions counted as incorrect (giving 0% for NoChange) and 50% treated as a random-sign reference. Additional pre-registered procedural sensitivity checks verified robustness to restricting targets to *n_eff_ ≥* 30, additionally excluding own-gene HGNC aliases in *G* (*t*) across all 563 targets (updating the mask for five targets) and pooling input and assessment control cells (*C_in_* + *C_assess_*) (Fig. 3 and Supplementary Table S2).

Separate analyses of synthetic count generation evaluated a base negative-binomial count emitter (*R*_3_) and its post-emission refinement chain (*R*_4_). The base emitter *R*_3_ scaled control-estimated dispersion by 0.5 *×*, re-pinned counts to the predicted mean and applied dual-moment matching, whereas *R*_4_ added four post-emission count-adjustment stages: count decoding, L1-norm library-size mapping, mean-preserving count refinement and Wilcoxon-based cell selection. The predictor–emitter interaction was defined as [ *S* (*Tether, R*_4_)*−S* (*Tether, R*_3_)]*−*[ *S* (*MeanPool, R*_4_)*−S* (*MeanPool, R*_3_)] in Virtual Cell Challenge composite points. Unbiased Gaussian-kernel *MMD*^2^ distance to real perturbed cells, *d* ( *X*), was computed across 50 control-fitted log ( 1 + *CPM*) principal components at the control median-heuristic bandwidth *h* and normalized relative to hold-out real controls compositionally shifted to the predicted mean (*R*_1 *h*_) in control-to-replicate gap units, *Δ̃*( *R*_3_)= *mean_t_* [ *d* ( *R*_1*h*_)*−d* ( *R*_3_)] / *mean_t_* [ *d* ( *CTL*)*−d* (*POS*)], with Bonferroni 97.5% CIs across the two primary emitter arms *R*_3_ and *R*_4_. This diagnostic measures multivariate 50-PC distributional discrepancy rather than individual gene marginals directly (Fig. 5d–e; Supplementary Note 1). Neither synthetic cells nor split halves served as biological replicates.

Standalone model execution was computationally lightweight and reproducible on a single workstation GPU (Supplementary Table S8). Fitting, predicting and saving standalone Tether-v1 took 217.6 s (3.6 min), and fitting, calibrating, predicting and saving standalone Tether-v2 took 525.4 s (8.8 min), whereas the full pipeline including companion ablation arms took 2,888 s and used up to 20.0 GiB of peak host RAM (resident set size). A fresh HCT116 fold fit ran in 221.4 s (3.7 min) with 12.1 GiB peak host RAM and reproduced all weights and predictions bitwise (maximum absolute difference 0.0 within the pinned software environment); bitwise reproducibility was verified on this tested HCT116 fold. Supplementary Note 1 and Supplementary Tables S8–S10 document the implementation, hardware specifications, computational costs, terminology and DOME checklist [60].

We kept the fitted methods frozen after identifying two minor implementation defects: one non-primary inverse-variance weight in an unreported early development pooling pilot lacked a square (none of the displayed RE-IVW comparators in Supplementary Tables S2 and S5 were affected), and the reference-screen Stouffer-*Z* robust dispersion estimator (1.4826 *× M A D*) applied no lower bound to the median absolute deviation, unlike the WMSE-pb evaluation metric which includes a + 0.05 floor (Supplementary Note 1). After inspecting the HCASMC outcomes, we shifted the paper’s emphasis from Tether-v2 to CPOOL while retaining all pre-registered tests and reporting commitments (Supplementary Note 1). The table below summarizes the four archived Open Science Framework (OSF) pre-registrations:

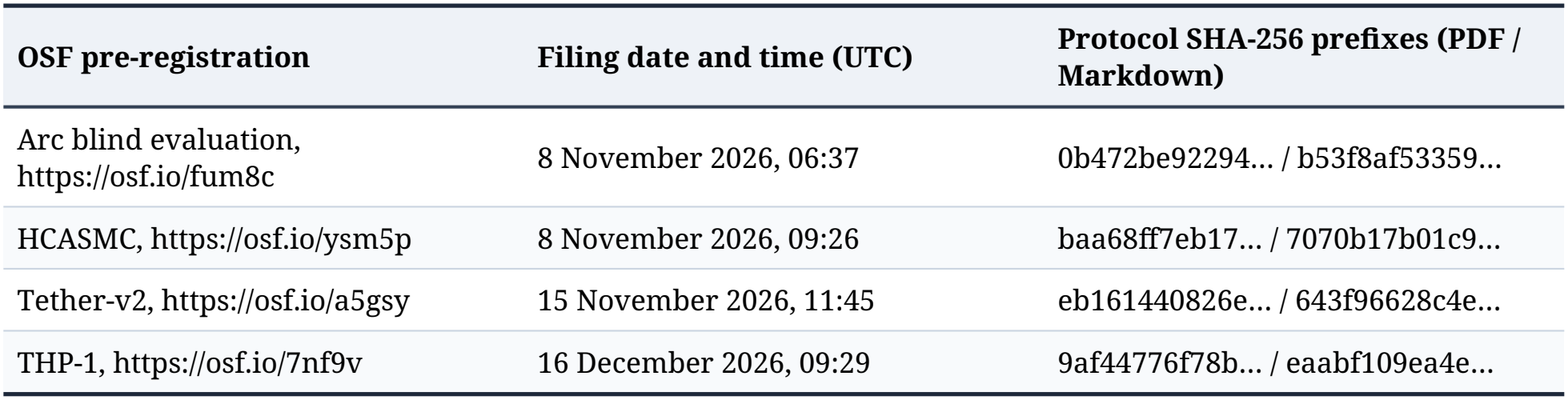

| **OSF pre-registration** | **Filing date and time (UTC)** | **Protocol SHA-256 prefixes (PDF / Markdown)** |
|---|---|---|
| Arc blind evaluation, https://osf.io/fum8c | 8 November 2026, 06:37 | 0b472be92294… / b53f8af53359… |
| HCASMC, https://osf.io/ysm5p | 8 November 2026, 09:26 | baa68ff7eb17… / 7070b17b01c9… |
| Tether-v2, https://osf.io/a5gsy | 15 November 2026, 11:45 | eb161440826e… / 643f96628c4e… |
| THP-1, https://osf.io/7nf9v | 16 December 2026, 09:29 | 9af44776f78b… / eaabf109ea4e… |

Supplementary Note 1 provides the full registration history, details of the pending evaluation, prior-exposure declarations, protocol amendments and implementation checks.

## Declarations and Availability

### Author contributions

Moutaz Helal contributed to conceptualization, methodology, software, formal analysis, investigation, writing the original draft, and review and editing. Angela Riedel contributed to supervision, funding acquisition, and review and editing.

## Acknowledgements and AI-assistance disclosure

We thank the researchers and consortium members who generated and shared the Perturb-seq datasets used in this study [1–3,52–57,61,62,66,67].

The authors defined the research scope, scientific direction and core framing of the paper and made all study decisions. AI assistants (Anthropic Claude, Google Gemini and OpenAI) supported coding, data retrieval, unit testing, literature searches, metadata verification and manuscript editing. All AI-assisted outputs were validated by the authors through automated unit and guard tests, independent dual-implementation bitwise scoring parity checks, SHA-256 artifact provenance verification, primary-source citation checks and full author review of all code, analyses and text; the authors take full scientific responsibility for all content.

## Data, code, and pre-registration availability

All source datasets are publicly available through the original repositories and accessions listed in Supplementary Table S1. The four pre-registered study protocols are publicly archived on OSF Registries (https://osf.io/ysm5p, https://osf.io/7nf9v, https://osf.io/fum8c and https://osf.io/a5gsy).

Frozen prediction archives for the pending third blind evaluation (Arc contexts D, E and F) embed unperturbed control profiles from the unreleased competition dataset within their registered SHA-256 hashes and therefore cannot be released publicly before official dataset publication; they are preserved locally and can be made available confidentially to journal editors and reviewers upon request, subject to Arc data-use terms. Public exports exclude all associated per-context records.

Reference code is publicly available at https://github.com/moutazhelal/tether-crispri under the MIT license, with a versioned Zenodo snapshot archived upon public release, and will be maintained for archival reproducibility and critical bug fixes for at least two years after publication. Original summary data and this preprint carry a CC BY 4.0 license. We plan to release a separate archive of pretrained weights under CC BY-NC-SA 4.0 to respect upstream source-screen licensing.

