## Supplementary Information (Supplementary Note 1, Supplementary Figure S1, and Supplementary Tables S1-S10) for "Calibrated Shrinkage Pooling and Transfer Boundaries for Zero-Shot CRISPRi Perturbation Prediction"

#### Supplementary Note 1: Preprocessing, Protocol History, and Transparency Disclosures

*Note on analysis labels.* Throughout the main text and supplement, we describe comparisons as **pre-registered** when they were locked on the Open Science Framework (OSF) before outcome access. **Pre-registered primary** tests determined the pre-registered outcomes, while **pre-registered secondary** checks informed their interpretation. All other comparisons were additional analyses outside the locked primary tests. We specified the follow-up analyses in Supplementary Tables S3–S7 after inspecting the HCASMC outcomes.

##### Response construction and study separation

We aligned human gene symbols to a canonical 18,533-gene HUGO Gene Nomenclature Committee (HGNC) axis [1] and pooled counts separately for each perturbation and its controls. We calculated $\log_2$ fold changes from counts per million (CPM), adding the same $+2$ CPM offset to both groups,

$$\log_2\left(\frac{CPM_{pert}+2}{CPM_{ctrl}+2}\right).$$

Because CPOOL and Tether operate on pseudobulk fold-change profiles, for primary human CD4+ T cells we used Zhu et al.’s published DESeq2 differential-expression tables, which provide per-gene $\log_2$ fold changes and baseline expression levels, directly rather than reprocessing the study’s released single-cell count matrices [2]. An availability mask distinguished unmeasured genes from measured genes with zero counts.

The 11,961-gene training filter retained genes with mean control CPM $\geq 5$ in at least one of the three public Arc Institute Virtual Cell Challenge 2026 validation contexts, which are distinct from the unreleased final contexts D, E and F. For each knockdown target $t$, the evaluation set $G(t)$ included genes measured in both the target cell type and at least one reference screen. We required control CPM $\geq 5$ in the target cell type and excluded the knocked-down gene itself. We required at least 10 scored genes per target ($|G(t)| \geq 10$), at least 20 perturbed cells per target in evaluated screens (exempting CD4+ T cells because published DESeq2 fold-change tables were used rather than single-cell counts) and at least 40 perturbed cells ($\geq 20$ per half) for standard split-half reliability analyses. That

40-cell split-half filter covered $n=299$ targets in H1, $n=653$ in K562 from Replogle single-cell counts, $n=693$ in KOLF2.1J, $n=672$ in HCT116, $n=702$ in HEK293T, $n=970$ of 971 in HCASMC and $n=557$ of 563 in THP-1. Intentional H1 downsampling arms subsampled down to 8 and 16 cells per half, and the pre-registered all-target THP-1 DRF check evaluated all 563 targets including six below 40 cells, with virtually identical results on the 557-target subset.

We restricted predictions to targets profiled in at least one reference screen. From the unperturbed cell type, we used only control cells and the identifiers of the intended knockdown targets. We make no claim for targets absent from all reference screens. Supplementary Table S1 lists the 12 core and 3 additional reference screens that comprise the full 15-screen library.

For grouped leave-study-out cross-validation, we withheld each of five studies in turn. These studies covered six cell families because Orion contributed both HCT116 and HEK293T, alongside Replogle K562, KOLF2.1J, H1 and CD4+ T cells. When evaluating the 15-screen library, we withheld the additional VIPerturb K562 screen together with Replogle. We treated H1 (training split) and H1R (validation and test splits) as one human embryonic stem cell system.

We fitted the final methods using all reference studies. The fits included H1, which served as the Virtual Cell Challenge 2025 training set and benchmark tuning set, and H1R. We first trained Tether-v1 on the 12 core screens using a combined cosine and magnitude loss that included the knocked-down gene. We subsequently trained Tether-v2 on the same 12 screens using response-weighted pseudobulk mean squared error (WMSE-pb), excluding the knocked-down gene from the loss. Each version used a separately trained, bounded three-layer pointwise multilayer perceptron (MLP).

Tether-v1 estimated its shared response, response scale and shrinkage weights from the 12 core screens. For Tether-v2, we expanded only the pool used to estimate these quantities ($s$, $\rho$, $w$), adding VIPerturb K562, DLD-1 and teloHAEC to give 15 screens, while retaining the trained MLP, input pooled residual and features, scored target set and gene mask from the 12-screen configuration to assess expanding those statistical terms without retraining the network. By contrast, non-neural CPOOL-15 pooled all four components ($s$, $r$, $\rho$, $w$) across all 15 screens.

### Pointwise MLP input features and boundary-diagnostic methods

**Pointwise MLP input features.** For each target cell type $c$, knockdown target $t$ and gene $g$ on the 18,533-gene axis, let $S_c(t)$ denote the permitted reference screens measuring target $t$, $a_{jg} \in \{0,1\}$ denote gene availability in screen $j \in S_c(t)$, $\delta_{jtg}$ denote the centered, response-scaled library fold change in screen $j$ (denoted $r_{jtg}$ in the main Methods equations), and $b_{cg}$ and $b_{jg}$ denote unperturbed control CPM profiles. The shared three-layer MLP ($11 \rightarrow 64 \rightarrow 64 \rightarrow 2$, 5,058 parameters, GELU activations, identity-initialized output layer) produces two raw outputs $(o_{g,0}, o_{g,1})$ mapped to $gain_g = \exp(\tanh(o_{g,0}) \log 1.25) \in (0.80, 1.25)$ and $resid_g = 0.10 \tanh(o_{g,1}) \in (-0.10, +0.10)$. Feature 0 enters both the input layer and the multiplicative-additive skip connection without standardization ($out_g = X_{g,0} \cdot gain_g + resid_g$); features 1–10 are z-standardized as $(x - \mu)/(\sigma + 10^{-6})$ using means and standard deviations estimated on a deterministic training subsample (every fifth training perturbation, every seventh gene). In control-blind variants, target-context $\ell_{cg} = \log(1 + b_{cg})$ (feature 5) is replaced at both training and inference by the availability-weighted mean $\log(1 + b_{jg})$ across all training reference screens, feature 6 is re-ranked on that replaced vector and feature 8 is recomputed as the resulting difference from $\acute{\ell}_g^{ref}$ (with z-standardization fitted to the masked training inputs; target-cell assessment controls are used only for evaluation masks $G(c,t)$ and never read by the model). For zero-support entries ($n_g = 0$ on the 18,533-gene axis), ratios dividing by $n_g$ default to 0.

| Index | Feature | Definition | Standardization |
|---:|---|---|---|
| 0 | Pooled reference response | $\acute{\delta}_g = (\sum_j a_{jg} \delta_{jtg}) / n_g$ (skip connection) | Raw ($\mu = 0, \sigma = 1$) |
| 1 | Measuring-screen count | $n_g = \sum_{j \in S_c(t)} a_{jg}$ | z-standardized |
| 2 | Sign-agreement score | $\left\lvert (\sum_j a_{jg} sign(\delta_{jtg})) / n_g \right\rvert \sqrt{max(n_g, 1)}$ | z-standardized |
| 3 | Cross-screen spread | $\sqrt{max\left(n_g^{-1} \sum_j a_{jg} \delta_{jtg}^2 - \acute{\delta}_g^2, 0\right)}$ | z-standardized |
| 4 | Within-target magnitude rank | Percentile rank of $\lvert \acute{\delta}_g \rvert$ in $[0,1]$ across the 18,533-gene vector | z-standardized |
| 5 | Target-context log-CPM | $\ell_{cg} = \log(1 + b_{cg})$ in unperturbed target controls | z-standardized |
| 6 | Target-context expression rank | Percentile rank of $\ell_{cg}$ in $[0,1]$ across the 18,533-gene vector | z-standardized |
| 7 | Reference mean log-CPM | $\acute{\ell}_g^{ref} = n_g^{-1} \sum_j a_{jg} \log(1 + b_{jg})$ | z-standardized |

| Index | Feature | Definition | Standardization |
|---:|---|---|---|
| 8 | Baseline expression difference | $\ell_{cg} - \acute{\ell}_g^{ref}$ | z-standardized |
| 9 | Reference gene responsiveness | $n_g^{-1} \sum_j a_{jg} \log\left(1 + mean_{t'} \lvert \delta_{jt'g} \rvert\right)$ | z-standardized |
| 10 | Log absolute pooled response | $\log\left(1 + \lvert \acute{\delta}_g \rvert\right)$ | z-standardized |

**Cross-study empirical target-pooled prediction intervals.** For each target $t$ in study $c$, we defined the per-target root-loss nonconformity score as $e(c,t) = \sqrt{L_{WMSE}(c,t)}$ (unscaled WMSE-pb), $e(c,t) = \sqrt{L_{WMSE}(c,t)} / \| \hat{y}_{MeanPool}(c,t) \|_{RMS}$ (MeanPool-RMS-scaled WMSE-pb) or $e(c,t) = \sqrt{L_{MSE}(c,t)}$ (plain MSE). To form nominal 90% ($\alpha = 0.10$) target-pooled prediction intervals, we computed the exact finite-sample split-conformal order statistic $\lceil (n_{cal}+1)(1-\alpha) \rceil$ across pooled targets from held-out studies ($n_{cal} = 5,113$ across five development studies for HCASMC and THP-1; leave-one-study-out across four studies in cross-validation) and measured the empirical fraction of target-study knockdowns satisfying $e(c,t) \le \hat{q}_{90}$. Because target-level scores are pooled across studies rather than forming an independent study-level calibration sample, this diagnostic reports empirical target-level root-loss coverage rather than a distribution-free study-level guarantee; for context, Dunn et al.’s finite-rank reference $k/(k+1)$ [3] for obtaining nontrivial sets under a separate $k$-study group-level construction equals $4/5 = 80.0\%$ for four studies and $5/6 = 83.3\%$ for five, and cross-study heterogeneity inconsistent with reliable pooled calibration is shown directly by the 3.28× spread in 90th-percentile errors and the plain-MSE coverage collapse in THP-1. As a complementary cross-validation check on selective abstention, restricting Tether-v2 predictions to the half of targets with the strongest Stouffer-evidence support across reference screens changed its cross-validation WMSE-pb gain over MeanPool by −0.70 percentage points (95% CI, −1.51 to 0.17), offering no evidence that reference-support filtering improves transfer.

**Binary MSigDB Hallmark shortlist precision@10.** For each of the 50 MSigDB Hallmark gene sets [4] containing at least 15 measured genes in the target cell type, we scored every knockdown by the difference between its mean fold change on pathway genes and its mean fold change on all other measured genes. Each method nominated a shortlist of the 10 knockdowns with the largest predicted absolute program score and predicted effect direction (up or down). The basal-expression comparator ordered targets by their own-gene control CPM in the target cell type and assigned positive direction matching the sign of PanelMean’s program score. A shortlisted knockdown counted as a confirmed hit only when the observed program score moved in the same direction and exceeded an expression-matched random-gene-set null ($|z| \geq 3$ across 2,000 random gene sets). A context was classified as decidable only if its mean hit prevalence fell within 2%–50% and, whenever a split-half technical replicate was available, the real replicate exceeded random picks by at least 0.20, corresponding to two additional confirmed hits out of 10; CD4+ T cells lacked an evaluated split-half reliability check because we used the published DESeq2 fold-change tables rather than single-cell counts. Comparisons with MeanPool and CPOOL-15 used a pre-specified $\pm 0.05$ practical-equivalence margin, so the H1/H1R contrast of 0.033 (95% CI, 0.013–0.052) straddled 0.05 and was classified as inconclusive; in assay-group summaries, the three primary human CD4+ T-cell DESeq2 screens were grouped with probe-based H1 and H1R.

**Negative-binomial synthetic count emitter.** To test whether converting predicted pseudobulk fold changes into synthetic single-cell counts preserves single-cell distributions, we evaluated a base negative-binomial count emitter ($R_3$) and its post-emission refinement chain ($R_4$). The base emitter $R_3$ scaled control-estimated dispersion by $0.5\times$, re-pinned counts to the predicted mean and applied dual-moment matching, whereas $R_4$ added four post-emission count-adjustment stages: count decoding, L1-norm library-size mapping, mean-preserving count refinement and Wilcoxon-based cell selection. The predictor–emitter interaction was defined as $[S(Tether, R_4) - S(Tether, R_3)] - [S(MeanPool, R_4) - S(MeanPool, R_3)]$ in Virtual Cell Challenge composite points. For each target, synthetic perturbed cells ($R_3$) were compared against real held-out perturbed cells and against hold-out real control cells compositionally shifted to the same predicted (or true) perturbation mean and re-pinned ($R_{1h}$). We quantified multivariate 50-PC distributional fidelity using unbiased Gaussian-kernel $MMD^2$ distance $d(X)$ across 50 control-fitted $\log(1+CPM)$ principal components at the control median-heuristic bandwidth $h$, normalized in control-to-replicate gap units as $\tilde{\Delta}(R_3) = mean_t[d(R_{1h}) - d(R_3)] / mean_t[d(CTL) - d(POS)]$ (negative values denote worse 50-PC distributional fidelity than shifted real controls), with Bonferroni 97.5% CIs across the two primary emitter arms ($R_3$ and $R_4$).

#### Matched 12-screen retraining and calibration sensitivity

We refitted PIE [5] and TxPert [6] on the same 12-screen core pool used for the matched Tether comparisons after excluding each held-out study, same-line screens, sealed RPE1 in the Replogle fold, CD4+ T cells (evaluated from published DESeq2 fold-change tables without single-cell counts), KOLF2.1J (dropped across all arms when its PIE context-embedding drift check failed) and the validation screen HepG2, leaving 5 cell-level training screens per fold. Under both calibration schemes below, PIE and TxPert used HepG2 as their shared held-out validation screen for checkpoint selection and single-factor least-squares output rescaling, $a = (\sum w \hat{y} y) / (\sum w \hat{y}^2)$ using the target metric’s weights and masks, avoiding nested leave-two-studies-out retraining of those single-cell models. Within each study, held-out lines were averaged equally (H1 and H1R averaged for H1 with joint bootstrap resampling over their target union; HCT116 and HEK293T averaged for Orion; K562 for Replogle), and each line scored the intersection of targets predicted by both the comparator and Tether-matched (omitting only targets absent from a comparator’s native vocabulary/output). Tether-matched used the Tether-v2 architecture on the matched 12-screen panel, Tether-matched + HepG2 added HepG2 to calibration, and Tether-v1-matched used the Tether-v1 architecture on the same 12 screens.

We specified both Tether-matched calibration schemes before scoring. The restricted calibration scheme (archived as primary) departed from the planned cross-validation calibration rule by calibrating Tether-matched for Orion and Replogle on H1 alone, omitting other eligible studies. The intended multi-study calibration scheme (archived as as_written) restored all remaining eligible studies for Tether-matched while PIE and TxPert remained scaled on HepG2.

| Held-out study | Restricted calibration | Multi-study calibration |
| --- | --- | --- |
| H1 | HCT116, HEK293T, K562 | HCT116, HEK293T, K562 |
| Orion | H1 | H1, K562 |
| Replogle | H1 | H1, HCT116, HEK293T |

All matched comparisons used cross-validation. We calculated relative loss reduction ($r$) against the equal-weight average of reference responses, MeanPool, where $r = d_{rel} = 1 - L_{model} / L_{ref}$. For each comparator, we subtracted the relative loss reduction of Tether-matched from that of the comparator and averaged the resulting differences ($\Delta r$) with equal weight across the three studies, estimating 95% CIs and two-sided $P$ values from 2,000 within-study target-bootstrap resamples conditional on one training run and these three fixed studies. Negative differences favor Tether-matched on the corresponding metric.

We applied Holm’s adjustment across the two comparators to WMSE-pb equal-study comparisons. Plain mean squared error (MSE) was secondary and unadjusted. Metric disagreement indicates that the two contrasts had opposite signs.

| Comparator | Calibration | WMSE-pb Δr [95% CI] | Holm $P$ | Plain MSE Δr [95% CI] | Interpretation |
| --- | --- | --- | --- | --- | --- |
| PIE, nested refit | Restricted | −0.019 [−0.061, 0.024] | 0.4038 | 0.155 [0.139, 0.172] | Metric disagreement |
| PIE, nested refit | Multi-study | −0.159 [−0.192, −0.129] | 0.0020 | −0.007 [−0.013, −0.002] | Concordant |
| TxPert, nested refit | Restricted | −0.164 [−0.232, −0.098] | 0.0020 | 0.006 [−0.029, 0.036] | Metric disagreement |
| TxPert, nested refit | Multi-study | −0.310 [−0.370, −0.256] | 0.0020 | −0.151 [−0.188, −0.124] | Concordant |

Because the equal-study averages pool across three heterogeneous studies, the table below lists the per-study WMSE-pb contrasts ($\Delta r$, comparator minus Tether-matched). Even under multi-study calibration for Tether-matched, Orion favored PIE (+0.049 [0.021, 0.070]) and edged TxPert (+0.043 [−0.003, 0.080]), while H1 and Replogle drove the equal-study advantage for Tether-matched.

| Comparator | Calibration | H1 WMSE-pb Δr [95% CI] | Orion WMSE-pb Δr [95% CI] | Replogle WMSE-pb Δr [95% CI] |
| --- | --- | --- | --- | --- |
| PIE, nested refit | Restricted | −0.409 [−0.497, −0.332] | 0.124 [0.095, 0.152] | 0.228 [0.142, 0.329] |
| PIE, nested refit | Multi-study | −0.409 [−0.497, −0.332] | 0.049 [0.021, 0.070] | −0.118 [−0.150, −0.094] |
| TxPert, nested refit | Restricted | −0.771 [−0.942, −0.616] | 0.126 [0.080, 0.168] | 0.152 [0.042, 0.271] |
| TxPert, nested refit | Multi-study | −0.771 [−0.942, −0.616] | 0.043 [−0.003, 0.080] | −0.202 [−0.267, −0.146] |

Under restricted calibration, the equal-study comparison with PIE reversed direction when genes received equal weight (plain MSE $\Delta r = 0.155$; 95% CI, 0.139–0.172). For TxPert, the plain MSE point estimate was slightly positive, with an interval spanning zero (0.006; 95% CI, −0.029 to 0.036). The estimated advantage of Tether-matched concentrated under observed-response weighting, with no uniform gain across all measured genes. Under multi-study calibration, both equal-study metrics favored Tether-matched over both HepG2-scaled comparators, while Orion still favored PIE. Only Tether underwent model selection on these folds, and PIE and TxPert did not receive multi-study calibration. The confidence intervals are conditional on one training run and three fixed studies.

The number of targets available for scoring varied across comparators and cross-validation cohorts.

| Cross-validation coverage | H1 | H1R | HCT116 | HEK293T | K562 |
| --- | --- | --- | --- | --- | --- |
| PIE | 150 | 150 | 672 | 678 | 668 |
| TxPert | 137 | 144 | 651 | 657 | 665 |

The model-specific estimates below use the targets scored for each comparator. NR indicates that the corresponding value was not exported in the underlying evaluation output.

| Target set | Method vs MeanPool | WMSE-pb $r$, restricted | WMSE-pb $r$, multi-study | Plain MSE $r$, both schemes |
| --- | --- | --- | --- | --- |
| PIE | PIE, nested refit | −0.121 | −0.121 | NR |
| PIE | Tether-matched | −0.102 | 0.038 | NR |
| PIE | Tether-matched + HepG2 | −0.033 | 0.048 | NR |
| PIE | Tether-v1-matched | 0.010 | 0.050 | NR |
| TxPert | TxPert, nested refit | −0.274 | −0.274 | NR |
| TxPert | Tether-matched | −0.110 | 0.036 | NR |

We did not record effective gene counts separately for these matched comparisons.

#### Model development and interpretation of cross-validation results

During development prior to final freezing, an informal screening pass informed our final Tether-v1 configuration, and we audited the inverse-MeanPool-loss calibration procedure separately. After freezing Tether-v1, our pre-registered Arc study protocol (https://osf.io/fum8c) allowed a single replacement attempt; we used that attempt to test whether adding a context-specific amplitude multiplier would improve cross-validation accuracy.

The multiplier yielded a mean gain of 3.01 percentage points of MeanPool error in an analysis that was not pre-registered. Only 3 of 6 cross-validation cell families improved, fewer than the 4 required. Excluding H1 reduced the mean gain to 0.13 percentage points (95% CI, −0.17 to 0.41), which also failed the requirement for a positive lower confidence bound. We retained the frozen Tether-v1 and registered Tether-v2 separately.

During Tether-v2 selection, we kept hTERT-RPE1 (RPE1; $n=97$ targets) sealed as an internal check on model selection. RPE1 was not an external blind cohort. We subsequently included it in the final 12-screen fit before freezing the methods for HCASMC and THP-1. The frozen Tether-v2 amplitude of 1.3278 exceeded per-fold nested cross-validation medians because joint all-6-family calibration included the high-amplitude H1 family ($m^*=2.02$). Because we inspected the held-out training folds during model selection, cross-validation may overestimate the performance of both learned extensions in new studies by an unknown amount.

After inspecting the cross-validation gains, we set the practical margin to zero for comparisons of Tether-v2 with Tether-v1 in stimulated THP-1 macrophages and in the pending Arc evaluation. Meeting this criterion supports reliably lower error in the tested context rather than a gain exceeding the 2% margin used against MeanPool. We consider ablation differences within the variability across random seeds unresolved.

The table below summarizes the cross-validation results, component ablations, passive-control checks and MSigDB Hallmark shortlist comparisons cited in the main text. Unless otherwise indicated, all estimates come from the six cell families in the grouped leave-study-out cross-validation folds inspected during development. These analyses were not pre-registered. The abbreviation pp denotes percentage points of MeanPool weighted error.

| Category | Comparison | WMSE-pb (unless noted) | Plain MSE (%) |
| --- | --- | ---: | ---: |
| 6-family CV vs MeanPool | CPOOL | 7.3% | 27.5% |
| 6-family CV vs MeanPool | Tether-v1 | 7.7% | 26.9% |
| 6-family CV vs MeanPool | Tether-v2 | 9.2% [8.6%, 9.9%] | 27.3% [26.0%, 28.6%] (Table S3) |
| 6-family CV vs MeanPool | Ridge | 4.8% | −43.9% |
| 6-family CV vs MeanPool | NoChange | −6.7% | 30.8% |
| Matched-library contrast (CV, non-additive) | Tether-v1 vs CPOOL (12-screen, fixed frozen settings; nested re-selection: 0.35%) | 1.15% (1.147%) | NR |
| Matched-library contrast (CV, non-additive) | Tether-v2 vs CPOOL-15 (15-screen, fixed frozen settings) | 1.49% | NR |
| 12-to-15-screen expansion (CV, pp) | Fixed settings, vs 12-screen panel | −0.53 | NR |
| 12-to-15-screen expansion (CV, pp) | Fixed settings, vs shared component only | −0.41 | NR |
| 12-to-15-screen expansion (CV, pp) | Nested model reselection | 0.52 | NR |
| Passive controls (CV, pp) | Genuine vs control-blind model | 0.01 | NR |

| Category | Comparison | WMSE-pb (unless noted) | Plain MSE (%) |
| --- | --- | ---: | ---: |
| Passive controls (CV, pp) | Genuine vs permuted controls, Tether-v1 | −0.109 | NR |
| Passive controls (CV, pp) | Genuine vs permuted controls, Tether-v2 | −0.048 | NR |
| Passive controls (cohort, %) | Tether-v2 vs control-blind, HCT116 | −0.13% | NR |
| Passive controls (cohort, %) | Tether-v2 vs control-blind, HEK293T | −0.22% | NR |
| Hallmark precision@10 vs Basal expression (CV) | Probe-based assays (Δ precision@10) | 0.115 [0.086, 0.145] | — |
| Hallmark precision@10 vs Basal expression (CV) | 3′ droplet assays (Δ precision@10) | 0.109 [0.074, 0.149] | — |
| Hallmark precision@10 vs Basal expression (CV) | 5′ fixed-cell assays (Δ precision@10) | 0.098 [0.060, 0.137] | — |
| Hallmark precision@10 vs MeanPool (CV) | Probe-based assays (Δ precision@10) | 0.058 [0.042, 0.074] | — |
| Hallmark precision@10 vs MeanPool (CV) | Probe-based, CD4+ T cells without H1/H1R | 0.075 [0.053, 0.098] | — |
| Hallmark precision@10 vs MeanPool (CV) | Probe-based, H1/H1R only | 0.033 [0.013, 0.052] | — |
| Hallmark precision@10 vs MeanPool (CV) | 3′ droplet assays (Δ precision@10) | 0.018 [−0.001, 0.038] | — |
| Hallmark precision@10 vs MeanPool (CV) | 5′ fixed-cell assays (Δ precision@10) | 0.005 [−0.013, 0.023] | — |
| Hallmark precision@10 vs CPOOL-15 (CV) | Probe-based assays (Δ precision@10) | 0.001 | — |
| Hallmark precision@10 vs CPOOL-15 (CV) | 3′ droplet assays (Δ precision@10) | −0.005 | — |
| Hallmark precision@10 vs CPOOL-15 (CV) | 5′ fixed-cell assays (Δ precision@10) | −0.001 | — |

**Mechanistic dissection of the Tether-v2 MLP (follow-up cross-validation).** To determine which internal heads and input feature groups drove the neural increment over CPOOL in grouped leave-study-out cross-validation, we compared the full network against versions retaining only the multiplicative gain head or only the additive residual head on the 12-screen pool under two calibration modes: (i) **fixed-shrinkage nested amplitude**, which holds the shrinkage configuration fixed across folds at $\kappa = 24.0, w_0 = 0.05$ and refits only amplitude $a$ nested across folds (producing lower absolute scores than the headline grid-selected CV results of 7.7% for 12-screen Tether-v1 and 9.2% for 15-screen Tether-v2 because $(\kappa, w_0)$ is not re-optimized per fold), and (ii) **strict-fold fixed settings**, which evaluates each head ablation under 12-screen Tether-v2’s strict-fold nested $(\kappa, w_0, a)$ choices (where full 12-screen Tether-v2 reaches 8.72% versus 7.18% for CPOOL forced onto Tether-v2’s settings and 7.34% for CPOOL at its own 12-screen strict-fold settings, yielding a strict-fold increment of 1.379 percentage points). We also permuted four grouped subsets of the 11 pointwise MLP inputs across scored genes within each target over 3 repeats each while leaving the direct residual skip connection (feature 0) untouched.

| MLP component ablation (12-screen 6-family CV vs MeanPool) | Fixed-shrinkage nested-amplitude WMSE-pb % [95% CI] | Strict-fold fixed-settings WMSE-pb % [95% CI] |
| --- | --- | --- |
| Full Tether-v2 MLP | 7.49 [6.57, 8.40] | 8.72 [8.01, 9.43] |
| Multiplicative gain head only | 6.94 [6.02, 7.84] | 8.28 [7.58, 8.97] |
| Additive residual head only | 5.54 [4.58, 6.43] | 7.54 [6.97, 8.13] |
| CPOOL (no neural head, same settings) | 5.46 [4.59, 6.28] | 7.18 [6.63, 7.77] |

| Permuted feature group (indices among 11 MLP inputs) | Fixed-shrinkage nested drop (pp) | Share of 2.033 pp nested increment (%) | Strict-fold drop (pp) | Share of 1.379 pp strict-fold increment (%) |
| --- | ---: | ---: | ---: | ---: |
| Reference magnitude & screen count (0, 1, 4, 10) | 1.904 | 93.6 | 1.448 | 105.0 |
| All basal-expression features (5, 6, 7, 8) | 0.209 | 10.3 | 0.126 | 9.1 |
| Target-cell control features only (5, 6, 8) | 0.106 | 5.2 | 0.050 | 3.7 |

| Permuted feature group (indices among 11 MLP inputs) | Fixed-shrinkage nested drop (pp) | Share of 2.033 pp nested increment (%) | Strict-fold drop (pp) | Share of 1.379 pp strict-fold increment (%) |
| --- | ---: | ---: | ---: | ---: |
| Cross-screen agreement & specificity (2, 3, 9) | 0.198 | 9.7 | 0.087 | 6.3 |

*Note:* Under fixed-shrinkage nested-amplitude calibration, the multiplicative gain head retained 73% of the 2.033 percentage-point increment (7.49% minus 5.46%) of the full MLP over CPOOL. In the permutation table, percentage shares use unrounded drops divided by unrounded denominators (2.033 pp nested; 1.379 pp strict-fold Tether-v2 minus CPOOL at its own 12-screen strict-fold settings, 8.72% minus 7.34%); permuting reference magnitude and screen-count MLP inputs (skip connection untouched) lowered strict-fold performance to 7.27%, slightly below CPOOL’s 7.34% (1.448 / 1.379 = 105.0%).

#### Change in study emphasis

On 7 December 2026, we shifted the paper’s focus from Tether-v2 to calibrated shrinkage pooling (CPOOL). This change departed from the emphasis specified in the Tether-v2 registration. It followed inspection of the human coronary artery smooth muscle cell (HCASMC) results, the follow-up analyses of library size and alternative shrinkage methods using 15 reference screens (Supplementary Tables S4 and S5), and the Arc Institute’s 20 November 2026 Virtual Cell Challenge leaderboard. Per-perturbation expression outcomes for the unreleased final contexts D, E and F were still unavailable.

All pre-registered tests and reporting commitments remain in force. We will report Tether-v2 prominently alongside Tether-v1 and state explicitly if the pending blind comparison fails to support an advantage of Tether-v2 over MeanPool.

#### HCASMC dataset selection, prior access, and follow-up analyses

The HCASMC OSF registration (https://osf.io/ysm5p) ranked six candidate datasets, placed HCASMC first and stated that no expression values had been read for candidates ranked two through six. An earlier download log records a download of the third-ranked dataset (McFaline-Figueroa, GEO GSE225775) on 26 September 2026. HCASMC qualified, so we never used the third-ranked dataset. Downloading files does not establish that anyone inspected expression values, but removal of the directory prevents independent verification that those values remained unread.

We first accessed the HCASMC screen, generated by Parse split-pool sequencing, on 15 November 2026 at 23:01:37 UTC [7]. The pre-registered primary analysis covered $n=971$ targets. Only the pre-registered WMSE-pb comparisons of Tether-v1 against MeanPool, weighted ridge regression (Ridge) and PIE were primary confirmatory tests. Comparisons involving CPOOL, Tether-v2 and plain MSE in HCASMC were additional analyses that were not pre-registered.

In an additional sensitivity analysis that was not pre-registered, we tested whether the vascular lineage or IGVF consortium provenance shared by teloHAEC and HCASMC influenced prediction accuracy. We compared Tether-v2 with Tether-v2 (no teloHAEC), removing only the endothelial teloHAEC screen from the 15-screen pooling library. This left 14 screens for pooling while keeping Tether-v2’s 12-screen MLP unchanged. Across the same 971 targets, Tether-v2 reduced WMSE-pb by 13.9% relative to MeanPool, compared with 13.7% for Tether-v2 (no teloHAEC). We did not separately record plain MSE or effective gene counts for these comparisons.

We specified, conducted and recorded the follow-up analyses in Supplementary Tables S3–S7 after inspecting the HCASMC results.

#### THP-1 pre-registration, amendments, and independent verification

For the second blind evaluation, we used the conventional 10x Genomics 3′ screen of stimulated THP-1 macrophages from Yao et al. (GEO GSE221321/GSM6858449) [8]. The researchers differentiated THP-1 human monocytic leukemia cells into macrophages with phorbol 12-myristate 13-acetate (PMA) and stimulated them with lipopolysaccharide (LPS) for 3 h. THP-1 differs from the cell lines used in the unreleased final contexts, although we do not assume lineage independence.

**Prior exposure.** Under Open Science Framework (OSF) Foreknowledge Option 5, we disclosed that the dataset already existed and that the author had inspected metadata or published figures before registration. The guide-label overlap check on 23 September 2026 used file headers only and read zero expression counts. The author viewed published figures while identifying the source dataset. These figures did not influence the analysis plan, and the supplementary table remained unopened.

**Amendments before outcome access.** We filed the THP-1 OSF registration (https://osf.io/7nf9v) on 16 December 2026 at 09:29 UTC (initially filed under embargo and made public upon preprint release). The six-step blinded workflow comprised registration, data download, guide-assignment quality control, input-control processing, prediction locking and outcome scoring. OSF Updates 1–4 preceded any access to expression counts. The original workflow halted when guide assignments collapsed by gene contained double counts. Version v1.1 broadened the accepted integer range, and v1.2 resolved 24 ambiguous HGNC labels before Step 4.

| Stage | Data available at the time | Action |
| --- | --- | --- |
| v1.0 | No expression counts read | Halted when gene-collapsed guide assignments contained double counts |
| v1.1 | No expression counts read | Broadened the accepted integer range and specified the strict sensitivity analysis |
| v1.2 | No expression counts read | Added the rule for resolving 24 ambiguous HGNC labels |
| Step 4 | Input controls only | Constructed the baseline for the unperturbed cell type from $C_{in}$ |
| Step 5, Update 5 | Input controls available, outcomes unread | Locked all 48 prediction arms at 14:54 UTC |
| Step 6 | First outcome access at 2026-12-16T14:55:42Z | Scored the locked predictions using two independent implementations |

The pre-registered secondary sensitivity analysis under the strict v1.1 guide rule excluded cells with double counts and preserved every pre-registered outcome.

**Prediction lock and scoring.** Step 4 used only the input control cells ($C_{in}$). At 14:54 UTC on 16 December 2026, Update 5 locked all 48 prediction arms before any perturbed-cell or assessment-control ($C_{assess}$) counts had been read. The first access to outcomes occurred at 2026-12-16T14:55:42Z.

Two independently implemented, frozen scoring programs agreed bitwise across all primary statistics, effective gene counts and target-level losses. The maximum absolute difference was 0.0. Post-unblinding edits affected only the standalone script for secondary diagnostics. Both primary scoring implementations remained unchanged, preserving the confirmatory status of the THP-1 primary evaluation.

#### Implementation checks and disclosed limitations

**Handling of non-finite predictions.** The directional-accuracy function in the standalone secondary-diagnostics script omitted the check for non-finite predictions used in the reference implementation. Every THP-1 prediction within every evaluation set $G(t)$ was finite, so the omission had no effect. An independent replay of the reference function found a difference of 0.0 across all 48 arms on all eight metrics outside the differential-expression (DE) analyses. This replay was an additional check that was not pre-registered. Only agreement between the two primary scoring implementations was a pre-registered verification statistic.

**Cosine diagnostics.** To keep the archived THP-1 scoring manifest fully transparent, we note that while the secondary analysis plan specified raw cosine similarity, the exported secondary diagnostics archive also contained centered cosine similarity as an additional calculation outside the pre-registered plan; only the pre-registered raw-cosine target-discrimination metric is reported in this preprint (Supplementary Table S2), whereas centered cosine similarity is omitted.

**Scoring provenance.** The final verification record contains the SHA-256 hashes of both scoring implementations used at Step 6. The original, immutable code-freeze record retains the hashes from before the protocol amendments.

**Minor implementation defects.** We verified two additional defects. One non-primary inverse-variance pooling variant in an unreported early development pooling pilot omitted a square when calculating a variance weight; **none of the RE-IVW comparators displayed in Supplementary Tables S2 and S5 used that implementation**. The reference-screen Stouffer-$Z$ robust dispersion estimator ($sd_{jg}=1.4826 \times MAD$) imposed no lower bound on the median absolute deviation, allowing extreme standardized values when reference dispersion approached zero (this affects only reference-screen Stouffer-$Z$ dispersion, not the WMSE-pb evaluation metric, which includes a $+0.05$ MAD floor). We left the frozen Tether-v1 and Tether-v2 models unchanged. Because we also retained the frozen scoring outputs, the reported estimates already reflect any values calculated without a lower bound on the Stouffer-$Z$ dispersion estimator.

#### OSF registration record and pending third evaluation

We filed the four protocols below before accessing the corresponding outcomes, subject to the Arc notification caveat described below. All four registrations were initially filed under embargo before outcome access and made public upon preprint release. The SHA-256 prefixes identify the verified PDF and Markdown versions of each protocol.

| Registration | OSF URL | Filing date and time | SHA-256 prefix, PDF | SHA-256 prefix, Markdown |
| --- | --- | --- | --- | --- |
| Arc final contexts, Tether-v1 and competition submission | https://osf.io/fum8c | 8 November 2026, 06:37 UTC | 0b472be92294… | b53f8af53359… |
| HCASMC | https://osf.io/ysm5p | 8 November 2026, 09:26 UTC | baa68ff7eb17… | 7070b17b01c9… |
| Tether-v2 | https://osf.io/a5gsy | 15 November 2026, 11:45 UTC | eb161440826e… | 643f96628c4e… |
| THP-1, v1.0 | https://osf.io/7nf9v | 16 December 2026, 09:29 UTC | 9af44776f78b… | eaabf109ea4e… |

**Arc notification and outcome access.** The Arc Institute’s 7 November 2026 “save the date” email conveyed no score, rank or finalist status. We therefore dated first access to Arc outcomes to 20 November 2026 at 05:44:26 UTC. The recipient list remains unknown. If Arc sent the invitation exclusively to finalists, receipt would constitute outcome access before model freezing and registration. Neither the distribution list nor any outcome was available as an input to the frozen predictions.

**Pending third blind evaluation.** The third pre-registered evaluation, planned for v2 of this preprint, awaits release of the Arc Virtual Cell Challenge 2026 final contexts D, E and F. The protocols specify separate evaluation arms for Tether-v1, M.H.’s final competition submission and Tether-v2. The two subsequent Tether-v2 testing sequences depend on the initial comparison against MeanPool. A separate pre-registered sensitivity analysis also remains pending.

If Arc releases the outcomes, we will complete these analyses and report the pre-registered comparison of findings between the Arc final contexts and HCASMC. If the outcomes are never released, the two Arc evaluation protocols will remain unexecuted. The completed HCASMC and THP-1 evaluations and the published competition standing remain independent of that release. Because HCASMC primary tests F1–F3 were supported and the independent THP-1 cohort has been completed, the non-support fallback clause of the HCASMC registration does not apply, while the pre-registered agreement comparison with contexts D, E and F awaits official release.

#### Unified notation for Supplementary Tables S1–S10

Throughout the main text and supplement, $d_{rel} = 1 - \acute{L}_{model} / \acute{L}_{ref}$ denotes relative loss reduction against the stated comparator. Positive values indicate lower error. The matched-retraining tables use $r$ for the same quantity, and the shrinkage benchmark reports it as $R_{full}$ in percent.

WMSE-pb averages squared prediction errors over the eligible genes $G(c,t)$ for each context $c$ and target $t$. We derive gene weights $w_{ctg}$ by standardizing absolute measured deviations as $|y_{ctg} - med_{c,-t,g}| / (1.4826 \times MAD_{c,-t,g} + 0.05)$ using the leave-one-target-out median and MAD, applying min–max normalization, squaring the scores and rescaling them to sum to 1. The effective gene count is $n_{eff} = 1 / \sum_{g \in G(c,t)} w_{ctg}^2$. Plain MSE weights all eligible genes equally.

Writing $L(\hat{y}, y)$ for the loss of prediction $\hat{y}$ against measurement $y$, the split-half dynamic-range fraction is $DRF = 1 - L(A,B) / L(PanelMean_B, B)$, where $A$ and $B$ denote cell splits. PanelMean assigns every knockdown the same average response across all targets in that screen. Where specified, the zero-change baseline NoChange replaces PanelMean. We treated a median DRF of at least 0.20 (at least 20% error reduction over the benchmark) as a split-half reliability threshold for resolving target-specific differences (Fig. 2a). Under outcome-weighted WMSE-pb, noisy half-$B$ weights correlate with half-$B$ sampling fluctuations and empirically shifted coupled DRF upward relative to three-way decoupled DRF in every tested split, motivating three-way decoupled DRF where weights come from a third cell partition. Noise-adjusted gap closure uses distinct denominators at half depth, $NGC_{half} = (\acute{L}_{MeanPool,B} - \acute{L}_{model,B}) / (\acute{L}_{MeanPool,B} - 1/2\, \acute{L}_{w_B}(A,B))$, and at full depth, $NGC_{full} = (\acute{L}_{MeanPool,full} - \acute{L}_{model,full}) / (\acute{L}_{MeanPool,full} - 1/4\, \acute{L}_{w_{full}}(A,B))$.

CPOOL pools all four components ($s$, $r$, $\rho$, $w$) over the 12 core reference screens, and CPOOL-15 pools all four components over all 15 screens; Tether-v2 retains 12-screen MLP inputs and expands ($s$, $\rho$, $w$) to 15 screens. Brackets denote 95% confidence intervals where reported. For each blind evaluation, the protocol specified 10,000 paired bootstrap draws over targets within the same cellular context. No blind-cohort estimate pools contexts.

Metric disagreement indicates that WMSE-pb and plain MSE reductions have opposite signs. A positive WMSE-pb reduction accompanied by a negative plain

MSE reduction indicates lower error under observed-response weighting despite higher equal-weight error across all scored genes. The reverse pattern indicates lower equal-weight error despite higher response-weighted error. Neither pattern supports uniform improvement across all measured genes. Only WMSE-pb determines pre-registered outcomes.

NR denotes a value not recorded in the curated summary tables (or not exported in the corresponding evaluation run), including unrecorded plain MSE estimates and effective gene counts; dashes (—) indicate not applicable. We do not infer missing values from rounded results or other diagnostics. Supplementary Tables S1–S10 follow in sequence. Tables S8 and S9 report computational cost and the DOME checklist, respectively. Table S10 maps the published names to the identifiers used in the OSF pre-registered protocols.

---

### Supplementary Figures

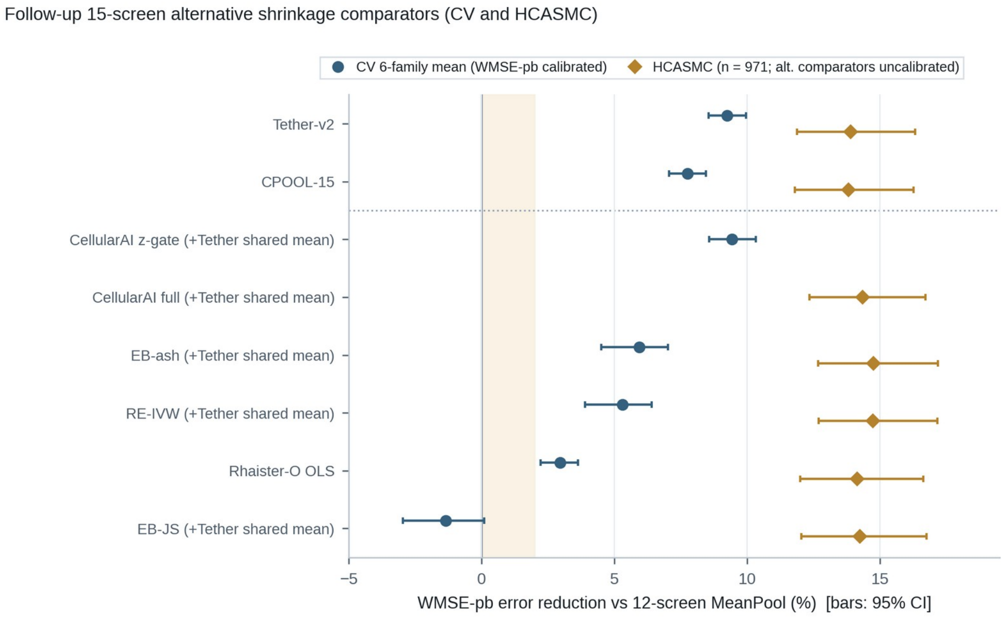


*Supplementary Figure S1*

**Supplementary Figure S1. Follow-up comparison of 15-screen shrinkage methods in cross-validation and HCASMC.** Relative WMSE-pb reductions versus 12-screen MeanPool (%, with 95% CIs) on the 15-screen library, with Tether-v2 and CPOOL-15 above the dotted divider and unranked alternative comparators below. Blue circles show six-family cross-validation (CV) means after WMSE-pb calibration; amber diamonds show HCASMC results ($n = 971$ targets), where Tether-v2 and CPOOL-15 are calibrated and the alternative comparators are evaluated uncalibrated. Shading marks the 0%–2% decision margin. Variants labeled (+Tether shared mean) include Tether’s shared cross-target mean component; CellularAI z-gate is plotted in CV and the full CellularAI model in HCASMC. Supplementary Table S5 reports all plain MSE reductions and notes comparisons where the two metrics disagree.

---

### Supplementary Tables

#### Table S1. Reference screens, blind cohorts and paired cell-state screens

CPOOL and Tether-v1 use the 12 core screens. CPOOL-15 pools all four components ($s$, $r$, $\rho$, $w$) over all 15 screens without a neural network. Tether-v2 trains a separate MLP on the 12 core screens to minimize WMSE-pb and adds 3 screens (VIPerturb K562, DLD-1 and teloHAEC) to the pool used to estimate the shared mean, response scale and shrinkage weights ($s$, $\rho$, $w$) while keeping its MLP input pooled residual on the 12 core screens.

In grouped leave-study-out (LSO) cross-validation, five evaluation studies span **six cell families** because Orion contributes both HCT116 and HEK293T. The **joint 6-family** calibration fits the amplitude jointly across all six cross-validation cell families, averaging over HCT116, HEK293T, K562, KOLF2.1J, H1 and CD4+ T cells. When evaluating the 15-screen pool, we withheld VIPerturb with Replogle because both profiled K562. Nadig’s HepG2 screen contributed to training and comparator scaling, whereas Jurkat served as a reference-only screen. We kept RPE1 sealed during model selection and then included it in the final 12-screen fit.

| Role | ID | Study and cell type | Assay | Public accession | LSO family or role |
|---|---|---|---|---|---|
| Core (1/12) | HCT116 | Xaira (2025), Orion — HCT116 colon carcinoma [9] | 10x 5′ v3 FiCS | Hugging Face Xaira-Therapeutics/X-Atlas-Orion | Orion study (family 1 of 6) |
| Core (2/12) | HEK293T | Xaira (2025), Orion — HEK293T embryonic kidney [9] | 10x 5′ v3 FiCS | Same as HCT116 | Orion study (family 2 of 6) |
| Core (3/12) | K562 | Replogle et al. (2022) — K562 leukemia (pseudobulk table; single-cell counts used for split-half DRF, $n = 653$) [10] | 10x 3′ v3 | Figshare+ 20029387.v1 | Replogle study (family 3 of 6) |

| Role | ID | Study and cell type | Assay | Public accession | LSO family or role |
| --- | --- | --- | --- | --- | --- |
| Core (4/12) | RPE1 | Replogle et al. (2022) — hTERT-RPE1 retinal epithelial cells (pseudobulk) [10] | 10x 3′ v3 | Same as K562 | Internal selection check, included in final 12-screen fit |
| Core (5/12) | HepG2 | Nadig et al. (2025) — HepG2 hepatocellular carcinoma [11] | 10x 3′ | GEO GSE264667 | Reference and scaling only |
| Core (6/12) | Jurkat | Nadig et al. (2025) — Jurkat T-cell leukemia [11] | 10x 3′ | GEO GSE264667 | Reference only |
| Core (7/12) | KOLF2.1J | Nourreddine et al. (2026) — KOLF2.1J human iPSCs [12] | CRISPRi Perturb-seq | Figshare+ 27261219.v1 | KOLF2.1J study (family 4 of 6) |
| Core (8/12) | H1 | Roohani et al. (2025), VCC 2025 — H1 hESCs (training split) [13] | ProPer-seq | Arc VCC 2025 bucket | H1 system (family 5 of 6) |
| Core (9/12) | H1R | Roohani et al. (2025), VCC 2025 — H1 hESCs (validation and test splits) [13] | ProPer-seq | Same as H1 | H1 system (with H1) |
| Core (10/12) | CD4+ resting | Zhu et al. (2026) — Primary human CD4+ T cells (resting) [2] | DESeq2 $\log_2 FC$ | GEO GSE314342 | CD4+ study (family 6 of 6) |
| Core (11/12) | CD4+ 8 h | Zhu et al. (2026) — Primary human CD4+ T cells (8 h stimulation) [2] | DESeq2 $\log_2 FC$ | Same as resting CD4+ | CD4+ study (with resting CD4+) |
| Core (12/12) | CD4+ 48 h | Zhu et al. (2026) — Primary human CD4+ T cells (48 h stimulation) [2] | DESeq2 $\log_2 FC$ | Same as resting CD4+ | CD4+ study (with resting CD4+) |
| Additional (13/15) | VIPerturb K562 | Bradu et al. (2026) — VIPerturb-seq K562 [14] | VIPerturb-seq | Zenodo 18460279 (v1) | Expanded pool, withheld with Replogle |
| Additional (14/15) | DLD-1 | Yeung et al. (2026) — DLD-1 colorectal adenocarcinoma [15] | CRISPRi Perturb-seq | GEO GSE337988 | Expanded pool (Tether-v2 and CPOOL-15) |
| Additional (15/15) | teloHAEC | IGVF / Engreitz lab (2026) — Resting teloHAEC (r1+r2) [16] | CC-Perturb-seq | IGVF IGVFDS2068OODO | Expanded pool, omitted in Tether-v2 (no teloHAEC) |
| Blind 1 | HCASMC | IGVF / Quertermous lab — Parse HCASMC-hTERT ($n = 971$) [7] | Parse split-pool | IGVF IGVFDS6248NDUW | Completed blind evaluation (HCASMC) |

| Role | ID | Study and cell type | Assay | Public accession | LSO family or role |
| --- | --- | --- | --- | --- | --- |
| Blind 2 | THP-1 | Yao et al. (2024) — THP-1 macrophages after 3 h LPS stimulation ($n = 563$) [8] | 10x 3′ | GEO GSE221321/GSM6858449 | Completed blind evaluation (THP-1) |
| Blind 3 | D/E/F | Arc VCC 2026 — 3 confidential, unreleased final contexts | Confidential | Pending Arc release | Pending Arc release |
| Paired probe | Astrocytes | Leng et al. (2022) — Human iPSC-derived astrocytes [17] | CRISPRi Perturb-seq | See citation | Passive-control probe (CV) |
| Paired probe | WTC-11 | Nguyen et al. (2026) — Human WTC-11 iPSC differentiation [18] | CRISPRi Perturb-seq | See citation | Passive-control probe and gating (CV) |

*Note:* The 15-screen reference library comprises 12 core and 3 additional screens. Replogle and Nadig share Weissman-lab CRISPRi guide-library lineage; the three correlated CD4+ T-cell states, taken from Zhu et al.’s published DESeq2 differential-expression tables rather than raw cell-level count matrices, are withheld together in cross-validation but contribute separately to reference pooling ($k_{tg}$). FiCS, Fix-Cryopreserve 10x Genomics 5′ v3 single-cell Perturb-seq platform (X-Atlas/Orion); ProPer-seq, probe-based single-cell Perturb-seq (Virtual Cell Challenge 2025 H1 screen); CC-Perturb-seq, IGVF split-pool combinatorial-indexing Perturb-seq protocol (teloHAEC screen); r1+r2, pooled replicates 1 and 2 (IGVFDS2068OODO and IGVFDS6017INUS).

#### Table S2. Independent blind THP-1 evaluation ($n = 563$ targets)

The **confirmatory** analysis covered 563 targets with a median gene-set size of 9,845 and a median effective gene count of 2,799.1 (https://osf.io/7nf9v). Three separately pre-registered primary test families evaluated CPOOL, Tether-v1 and Tether-v2 on the same 563 targets and shared assessment controls (statistically dependent despite separate specification). During cross-validation, we fixed the practical margin at 2% for the initial MeanPool comparisons (root tests) and for Tether-v2 versus Ridge. The margin was 0% for the NoChange and PanelMean companion tests and for Tether-v2 versus Tether-v1. NoChange predicts zero fold change. PanelMean assigns the same average response to every target. Bonferroni lower bounds ($\alpha/3$, lower bound of the two-sided 98.33% bootstrap CI, across the three root MeanPool tests) are reported as a multiplicity sensitivity check while within-family companion and head-to-head gates use nominal 95%

CIs. All plain-MSE comparisons were **pre-registered secondary** analyses and did not determine pre-registered outcomes.

##### *Pre-registered THP-1 decision table*

| Decision row | Condition evaluated separately for each family on WMSE-pb | Interpretation |
| --- | --- | --- |
| **Row 1** | MeanPool root test Supported (lower bound $>2\%$) and both declared NoChange and PanelMean companion tests Supported (lower bound $>0\%$) | Advantage over MeanPool and NoChange, including a target-specific gain over PanelMean |
| **Row 2** | MeanPool root test Supported (lower bound $>2\%$), NoChange Supported and PanelMean Inconclusive | Advantage over MeanPool and NoChange, with target-specific gain over PanelMean unresolved |

##### *CPOOL family*

| Test or companion | WMSE-pb % [95% CI], pre-registered primary | Bonferroni lower % | Plain MSE % [95% CI], pre-registered secondary | Pre-registered outcome |
| --- | --- | ---: | --- | --- |
| CPOOL vs MeanPool (root) | 3.47 [2.75, 4.41] | 2.64 | 12.08 [9.61, 15.19] | Supported |
| CPOOL vs NoChange | 2.12 [1.69, 2.65] | — | −2.23 [−2.54, −1.92] | Supported · Metric disagreement |
| CPOOL vs PanelMean | 0.16 [−0.26, 0.70] | — | −2.30 [−2.56, −2.04] | Inconclusive · Metric disagreement |

**Decision table Row 2.** CPOOL improved on MeanPool and NoChange on WMSE-pb, but the evidence for a target-specific benefit over PanelMean remained inconclusive, and secondary plain MSE opposed WMSE-pb on both companion tests. This was CPOOL’s sole blind confirmatory test.

##### *Tether-v2 family*

| Test or companion | WMSE-pb % [95% CI], pre-registered primary | Bonferroni lower % | Plain MSE % [95% CI], pre-registered secondary | Pre-registered outcome |
| --- | --- | ---: | --- | --- |
| Tether-v2 vs MeanPool (root) | 4.27 [3.56, 5.20] | 3.45 | 12.71 [10.26, 15.79] | Supported |
| Tether-v2 vs NoChange | 2.93 [2.47, 3.52] | — | −1.49 [−1.80, −1.19] | Supported · Metric disagreement |
| Tether-v2 vs PanelMean | 0.99 [0.53, 1.58] | — | −1.56 [−1.82, −1.31] | Supported · Metric disagreement |
| Tether-v2 vs Ridge | −3.81 [−4.55, −3.03] | — | 18.88 [17.60, 20.19] | Refuted · Metric disagreement |

| Test or companion | WMSE-pb % [95% CI], pre-registered primary | Bonferroni lower % | Plain MSE % [95% CI], pre-registered secondary | Pre-registered outcome |
| --- | --- | ---: | --- | --- |
| Tether-v2 vs Tether-v1 | 0.98 [0.90, 1.07] | — | 1.52 [1.42, 1.62] | Supported |

**Decision table Row 1.** Tether-v2 improved on MeanPool and NoChange and showed a target-specific benefit over PanelMean on WMSE-pb, although secondary plain MSE opposed WMSE-pb on both companion tests. The test against Ridge was refuted on WMSE-pb with a sign reversal on plain MSE. At the 0% margin, the comparison with Tether-v1 supported reliably lower error for Tether-v2 in this context. The 0.98% gain remained below the 2% margin used against MeanPool.

##### *Tether-v1 family*

| Test or companion | WMSE-pb % [95% CI], pre-registered primary | Bonferroni lower % | Plain MSE % [95% CI], pre-registered secondary | Pre-registered outcome |
| --- | --- | ---: | --- | --- |
| Tether-v1 vs MeanPool (root) | 3.33 [2.60, 4.27] | 2.49 | 11.36 [8.87, 14.50] | Supported |
| Tether-v1 vs NoChange | 1.97 [1.51, 2.54] | — | −3.06 [−3.40, −2.72] | Supported · Metric disagreement |
| Tether-v1 vs PanelMean | 0.01 [−0.44, 0.59] | — | −3.13 [−3.41, −2.85] | Inconclusive · Metric disagreement |

**Decision table Row 2.** Tether-v1 improved on MeanPool and NoChange on WMSE-pb, but the comparison with PanelMean left the target-specific benefit unresolved, and secondary plain MSE opposed WMSE-pb on both companion tests.

##### *Pre-registered secondary diagnostic checks (THP-1)*

All diagnostic estimates below come from **pre-registered secondary** analyses. The original WMSE-pb decisions retain their pre-registered primary confirmatory status.

**Split-half dynamic-range fraction.** The dynamic-range fraction (DRF) measures the share of reference loss removed by a technical duplicate across all 563 targets (including six below the standard 40-cell threshold; results were similar on the 557 targets with $\geq 40$ perturbed cells). Every median was negative. The estimated sampling noise floor for plain MSE at low cell counts was 0.1387. Decoupling WMSE-pb weights in a three-way cell split lowered median WMSE-pb DRF against PanelMean further to −0.683 (versus −0.351 coupled on the same 3-way split; −0.195 decoupled versus NoChange), consistent with weight–target coupling shifting coupled WMSE-pb DRF upward in this cohort.

| Reference and summary | WMSE-pb DRF | Plain MSE DRF |
| --- | ---: | ---: |
| Assessment-half perturbation mean ($PanelMean_B$), median | −0.376 | −1.012 |
| NoChange, median | −0.335 | −0.862 |
| $PanelMean_B$, ratio of means | −0.812 | NR |
| Three-way decoupled $PanelMean$, median | −0.683 | NR |

**Symmetric-weight WMSE-pb and cross-half debiased MSE.** Two pre-registered secondary sensitivity diagnostics examined robustness to false-positive weighting and low-depth sampling noise. Symmetric WMSE-pb constructs method-specific gene weights separately for each predictor (and for the MeanPool denominator) from the larger of the observed and predicted deviations, penalizing over-predicted fold changes. Cross-half debiased MSE pairs prediction errors across disjoint 50/50 splits of both perturbed and assessment control cells to attenuate sampling noise under centered, independent split-half errors (subject to finite-depth pseudobulk log-ratio bias; note that PanelMean is built from assessment-cohort outcomes and is therefore not independent of target-cohort errors); it serves as a noise-floor diagnostic and does not override raw plain MSE.

| Method | Symmetric WMSE-pb vs MeanPool % [95% CI] | Cross-half debiased MSE vs MeanPool % [95% CI] | Cross-half debiased MSE vs NoChange % [95% CI] |
| --- | --- | --- | --- |
| CPOOL | 2.15 [−0.85, 5.87] | 44.75 [38.53, 51.52] | −1.23 [−3.30, 0.69] |
| CPOOL-15 | 3.38 [0.49, 7.02] | 46.17 [40.07, 52.80] | 1.37 [−0.45, 3.04] |
| Tether-v1 | 1.53 [−1.55, 5.29] | 42.36 [35.92, 49.42] | −5.61 [−8.13, −3.32] |
| Tether-v2 | 2.47 [−0.50, 6.19] | 49.11 [43.25, 55.44] | 6.77 [5.07, 8.31] |
| Ridge | 9.68 [7.40, 12.47] | 3.86 [−4.67, 13.59] | −76.13 [−92.56, −61.66] |

| Method | Symmetric WMSE-pb vs MeanPool % [95% CI] | Cross-half debiased MSE vs MeanPool % [95% CI] | Cross-half debiased MSE vs NoChange % [95% CI] |
| --- | --- | --- | --- |
| PanelMean | 3.46 [0.53, 7.13] | 51.43 [45.59, 57.54] | 11.02 [9.67, 12.46] |

**Noise-adjusted gap closure.** This estimator measures the fraction of the gap between MeanPool error and estimated technical noise closed by a method, using distinct denominators at half depth ($NGC_{half}$, evaluated on half $B$ with half-$B$ weights $w_B$) and full depth ($NGC_{full}$, evaluated on full-depth MeanPool loss with full-depth weights $w_{full}$ assuming inverse-cell-count variance scaling). The full-depth approximation yielded positive denominators across all 10,000 draws and gap-closure estimates of 4.80% for Tether-v1 and 6.16% for Tether-v2. By contrast, under half-$B$ weights $1/2 \acute{L}_{w_B}(A, B)$ exceeded $\acute{L}_{MeanPool,B}$ in 9,997 of 10,000 bootstrap draws for Tether-v2, leaving half-depth noise-adjusted gap closure **not estimable**.

**Hallmark shortlists.** The split-half ceiling gain of 0.0654 fell below the pre-registered 0.20 decidability threshold. The binary MSigDB Hallmark shortlist test [4] was **undecidable**.

**Cross-study empirical target-pooled prediction-interval coverage (nominal 90%).** Empirical coverage of exact finite-sample target-pooled quantiles ($n_{cal} = 5,113$ targets across five held-out studies) fell well below the 90% nominal target (and below 83.3%, Dunn et al.’s $5/6$ finite-rank reference for nontrivial sets under a separate five-study group-level construction) for every combination of method and score [3].

| Method | WMSE-pb coverage % | Plain MSE coverage % |
| --- | ---: | ---: |
| Tether-v1 | 74.6 | 28.8 |
| Tether-v2 | 74.1 | 32.5 |

**Metric and depth sensitivity.** Tether-v2’s advantage over Ridge on plain MSE did not extend to WMSE-pb’s emphasis on genes with large observed deviations. Neither method improved uniformly. Restricting the analysis to the 208 targets with $\geq 100$ single-target cells reversed the sign of the WMSE-pb contrast, but its confidence interval included zero. This subset analysis does not change the full-sample refutation.

| Tether-v2 vs Ridge | WMSE-pb % [95% CI] | Plain MSE % [95% CI] | Interpretation |
| --- | --- | --- | --- |
| Full sample ($n = 563$) | −3.81 [−4.55, −3.03] (pre-registered primary) | 18.88 [17.60, 20.19] (pre-registered secondary) | Metric disagreement |
| Higher depth ($n = 208$, $\geq 100$ cells) | 1.06 [−0.28, 2.50] | 23.40 | Pre-registered secondary, subset effective gene count NR |

**Decision-table outcomes and extension contrasts.** CPOOL and Tether-v1 met Row 2, while Tether-v2 met Row 1. The comparisons below separate the contributions of reference coverage, calibration and neural correction; note that CPOOL-15 pools all four components ($s$, $r$, $\rho$, $w$) across 15 screens whereas Tether-v2 retains 12-screen MLP inputs and expands ($s$, $\rho$, $w$) to 15 screens. To assess sensitivity to the unperturbed cell type’s controls, we compared Tether-v2 with its control-blind variant, which omitted these profiles. The root mean square (RMS) prediction difference between them divided by MeanPool’s RMS magnitude across all 5,535,292 scored target–gene entries was 0.029, limiting our ability to distinguish the two sets of predictions. Here, MeanPool-15 denotes the equal-weight average across all 15 reference screens.

| Pre-registered secondary contrast | WMSE-pb % [95% CI] | Plain MSE % [95% CI] |
| --- | --- | --- |
| CPOOL-15 vs MeanPool | 3.73 [3.02, 4.66] | 12.37 [9.91, 15.47] |
| MeanPool-15 vs MeanPool | 1.84 [1.35, 2.55] | 6.15 [4.46, 8.50] |
| CPOOL-15 vs MeanPool-15 | 1.92 [1.58, 2.29] | 6.63 [5.59, 7.81] |
| Tether-v2 vs MeanPool-15 (from mean losses; CI NR) | 2.48 | 6.99 |
| Tether-v2 vs Tether-v2 (12-screen pool) | 0.12 [0.07, 0.19] | −0.03 [−0.07, 0.02] |
| Tether-v2 vs CPOOL-15 | 0.56 [0.47, 0.64] | 0.39 [0.32, 0.45] |
| Tether-v2 vs CPOOL-15 (amplitude fixed to Tether-v2) | 0.35 [0.18, 0.50] | −0.85 [−0.96, −0.76] |
| Tether-v1 vs CPOOL | −0.15 [−0.19, −0.11] | −0.82 [−0.86, −0.77] |
| Tether-v2 vs Tether-v2 (control-blind) | 0.008 | NR |

**Differential-expression direction, ranking and target discrimination.** We averaged sign accuracy across $n=181$ targets with at least one differentially expressed (DE) gene inside the scored-gene filter $G(t)$ (which excludes the knocked-down gene, requires reference coverage and requires control CPM $\geq 5$) at adjusted $p<0.05$ (counting exact zero predictions as incorrect). Every shrinkage method and Ridge fell below a 50% random-sign reference. We evaluated differential-expression area under the precision–recall curve (DE-AUPRC, via step-function average precision) across all genes tested by cell-eval2 excluding the knocked-down gene, averaging over $n=184$ eligible targets with $\geq 1$ DE gene (excluding zero-positive targets). Because cell-eval2 tests a broader gene universe than $G(t)$, three of these 184 targets had DE genes only outside $G(t)$ and were excluded from the sign check. Ranking genes by response magnitude does not assess sign. Target discrimination reports the mean normalized target rank under raw cosine similarity across all $n=563$ THP-1 targets (1.0 ranks the true target first; 0.5 reflects chance).

| Method | DE sign accuracy % ($n=181$) | DE-AUPRC ($n=184$) | DE-AUPRC vs MeanPool [95% CI] | Target discrimination, raw cosine rank ($n=563$) |
| --- | ---: | ---: | --- | ---: |
| MeanPool | 52.4 | 0.0290 | — | 0.540 |
| CPOOL | 39.5 | 0.0346 | 0.0056 [0.0015, 0.0106] | 0.534 |
| CPOOL-15 | 40.0 | 0.0410 | 0.0120 [0.0031, 0.0247] | 0.539 |
| Tether-v1 | 40.7 | 0.0348 | 0.0058 [0.0014, 0.0108] | 0.535 |
| Tether-v2 | 34.8 | 0.0358 | 0.0069 [0.0020, 0.0126] | 0.532 |
| Ridge | 24.7 | 0.0313 | 0.0023 [−0.0009, 0.0058] | 0.514 |
| PanelMean | 25.3 | 0.0052 | −0.0238 [−0.0451, −0.0074] | 0.500 |
| NoChange | 0.0 | 0.0034 | −0.0256 [−0.0468, −0.0093] | 0.500 |

##### *Retrospective amplitude scaling and alternative shrinkage methods*

We evaluated two pre-registered secondary retrospective scaling diagnostics using measured THP-1 outcomes (unavailable for prospective calibration; neither determined pre-registered outcomes): **Form 1** fits a global full-prediction multiplier $m^* = arg\,min_m \acute{L}(m\,\hat{y}, y)$, whereas **Form 2** fits the absolute residual amplitude $a^* = arg\,min_a \acute{L}(s(t) + a\,\rho\,shrink(r, w), y)$ while holding the shared cross-target mean’s coefficient fixed at $b = 1$. Comparing Form 2 $a^*$ with each method’s frozen amplitude $a$ shows that all four models over-predicted residual scale in THP-1 (0.45× to 0.76× of frozen $a$ on WMSE-pb), whereas Form 1 full-prediction multipliers stayed near 0.95 to 1.29. Under fixed weights, quadratic loss obeys $L(a) - L(0) = \| u \|_w^2 a(a - 2a^*)$; hence any frozen $a > 2a^*$ implies on point estimates (without formal significance claims) that omitting the residual ($\hat{y} = s(t)$ alone) lowers loss, which holds for both 12-screen models on WMSE-pb (Tether-v1, $0.9903 > 0.886$; CPOOL, $1.2377 > 1.200$) and all four models on plain MSE ($2a^* \le 0.325$), whereas 15-screen CPOOL-15 ($1.7448 < 2.022$) and Tether-v2 ($1.3278 < 2.026$) retain a positive WMSE-pb contribution from their shrunk residuals. Under plain MSE, both forms collapsed toward zero (0.22–0.33 full-prediction; 0.06×–0.12× residual).

| Method (frozen $a$) | Form 1 WMSE-pb $m^*$ [95% CI] | Form 1 plain MSE $m^*$ [95% CI] | Form 2 WMSE-pb $a^*$ [95% CI] ($a^*/a$) | Form 2 plain MSE $a^*$ [95% CI] ($a^*/a$) |
| --- | --- | --- | --- | --- |
| Tether-v1 (0.9903) | 0.949 [0.803, 1.118] | 0.220 [0.196, 0.246] | 0.443 [0.311, 0.580] (0.45×) | 0.059 [0.044, 0.076] (0.06×) |
| CPOOL (1.2377) | 1.066 [0.884, 1.276] | 0.252 [0.224, 0.282] | 0.600 [0.418, 0.792] (0.48×) | 0.075 [0.053, 0.099] (0.06×) |
| CPOOL-15 (1.7448) | 1.171 [1.003, 1.365] | 0.282 [0.254, 0.311] | 1.011 [0.728, 1.316] (0.58×) | 0.152 [0.117, 0.190] (0.09×) |
| Tether-v2 (1.3278) | 1.285 [1.068, 1.516] | 0.330 [0.300, 0.361] | 1.013 [0.829, 1.265] (0.76×) | 0.163 [0.135, 0.193] (0.12×) |

The table below reports **pre-registered secondary** comparisons against MeanPool without ranking the methods. We evaluated the full CellularAI model, z-score-gated CellularAI (CellularAI z-gate), empirical Bayes adaptive shrinkage (EB-ash), empirical Bayes James–Stein shrinkage (EB-JS), random-effects inverse-variance weighting (RE-IVW) and Rhaister-O ordinary least squares (OLS) [19–21]. To separate the contribution of Tether’s shared cross-target mean and residual shrinkage, we also report the full CellularAI model, EB-ash and EB-JS without the shared mean alongside RE-IVW without residual shrinkage (combining screens by random-effects inverse-variance weighting without additional residual shrinkage). Uncalibrated rows apply no extra amplitude rescaling, whereas WMSE-pb calibrated rows apply an amplitude factor fitted to WMSE-pb.

Concordant indicates that both metrics have the same sign, and metric disagreement indicates opposite signs.

*Note:* (+shared) indicates that the method includes Tether’s shared cross-target mean component.

| Method | Scale | WMSE-pb % [95% CI] | Plain MSE % [95% CI] | Signs |
|---|---|---|---|---|
| CellularAI z-gate (+shared) | Uncalibrated | 3.81 [3.01, 4.79] | 14.53 [12.12, 17.57] | Concordant |
| CellularAI z-gate (+shared) | WMSE-pb calibrated | 6.22 [5.50, 7.15] | 7.43 [4.95, 10.64] | Concordant |
| EB-JS (+shared) | Uncalibrated | 3.61 [2.73, 4.65] | 14.65 [12.23, 17.68] | Concordant |
| EB-JS (+shared) | WMSE-pb calibrated | 6.19 [5.37, 7.18] | 10.96 [8.45, 14.13] | Concordant |
| EB-ash (+shared) | Uncalibrated | 3.74 [2.93, 4.73] | 14.49 [12.07, 17.52] | Concordant |
| EB-ash (+shared) | WMSE-pb calibrated | 5.45 [4.70, 6.40] | 12.22 [9.79, 15.33] | Concordant |
| RE-IVW (+shared) | Uncalibrated | 3.61 [2.84, 4.60] | 14.15 [11.72, 17.19] | Concordant |
| RE-IVW (+shared) | WMSE-pb calibrated | 4.81 [4.09, 5.74] | 11.00 [8.55, 14.12] | Concordant |
| CellularAI full (+shared) | Uncalibrated | 3.51 [2.73, 4.49] | 13.90 [11.48, 16.97] | Concordant |
| CellularAI full (+shared) | WMSE-pb calibrated | 4.32 [3.58, 5.26] | 5.54 [2.98, 8.84] | Concordant |
| CellularAI full without shared mean | Uncalibrated | 1.38 [0.55, 2.41] | 13.11 [10.65, 16.21] | Concordant |
| CellularAI full without shared mean | WMSE-pb calibrated | −0.30 [−1.08, 0.68] | 7.13 [4.53, 10.38] | Metric disagreement |
| EB-ash without shared mean | Uncalibrated | 1.63 [0.77, 2.67] | 13.78 [11.33, 16.85] | Concordant |
| EB-ash without shared mean | WMSE-pb calibrated | 1.34 [0.53, 2.36] | 12.69 [10.24, 15.79] | Concordant |
| EB-JS without shared mean | Uncalibrated | 1.50 [0.57, 2.57] | 13.95 [11.50, 17.02] | Concordant |
| EB-JS without shared mean | WMSE-pb calibrated | 1.38 [0.46, 2.45] | 12.98 [10.51, 16.07] | Concordant |
| RE-IVW without residual shrinkage (+shared) | Uncalibrated | 3.07 [2.32, 4.03] | 12.45 [10.00, 15.53] | Concordant |
| RE-IVW without residual shrinkage (+shared) | WMSE-pb calibrated | 2.91 [2.21, 3.84] | 7.82 [5.30, 11.02] | Concordant |
| Rhaister-O OLS | Uncalibrated | 3.56 [2.71, 4.59] | 14.66 [12.23, 17.69] | Concordant |
| Rhaister-O OLS | WMSE-pb calibrated | 8.62 [7.92, 9.42] | −1.42 [−3.46, 1.25] | Metric disagreement |

For WMSE-pb-calibrated Rhaister-O OLS, the positive weighted contrast reflects lower error under observed-response weighting despite higher equal-weight error. The reversal on plain MSE precludes a claim of uniform improvement.

The paired pre-registered secondary CellularAI comparisons below assess the contribution of the singular-value decomposition (SVD) control ridge and unperturbed THP-1 controls under WMSE-pb calibration, both paired with Tether’s shared cross-target mean.

| Paired CellularAI contrast, WMSE-pb calibrated (+shared) | WMSE-pb % [95% CI] | Plain MSE % [95% CI] |
|---|---|---|
| Full vs no-SVD | −0.14 [−0.20, −0.09] | −0.48 [−0.68, −0.31] |
| Full vs control-blind | −0.11 [−0.20, −0.03] | −0.90 [−1.19, −0.62] |

##### *Additional pre-registered sensitivities*

All procedural robustness checks below preserved every primary pre-registered outcome. Restricting to targets with effective gene count $n_{eff} \geq 30$ retained all 563 of 563 targets (0 removed). Additionally excluding own-gene HGNC aliases inside $G(t)$ across all 563 targets (which updated the excluded own-gene mask for five targets), or pooling input and assessment control cells ($C_{in} + C_{assess}$) when computing observed fold changes, shifted WMSE-pb estimates by at most 0.03 percentage points on MeanPool comparisons.

| Pre-registered secondary analysis | WMSE-pb % [95% CI] | Plain MSE % [95% CI] |
|---|---|---|
| Strict guide rule, Tether-v2 vs MeanPool | 4.27 | NR |
| Innate immune/LPS stratum, Tether-v2 vs MeanPool | 5.21 | NR |
| Simulated 20-target CPOOL pilot, two-scalar ($a, b$, 200 draws), median gain vs Tether-v1 (pp of MeanPool loss; 2.5th–97.5th pct across draws) | 2.27 [1.74, 2.40] | 1.66 |
| Simulated 20-target CPOOL pilot, two-scalar ($a, b$, 200 draws), median gain vs CPOOL (pp of MeanPool loss) | 2.12 | NR |
| Simulated 20-target CPOOL pilot, residual-only ($a$, $b = 1$, 200 draws), median gain vs Tether-v1 (pp of MeanPool loss; 2.5th–97.5th pct across draws) | 0.45 [−0.18, 0.57] | 3.10 |
| HGNC alias-excluded mask (all 563 targets; 5 masks updated), CPOOL vs MeanPool | 3.47 [2.75, 4.41] | 12.08 [9.61, 15.19] |
| HGNC alias-excluded mask (all 563 targets; 5 masks updated), Tether-v1 vs MeanPool | 3.33 [2.60, 4.27] | 11.36 [8.87, 14.50] |
| HGNC alias-excluded mask (all 563 targets; 5 masks updated), Tether-v2 vs MeanPool | 4.27 [3.56, 5.20] | 12.71 [10.26, 15.79] |
| Pooled controls ($C_{in} + C_{assess}$), CPOOL vs MeanPool | 3.48 [2.76, 4.42] | 12.18 [9.70, 15.31] |

| Pre-registered secondary analysis | WMSE-pb % [95% CI] | Plain MSE % [95% CI] |
| --- | --- | --- |
| Pooled controls ($C_{in}+C_{assess}$), Tether-v1 vs MeanPool | 3.34 [2.61, 4.28] | 11.47 [8.97, 14.61] |
| Pooled controls ($C_{in}+C_{assess}$), Tether-v2 vs MeanPool | 4.30 [3.59, 5.22] | 12.86 [10.41, 15.95] |
| Pooled controls ($C_{in}+C_{assess}$), Tether-v2 vs Ridge | −4.20 [−4.94, −3.42] | 18.30 [17.00, 19.62] |
| Pooled controls ($C_{in}+C_{assess}$), Tether-v2 vs Tether-v1 | 0.99 [0.91, 1.08] | 1.57 [1.47, 1.67] |

The simulated pilots drew 20 measured THP-1 targets across 200 draws (recomputing WMSE-pb weights strictly from those 20 pilot targets, verified invariant to corrupting the remaining 543 targets) to minimize pilot WMSE-pb over shrinkage option, closed-form residual amplitude $a$ (clipped into the feasible interval) and shared-mean scale $b \in \{0.80, 0.82, \ldots, 2.20\}$ subject to the plain-MSE safety constraint $(L_{ref,plain} - L_{plain})/L_{MeanPool,plain} \geq -0.005$ relative to frozen Tether-v1 (falling back to frozen Tether-v1 if infeasible; median fitted $a=0.323$, $b=2.200$ hitting the upper grid bound), or $a$ alone with $b=1$ (median $a=0.350$), and scored the remaining 543 targets in percentage points of MeanPool loss (intervals show empirical 2.5th–97.5th percentiles across the 200 pilot draws). The innate immune subset size and its effective gene count are NR.

#### Table S3. Follow-up debiasing, plain-MSE calibration, pathway-clustered resampling and weighting-exponent sensitivity

**Additional follow-up (specified after inspecting HCASMC outcomes).**

Throughout Tables S3–S7, CV denotes the cross-validation folds inspected during development, and HCASMC denotes the Parse HCASMC cohort restricted to targets profiled in at least one reference screen. HCASMC coverage was 971 targets, the pre-registered primary cohort count. Effective gene counts for HCASMC and CV and any unlisted subset sizes are NR. None of these analyses was pre-registered, including the analyses of the cross-validation folds.

Cross-half debiasing adjusts pseudobulk MSE for sampling noise at low cell counts. It differs from the expression-error jackknife in cell-eval2 [22]. Plain-MSE calibration refits the response scale with equal weight across genes.

| Data | Contrast | WMSE-pb % | Plain MSE % | Cross-half debiased MSE % [95% CI] |
| --- | --- | ---: | ---: | --- |
| HCASMC | Tether-v2 vs MeanPool | NR | NR | 75.18 [71.30, 78.91] |

| Data | Contrast | WMSE-pb % | Plain MSE % | Cross-half debiased MSE % [95% CI] |
|---|---|---:|---:|---|
| HCASMC | CPOOL-15 vs MeanPool | NR | NR | 73.70 |
| HCASMC | Tether-v2, plain-MSE calibration vs MeanPool | NR | 41.73 | NR |
| HCASMC | CPOOL-15, plain-MSE calibration vs MeanPool | NR | 41.77 | NR |
| CV | Tether-v2, plain-MSE calibration vs MeanPool | NR | 30.56 | NR |
| CV | CPOOL-15, plain-MSE calibration vs MeanPool | NR | 30.61 | NR |
| HCASMC | Tether-v2, plain-MSE calibration vs NoChange | NR | −1.80 | 1.52 |

For Tether-v2 versus MeanPool, the width ratio divides the width of the Hallmark pathway-clustered confidence interval by that of the interval obtained by resampling targets independently. Three-way (decoupled) DRF uses a separate partition of cells to estimate weights independently of the technical duplicates.

| Analysis | Data | WMSE-pb | Plain MSE | Width ratio |
|---|---|---|---|---:|
| Clustered 95% CI (%) | CV | [8.49, 9.99] | NR | 1.088 |
| Clustered 95% CI (%) | HCASMC | [11.84, 16.28] | NR | 1.002 |
| Decoupled DRF vs PanelMean (matched coupled 3-way DRF in parentheses) | H1 | 0.956 | NR | — |
| Decoupled DRF vs PanelMean (matched coupled 3-way DRF in parentheses) | HCT116 ($n = 252$, $\geq 60$ cells) | −0.839 (−0.227) | NR | — |
| Decoupled DRF vs PanelMean (matched coupled 3-way DRF in parentheses) | HEK293T ($n = 266$, $\geq 60$ cells) | −0.852 (−0.212) | NR | — |

In HCASMC, Tether-v2’s pseudobulk normalized absolute-error analogue across the top 50 responding genes per target was 0.957 (lower is better; 0 indicates exact prediction and 1.0 corresponds to the NoChange baseline). Across the $n=566$ HCASMC targets with at least one cell-eval2 DE gene ($p_{adj}<0.05$, excluding the knocked-down gene, with nonzero observed $\log_2 FC$; exact zero predictions counted as incorrect), mean DE sign accuracy was 58.3% for Tether-v2 (median 58.4%), 60.3% for CPOOL-15, 60.3% for CPOOL, 60.7% for Tether-v1, 48.1% for Ridge, 49.5% for PanelMean, 63.8% for PIE and 64.1% for MeanPool (0.0% for NoChange; 50% is a random-sign reference).

**Weighting-exponent sensitivity ($\gamma$ path).** To examine how Tether-v2’s relative reductions interpolate between unweighted plain MSE ($\gamma=0$) and response-weighted WMSE-pb ($\gamma=1$), we evaluated five discrete exponents $\gamma \in \{0.0, 0.25, 0.50, 0.75, 1.0\}$ using normalized power weights proportional to $w_{ctg}^{\gamma}$ for $\gamma>0$ and explicitly uniform weights ($1/|G(c,t)|$) at $\gamma=0$, where $w_{ctg}$ are the WMSE-pb gene weights (so $\gamma=0$ gives uniform plain MSE and $\gamma=1$ recovers exact WMSE-pb) in HCASMC and six-family cross-validation. Gains over MeanPool remained positive across every sampled exponent, whereas the contrast against NoChange crossed from negative to positive as weight shifted toward genes with large observed deviations (between $\gamma=0.50$ and $\gamma=0.75$ in HCASMC, and between $\gamma=0.25$ and $\gamma=0.50$ in cross-validation).

| Data | Weighting exponent $\gamma$ | Tether-v2 vs MeanPool % [95% CI] | Tether-v2 vs NoChange % [95% CI] |
| --- | ---: | --- | --- |
| HCASMC | 0.00 (plain MSE) | 36.89 [33.01, 41.38] | −10.25 [−10.94, −9.51] |
| HCASMC | 0.25 | 27.87 [24.55, 31.80] | −4.81 [−5.32, −4.27] |
| HCASMC | 0.50 | 21.78 [18.98, 25.16] | −1.66 [−2.11, −1.19] |
| HCASMC | 0.75 | 17.34 [14.98, 20.21] | 0.60 [0.11, 1.13] |
| HCASMC | 1.00 (WMSE-pb) | 13.89 [11.88, 16.32] | 2.47 [1.71, 3.36] |
| CV | 0.00 (plain MSE) | 27.32 [25.97, 28.62] | −5.80 [−6.45, −5.30] |
| CV | 0.25 | 19.42 [18.33, 20.53] | −0.75 [−1.13, −0.43] |
| CV | 0.50 | 14.18 [13.39, 14.98] | 3.55 [3.04, 4.05] |
| CV | 0.75 | 11.03 [10.39, 11.69] | 8.14 [7.30, 8.99] |
| CV | 1.00 (WMSE-pb) | 9.24 [8.55, 9.94] | 12.51 [11.25, 13.74] |

*Note:* Width ratio and DRF are dimensionless; NR denotes values not recorded in the curated summary output; dashes (—) indicate not applicable.

#### Table S4. Follow-up HCASMC library expansion and amplitude-calibration sensitivity

**Additional follow-up (specified after inspecting HCASMC outcomes).**

We introduced CPOOL-15, the 15-screen version of CPOOL (pooling all four components $s$, $r$, $\rho$, $w$ across 15 screens), after accessing HCASMC outcomes. The selected joint 6-family fit (Table S1) used a cross-validation amplitude of 1.7448. In the sensitivity analysis with amplitude fixed to Tether-v2’s, we replaced CPOOL-15’s jointly calibrated amplitude with Tether-v2’s value (1.3278). This choice shifted the Tether-v2 versus CPOOL-15 contrast by about one percentage point and reversed its sign. For context against noisy unscaled MeanPool in HCASMC ($n=971$), we also tabulate follow-up PanelMean, NoChange and shared-mean-only baselines (predicting the 12-screen shared cross-target mean $\hat{y}=s(t)$ alone with $a=0$ in Tether-v1), the matched 12-screen Tether-v1 versus CPOOL contrast and the underlying loss components for Tether-v2’s noise-adjusted gap closures ($n=970$ targets with $\geq 40$ perturbed cells).

| HCASMC contrast | WMSE-pb % [95% CI] | Plain MSE % [95% CI] |
| --- | --- | --- |
| Shared mean alone ($a=0$, 12-screen) vs MeanPool (CI NR) | 13.46 | 41.54 |
| PanelMean vs MeanPool | 13.30 [11.07, 15.84] | 41.47 [37.82, 45.69] |
| NoChange vs MeanPool | 11.71 [9.47, 14.29] | 42.76 [39.18, 46.88] |
| CPOOL-15, joint 6-family vs MeanPool | 13.82 [11.78, 16.26] | 36.40 [32.47, 40.92] |
| Tether-v2 vs MeanPool | 13.89 [11.88, 16.32] | 36.89 [33.01, 41.38] |
| Tether-v2 vs PanelMean (from mean losses; CI NR) | 0.68 | −7.83 |
| Tether-v1 vs CPOOL (12-screen) | −0.41 [−0.47, −0.34] | NR |
| Tether-v2 vs CPOOL-15, joint 6-family | 0.09 [−0.41, 0.45] | NR |
| Tether-v2 vs CPOOL-15, amplitude fixed to Tether-v2 | −0.88 [−1.22, −0.60] | NR |
| Tether-v2 vs CPOOL | 0.88 [0.56, 1.13] | NR |
| CPOOL-15, joint 6-family vs CPOOL | 0.79 [0.52, 1.12] | NR |

| HCASMC noise-adjusted gap closure ($n = 970, \geq 40$ cells; Tether-v2) | NGC % [95% CI] | MeanPool loss | Tether-v2 loss | Noise floor |
| --- | ---: | ---: | ---: | ---: |
| Same-depth half-B split adjustment ($NGC_{half}$; $0.5 \times L_{w_B}$) | 17.6 [15.7, 20.0] | 0.3180 | 0.2927 | 0.1739 |
| Full-depth inverse-variance approximation ($NGC_{full}$; $0.25 \times L_{w_{full}}$) | 19.1 [16.6, 22.0] | 0.1733 | 0.1485 | 0.0436 |
| Full-depth losses minus half split-half variance ($0.5 \times L_{w_{full}}$) | 28.7 [25.2, 32.7] | 0.1733 | 0.1485 | 0.0872 |

Where plain-MSE paired contrasts were not exported in the original summary, cells are marked NR. Table S7 reports full-sample scores on both metrics with a common MeanPool denominator. Those scores cannot substitute for the paired relative reductions reported here.

#### Table S5. Follow-up comparison of shrinkage and regression methods using 15 reference screens

**Additional follow-up (specified after inspecting HCASMC outcomes).**

Rows report percentage reductions relative to **12-screen MeanPool** using the 15-screen reference library, without ranking the methods. WMSE-pb cal. indicates calibration to WMSE-pb. The full CellularAI model includes controls from the unperturbed cell type and a ridge regression component based on singular-value decomposition (SVD). The no-SVD variant omits this ridge component, the control-blind variant omits the unperturbed cell type’s controls, and the z-gate variant applies z-score gating in cross-validation.

We evaluated CellularAI, empirical Bayes adaptive shrinkage (EB-ash), empirical Bayes James–Stein shrinkage (EB-JS), random-effects inverse-variance weighting (RE-IVW) and Rhaister-O ordinary least squares (OLS) [19–21].

*Note:* (+shared) indicates that the method includes Tether’s shared cross-target mean component; 95% CIs are shown where exported in the summary output. Concordant indicates the same sign on both metrics, Metric disagreement indicates opposite signs, and Unresolved indicates that plain MSE was NR in this summary.

| Data | Method | WMSE-pb % [95% CI] | Plain MSE % [95% CI] | Signs |
| --- | --- | --- | --- | --- |
| CV | CPOOL-15 | 7.75 [7.06, 8.44] | 27.06 [25.70, 28.38] | Concordant |
| CV | CellularAI z-gate (+shared), WMSE-pb cal. | 9.42 [8.56, 10.31] | 13.35 [12.09, 14.59] | Concordant |
| CV | EB-ash (+shared) | 3.79 [3.03, 4.57] | 30.62 [29.27, 31.97] | Concordant |
| CV | EB-ash (+shared), WMSE-pb cal. | 5.92 [4.50, 7.02] | 22.20 [20.83, 23.53] | Concordant |
| CV | EB-JS (+shared), WMSE-pb cal. | −1.36 [−2.98, 0.09] | 15.11 [13.63, 16.57] | Metric disagreement |
| CV | RE-IVW (+shared) | 4.18 [3.45, 4.92] | 30.17 [28.83, 31.51] | Concordant |
| CV | RE-IVW (+shared), WMSE-pb cal. | 5.30 [3.88, 6.40] | 19.65 [18.32, 21.00] | Concordant |
| CV | Rhaister-O OLS | −2.74 [−4.33, −1.26] | 30.91 [29.48, 32.31] | Metric disagreement |
| CV | Rhaister-O OLS, WMSE-pb cal. | 2.95 [2.21, 3.62] | −9.70 [−11.05, −8.37] | Metric disagreement |
| HCASMC | CellularAI full (+shared) | 14.33 [12.34, 16.71] | 39.78 | Concordant |
| HCASMC | CellularAI full without shared mean | 12.45 [10.40, 14.91] | 40.49 | Concordant |
| HCASMC | CellularAI no-SVD (+shared) | 14.31 [12.31, 16.69] | 39.79 | Concordant |
| HCASMC | CellularAI control-blind (+shared) | 14.35 [12.32, 16.75] | 40.03 | Concordant |
| HCASMC | EB-ash (+shared) | 14.75 [12.67, 17.18] | 41.48 | Concordant |
| HCASMC | EB-ash without shared mean | 12.98 [10.86, 15.45] | 42.43 | Concordant |
| HCASMC | EB-JS (+shared) | 14.23 [12.04, 16.74] | 41.77 | Concordant |
| HCASMC | EB-JS without shared mean | 12.47 [10.25, 15.04] | 42.78 | Concordant |
| HCASMC | RE-IVW (+shared) | 14.73 [12.68, 17.15] | 40.91 | Concordant |
| HCASMC | RE-IVW without residual shrinkage (+shared) | 13.58 [11.57, 16.01] | 37.01 | Concordant |
| HCASMC | Rhaister-O OLS | 14.14 [11.99, 16.63] | 42.20 | Concordant |
| HCASMC | Rhaister-O OLS, WMSE-pb cal. | 4.63 [3.15, 6.48] | −11.89 | Metric disagreement |

| Data | Paired CellularAI contrast, both methods (+shared) | WMSE-pb % | Plain MSE % |
| --- | --- | ---: | ---: |
| CV | Full vs control-blind | −0.07 | NR |

| Data | Paired CellularAI contrast, both methods (+shared) | WMSE-pb % | Plain MSE % |
| --- | --- | ---: | ---: |
| CV | Full vs no-SVD | −0.01 | NR |
| HCASMC | Full vs control-blind | −0.018 | NR |
| HCASMC | Full vs no-SVD | 0.025 | NR |

The paired CellularAI comparisons assess the contribution of controls from the unperturbed cell type and of the SVD-based ridge component. Missing plain-MSE estimates in this summary prevent joint interpretation of the two metrics for those rows.

When WMSE-pb improves and plain MSE worsens, as for WMSE-pb-calibrated Rhaister-O OLS, error decreases under observed-response weighting despite higher equal-weight error. When WMSE-pb worsens and plain MSE improves, as for WMSE-pb-calibrated EB-JS (+shared) and uncalibrated Rhaister-O OLS in cross-validation, equal-weight error decreases despite higher response-weighted error. No comparison with opposing signs supports uniform improvement.

**Follow-up HCASMC calibration-fairness check for PIE.** To test whether the uncalibrated neural baseline PIE [5] trailed Tether in HCASMC solely because of global scale mismatch, we ran a follow-up, non-zero-shot sensitivity check using unconstrained 10-fold target-cohort cross-validation linear recalibration fitted directly to observed HCASMC perturbation responses (scaling PIE’s prediction $P$ by a single scalar $a$, or combining it with Tether’s shared cross-target mean $s$ as $b \cdot s + a \cdot P$). Because this check uses measured HCASMC perturbation outcomes, it falls outside the zero-shot setting. Single-scalar recalibration fitted a small negative multiplier (mean $a = -0.193$), shrinking PIE close to NoChange (0.50% versus NoChange) while still trailing Tether-v2 by −2.02%; matching Tether-v2 (−0.05%) required adding Tether’s shared cross-target mean (mean $b = 1.403$, $a = -0.127$).

| HCASMC PIE calibration-fairness variant ($n = 971$) | WMSE-pb vs MeanPool % [95% CI] | WMSE-pb vs NoChange % [95% CI] | WMSE-pb vs Tether-v2 % [95% CI] | Plain MSE vs MeanPool % [95% CI] |
| --- | --- | --- | --- | --- |
| Uncalibrated PIE (zero-shot) | −5.21 [−7.86, −2.17] | −19.16 [−20.68, −17.67] | −22.18 [−23.85, −20.57] | 14.21 [8.87, 20.27] |
| 10-fold target-CV scalar recalibration (mean $a = -0.193$) | 12.16 [9.92, 14.72] | 0.50 [0.32, 0.68] | −2.02 [−2.99, −1.19] | 41.98 [38.39, 46.15] |

| HCASMC PIE calibration-fairness variant ($n = 971$) | WMSE-pb vs MeanPool % [95% CI] | WMSE-pb vs NoChange % [95% CI] | WMSE-pb vs Tether-v2 % [95% CI] | Plain MSE vs MeanPool % [95% CI] |
| --- | --- | --- | --- | --- |
| 10-fold target-CV scalar + shared mean (mean $a = -0.127$, $b = 1.403$) | 13.85 [11.61, 16.38] | 2.42 [2.01, 2.82] | −0.05 [−1.10, 0.85] | NR |

#### Table S6. Follow-up HCASMC differential-expression ranking and continuous Hallmark correlation

**Additional follow-up (specified after inspecting HCASMC outcomes).**

We evaluated differential-expression area under the precision–recall curve (DE-AUPRC) across $n = 566$ eligible targets and calculated continuous Spearman correlations across the 971 knockdowns within each of 44 eligible MSigDB Hallmark programs ($\geq 10$ scored genes and $\geq 1$ active regulator), averaged across programs [4]. The half-depth split-half reliability reference for the continuous endpoint was 0.1206. This endpoint assesses continuous target ordering averaged across programs and is distinct from binary shortlist precision.

| Method | DE-AUPRC | Hallmark Spearman ρ [95% CI] |
| --- | ---: | --- |
| CPOOL-15 | 0.0705 | 0.0596 [0.0420, 0.0782] |
| Tether-v2 | 0.0699 | 0.0591 [0.0413, 0.0771] |
| Tether-v1 | 0.0681 | 0.0575 [0.0409, 0.0747] |
| CPOOL | 0.0679 | 0.0555 [0.0386, 0.0732] |
| Ridge | 0.0615 | 0.0630 [0.0493, 0.0775] |
| MeanPool | 0.0492 | 0.0582 [0.0445, 0.0726] |
| PIE | 0.0255 | 0.0130 [−0.0036, 0.0310] |
| PanelMean | 0.0136 | NR |
| NoChange | 0.0116 | NR |

| Paired contrast | DE-AUPRC difference [95% CI] | Hallmark Spearman ρ difference [95% CI] |
| --- | --- | --- |
| Tether-v2 vs MeanPool | 0.0207 [0.0139, 0.0285] | 0.0008 [−0.0073, 0.0088] |
| CPOOL-15 vs MeanPool | 0.0213 [0.0146, 0.0288] | 0.0014 [−0.0070, 0.0097] |
| Tether-v2 vs CPOOL-15 | −0.0006 [−0.0044, 0.0037] | −0.0006 [−0.0036, 0.0027] |

#### Table S7. Follow-up HCASMC comparison with Tan’s training-only shrinkage rules

**Additional follow-up (specified after inspecting HCASMC outcomes).**

We benchmarked four training-only shrinkage rules against the observed full sample, using SCAPE’s noise-floor reference for context [23,24]. CV-gene and CV-global fit shrinkage by cross-validation for individual genes or globally, respectively. EB-gene uses per-gene empirical Bayes shrinkage, and SURE-global uses a global estimate of Stein’s unbiased risk. This comparison makes no inference about noise-free performance or SCAPE’s implementation.

WMSE-pb remains the primary metric. We evaluated plain MSE on a common gene mask across all rows. For the unweighted Tan cross-validation models marked †, we also adapted the gene mask used to fit the *training* shrinkage parameter $\lambda$. We excluded the knocked-down gene and required control CPM $\geq 5$ instead of fitting on an unfiltered gene set. This qualification applies to all estimates and paired contrasts marked †.

Standalone full-sample scores were not separately exported for Tether-v1 and Tan CV-global in this benchmark run, although their paired differences are reported below.

##### *Full-sample reductions*

$R_{full}$ denotes the percentage reduction in loss relative to MeanPool.

| Method | WMSE-pb % | Plain MSE % | Fit qualification |
| --- | ---: | ---: | --- |
| NoChange | 11.71 | 42.76 | — |
| CPOOL | 13.13 | 36.01 | — |
| CPOOL-15 | 13.82 | 36.40 | — |
| Tan CV-gene, unweighted | 14.10 | 41.48 | † Adapted fit mask |
| Tan EB-gene | 12.55 | 34.16 | — |
| Tan SURE-global | 13.33 | 37.00 | — |
| Tether-v2 | 13.89 | 36.89 | — |

##### *Paired differences*

$d\,R_{full}$ subtracts the second method’s full-sample reduction from the first’s, in percentage points of MeanPool loss. Intervals are paired 95% CIs.

| First minus second | WMSE-pb pp [95% CI] | Plain MSE pp [95% CI] | Fit qualification or interpretation |
|---|---|---|---|
| Tether-v1 minus Tan CV-gene | −1.32 [−2.18, −0.24] | −6.63 [−7.24, −6.03] | † Adapted fit mask |
| Tether-v1 minus Tan CV-global | −1.18 [−2.04, −0.10] | −6.81 [−7.42, −6.22] | † Adapted fit mask |
| CPOOL minus Tan CV-gene | −0.97 [−1.78, 0.08] | −5.48 [−6.01, −4.96] | † Adapted fit mask |
| CPOOL minus Tan CV-global | −0.82 [−1.64, 0.23] | −5.66 [−6.19, −5.16] | † Adapted fit mask |
| CPOOL minus Tan EB-gene | 0.58 [−0.15, 1.45] | 1.84 [0.40, 3.56] | — |
| CPOOL minus Tan SURE-global | −0.20 [−0.85, 0.59] | −0.99 [−1.92, 0.01] | — |
| CPOOL-15 minus Tan CV-gene | −0.28 [−1.15, 0.89] | −5.08 [−5.58, −4.60] | † Adapted fit mask |
| CPOOL-15 minus Tan CV-global | −0.14 [−1.03, 1.04] | −5.26 [−5.76, −4.79] | † Adapted fit mask |
| Tether-v2 minus Tan CV-gene | −0.20 [−0.85, 0.60] | −4.59 [−5.05, −4.15] | † Adapted fit mask |
| Tether-v2 minus Tan CV-global | −0.06 [−0.72, 0.74] | −4.77 [−5.22, −4.34] | † Adapted fit mask |
| Tether-v2 minus NoChange | 2.18 [1.50, 3.01] | −5.87 [−6.38, −5.37] | Metric disagreement |

The Tether-v2 minus NoChange contrast changed sign between metrics. Tether-v2’s advantage on WMSE-pb reflected lower error under observed-response weighting, with no uniform reduction in error across measured genes.

##### *Unweighted cross-validation with a fixed gene mask*

The fitted shrinkage parameter $\lambda$ applies to the adapted set of training genes.

| Tan CV fit | $\lambda$ | Fit qualification |
|---|---:|---|
| Global | 0.0510 | † Adapted fit mask |
| Gene median | 0.0635 | † Adapted fit mask |

*Note:* † indicates the adapted unweighted training fit mask (excluding the knocked-down gene and requiring control CPM $\geq 5$); pp denotes percentage points of MeanPool loss; dashes (—) indicate standard fit mask or not applicable.

#### Table S8. Computational runtime and reproducibility

All local timing and memory measurements come from cross-validation and model fitting on a single workstation equipped with an AMD Ryzen 9 7950X CPU (16 cores, 32 threads), 64 GB host RAM and an NVIDIA GeForce RTX 4060 Ti GPU (16 GB VRAM). Peak memory reports peak host RAM usage (systemd cgroup memory peak, distinct from GPU VRAM). The standalone Tether-v1 run covers fitting, predicting and saving, whereas the standalone Tether-v2 run covers fitting, calibrating, predicting and saving (including output conversion). The full pipeline also includes the companion ablation arms. These times overlap and should not be added.

| Operation | Wall time (s) | Peak host RAM (GiB) |
| --- | ---: | ---: |
| Standalone Tether-v1 | 217.6 (3.6 min) | NR |
| Standalone Tether-v2 | 525.4 (8.8 min) | NR |
| Full Tether-v2 pipeline | 2,888 (48.1 min) | 20.0 |
| Fresh HCT116 fold | 221.4 (3.7 min) | 12.1 |

A fresh run reproduced the HCT116 fold checkpoint and prediction arrays bitwise (maximum absolute difference 0.0). This check covers the pinned software environment and the tested fold.

#### Table S9. DOME checklist

We verified the checklist against the code using the Data, Optimization, Model, and Evaluation (DOME) framework [25]. COMPLETE refers to documentation or execution. Release decisions and pending outcomes are recorded separately.

| Item | Implementation and evidence | Status |
| --- | --- | --- |
| D1 · Provenance | Human CRISPRi screen records include accessions (Table S1). The code repository manifest tracks checksums and license metadata. | COMPLETE |
| D2 · Splits | Outer folds group 5 studies (6 cell families). Nadig HepG2 supplies training and comparator scaling; Jurkat serves as a reference-only screen. Study identity, assay chemistry, sequencing depth and reference target support define evaluation strata. | COMPLETE |
| D3 · Leakage | We withhold related screens together. Tether-v2 excludes the targeted gene from the training loss. We audited prior exposure and PIE retraining. | COMPLETE |

| Item | Implementation and evidence | Status |
| --- | --- | --- |
| D4 · Independence | HCASMC and THP-1 use separate input and assessment controls. Cell splits are technical duplicates. | COMPLETE |
| D5 · Preprocessing | Supplementary Note 1 describes pseudobulk normalization, CD4+ exceptions, availability masks and eligibility filters. | COMPLETE |
| D6 · Access | Restricted sources require reconstruction from accessions. Final-context identities and control profiles remain confidential. | Release pending |
| O1 · Objective | Tether-v1 and Tether-v2 train separate pointwise residual MLPs on the 12 core screens. Tether-v1 uses cosine plus relative L2-norm loss and Tether-v2 uses WMSE-pb loss. Tether-v1 estimates shared effects, scale and shrinkage from 12 screens; Tether-v2 retains 12-screen MLP inputs and expands shared effects, scale and shrinkage to 15 screens, while CPOOL-15 pools all four components over 15 screens. | COMPLETE |
| O2 · Regularization | Training with Adam starts from an identity mapping with bounded gain and residual. We omit dropout, weight decay and gradient clipping. Evidence weighting preserves residual root mean square (RMS). | COMPLETE |
| O3 · Tuning | Inner fits exclude both outer and calibration studies. Inverse MeanPool loss for each family weights the selection objective. | COMPLETE |
| O4 · Selection | The search history, sealed RPE1 check and separate fixed testing sequences document data reuse and multiplicity. | COMPLETE |
| O5 · Fit checks | Split-half reliability (DRF), plain-MSE and symmetric-weight safeguards, control permutations, control-blind variants and retrospective multipliers probe potential sources of error. | COMPLETE |
| M1 · Components | Ablations separate centering, pooling, shrinkage and scale from the bounded neural correction. | COMPLETE |
| M2 · Output | Deterministic pseudobulk regression is the default. Synthetic count generation is optional and assessed separately. | COMPLETE |
| M3 · Cost | Table S8 reports local GPU costs for model freezing and individual folds. Matched comparator retraining (PIE and TxPert) was run separately. | COMPLETE |
| M4 · Repeatability | Conda and pip lock files pin the software environment. A fresh HCT116 fold run verified bitwise equality of weights and predictions (maximum absolute difference 0.0). | COMPLETE |
| E1 · Validation | Grouped cross-validation refits preceded separate blind evaluations in HCASMC and THP-1. | COMPLETE for HCASMC and THP-1, REGISTERED and pending for D/E/F |

| Item | Implementation and evidence | Status |
| --- | --- | --- |
| E2 · Measures | WMSE-pb determines pre-registered outcomes. Plain MSE, technical duplicates, regulator retrieval and noise-adjusted scores inform interpretation. | COMPLETE |
| E3 · Comparators | Reference methods include NoChange, PanelMean, pooled reference responses, Ridge and retrained public models. | COMPLETE |
| E4 · Uncertainty | Paired target resampling conditions on cellular context. Development summaries retain study groups. Program resampling assesses shortlist precision. | COMPLETE |
| E5 · Failures | We report metric reversals, low split-half agreement, inconclusive tests, inadequate interval coverage and the implementation defects described in Supplementary Note 1. | COMPLETE |
| E6 · Audit trail | Hash-linked results and figure source data support verification. Code carries an MIT license (maintained for archival reproducibility and critical bug fixes for at least two years after publication), original data carry a CC BY 4.0 license, and the planned future weights archive will carry a CC BY-NC-SA 4.0 license to respect upstream source-screen licensing. Frozen D/E/F archives remain available confidentially to editors and reviewers subject to Arc data-use terms. | Public repository (tether-crispri), versioned Zenodo archive at release |

#### Table S10. Concordance between publication names and OSF pre-registered protocol identifiers

This table maps each published name to its exact identifier in the archived Open Science Framework (OSF) protocols (https://osf.io/ysm5p, https://osf.io/7nf9v, https://osf.io/fum8c, https://osf.io/a5gsy).

| Published name | OSF protocol identifier | Description |
| --- | --- | --- |
| CPOOL | CPOOL / CPOOL-12 (HCASMC/Arc); Family P / T1-P (THP-1 7nf9v) | Calibrated shrinkage pooling using the 12 core reference screens without a neural network |
| CPOOL-15 | CPOOL-15 | Calibrated shrinkage pooling across all 15 reference screens (all four components $s$, $r$, $\rho$, $w$, no neural network) |
| Tether-v1 | A3 / Tether-v1 / Family A3 | Bounded 3-layer MLP trained on 12 screens with cosine plus relative L2-norm loss and a 12-screen calibrated shrinkage pool |
| Tether-v2 | V / Tether-v2 / Family V | Bounded 3-layer MLP trained on 12 screens with WMSE-pb loss (12-screen MLP inputs; 15-screen $s$, $\rho$, $w$ pooling) |
| MeanPool | B1a | Equal-weight average of reference $\log_2$ fold changes across screens |

| Published name | OSF protocol identifier | Description |
| --- | --- | --- |
| MeanPool-15 | B1a-X | Equal-weight average of reference $\log_2$ fold changes across all 15 reference screens |
| Ridge | B2w | Weighted ridge regression on the MLP’s pointwise features with a cross-validated penalty |
| PanelMean | PM | Target-blind screen mean assigning the same average perturbation response to every knockdown |
| NoChange | B0 | Zero-change baseline predicting $\log_2$ fold change $= 0$ for every gene |
| PIE | P / PIE (HCASMC ysm5p and Arc fum8c/a5gsy only; distinct from THP-1 Family P) | Neural cross-context baseline [5] |
| HCASMC (blind test 1) | PUB-E03-FB / FB | Parse split-pool CRISPRi screen in HCASMC-hTERT ($n = 971$ targets, https://osf.io/ysm5p) |
| THP-1 (blind test 2) | PUB-E03-THP1 | 10x 3′ CRISPRi screen in stimulated THP-1 macrophages ($n = 563$ targets, https://osf.io/7nf9v) |
| Pending blind test 3 (D, E, F) | PUB-E03-DEF, PUB-E03-V2 | Three unreleased Arc Virtual Cell Challenge 2026 final contexts (https://osf.io/fum8c, https://osf.io/a5gsy) |
| Tether-v2 (12-screen pool) | V-noX | Pre-registered THP-1 ablation restricting Tether-v2’s pooling library to the 12 core screens |
| Tether-v1 (control-blind), Tether-v2 (control-blind) | T0, V-blind | Matched model variants evaluated without control profiles from the new unperturbed cell type |
| Noise-adjusted gap closure (NGC) | S4 | Fraction of the gap between MeanPool error and the technical-replicate noise floor closed by a method |
| Binary Hallmark shortlist | S3 | Pre-registered secondary MSigDB Hallmark precision@10 endpoint |
| HCASMC primary contrasts | F1, F2, F3 | Sequential Tether-v1 comparisons against MeanPool, Ridge and PIE (margin 2%) |
| THP-1 primary contrasts | T1-P, T1-A3, T1-V, T2-V, T3-V | Separate family root comparisons against MeanPool (T1-*, margin 2%), Tether-v2 vs Ridge (T2-V, margin 2%) and Tether-v2 vs Tether-v1 (T3-V, margin 0%) |
| Decision table Rows 1–2 | Table A Row 1 / Row 2 | Pre-registered THP-1 decision rule distinguishing gains over MeanPool, NoChange and PanelMean (Row 1) from gains over MeanPool and NoChange with PanelMean inconclusive (Row 2) |

*Additional analysis identifier (not pre-registered on OSF):* Tether-v2 (no teloHAEC) corresponds to archived analysis label V-TELO, removing only teloHAEC from Tether-v2’s 15-screen pooling library and retaining 14 screens with the same 12-screen MLP.
